# Rapid prediction of DNA origami structure by staged energy minimization

**DOI:** 10.64898/2026.12.14.773481

**Authors:** Tural Aksel, Nicholas Fong, Pablo Damasceno, Shawn M. Douglas

## Abstract

DNA origami enables fabrication of programmable nanoscale structures, but predicting their shapes accurately and quickly remains a barrier to iterative design. Here we present UC3B, a simulator that converts design blueprints into three-dimensional structures using a three-particle representation of each base pair and staged energy minimization. Calibrated against experimental structures, UC3B relaxes eight designs from idealized blueprints to an RMSD of 6.5 Å from cryo-EM maps (down from 15 Å before simulation). On the same reference structures, UC3B compares favorably with existing simulators in speed and accuracy. We curated 120 public designs as a community benchmark; UC3B completes all 120 under a fixed protocol in a median of 8.7 min on one GPU. A fast mode estimates shapes with neural networks and geometric models before short CPU minimization, matching the eight cryo-EM structures to 6.7 Å and completing all 120 in a median of 14 seconds.

## Introduction

DNA origami folds a long scaffold strand with hundreds of short staples into megadalton nanostructures that position molecules for structural biology, biophysics, and molecular engineering^1–5^. Design tools such as Cadnano encode a target assembly as a two-dimensional strand-routing blueprint on an idealized square or honeycomb lattice^6^. The straight, evenly spaced helices of the blueprint differ from the folded geometry, and the domains of a multi-domain assembly occupy arbitrary relative poses. Global twist, curvature, and domain packing emerge from coupled strand connectivity, excluded volume, and electrostatics, so predicting the folded shape remains a bottleneck in iterative design.

Existing tools compute either a static mechanical equilibrium or a thermal ensemble sampled from trajectories. CanDo pioneered finite-element prediction directly from Cadnano layouts^7^. The oxDNA simulator represents each nucleotide as a rigid body with backbone, stacking, and base-pairing sites and samples origami-scale ensembles over hours to days on a GPU^8–13^. Restraint-based methods reconstruct all-atom models from Cadnano blueprints^14^, and the mrDNA framework runs multi-resolution Brownian dynamics from 5 base pairs (bp) per bead to atomic coordinates, with rapid predictions in under 30 min and finer-resolution runs taking hours per replica^15^. SNUPI added atomistically parameterized motif stiffness and screened electrostatics^16^, and later base stacking and Langevin dynamics^17^. More recent approaches train graph neural networks on finite-element predictions^18^ or simulate assembly kinetics^19^. Static solvers finish in seconds to minutes on a CPU but omit particle-level cross-sectional geometry and do not always converge. Dynamical simulators retain explicit interaction sites and thermal fluctuations at higher computational cost.

A coarse-grained bead model relaxed mainly by energy minimization occupies the ground between these approaches. Models such as the 3SPN family divide each nucleotide into phosphate, sugar, and base sites to capture solution thermodynamics and protein–DNA binding^20,21^. Predicting the mean folded shape of an assembled origami requires fewer degrees of freedom. We represent each double-stranded base pair as three beads, two phosphates flanking a shared bead on the helix axis, and each single-stranded nucleotide as two. This representation preserves minor-groove geometry, keeps Watson–Crick pairs intact, and evaluates quickly on a GPU in HOOMD-blue^22,23^.

Here we present UC3B (University of California three-bead), a simulator that reads Cadnano files directly and predicts folded shape at two levels of cost. The full physics protocol compacts multi-domain designs as rigid bodies, applies staged Fast Inertial Relaxation Engine (FIRE) energy minimization, and finishes with a short Langevin relaxation. A fast mode estimates the shape with neural networks and geometric models before a short minimization on a CPU. We calibrated the force field on seven cryo-electron microscopy (cryo-EM) origami models and on twisted ribbons measured by transmission electron microscopy (TEM)^3^, tested it on an eighth cryo-EM model withheld from calibration, and compared UC3B with oxDNA, mrDNA, and SNUPI on the same reference structures and averaging rules. We then applied both modes to a curated benchmark of 120 public designs and to synlib250, a library of 250 synthetic multi-domain designs that includes a systematic sweep of single-stranded DNA (ssDNA) linker length.

## Results

### Three-bead model and staged energy minimization

UC3B represents each double-stranded base pair with a forward-strand phosphate (*P*_fwd_), a reverse-strand phosphate (*P*_rev_), and a shared base-pair bead (*B*) on the helix axis (Fig. 1a and Supplementary Fig. 1). The phosphates sit 0.978 nm from the axis and 120° apart, defining the minor groove. Single-stranded regions use two beads per nucleotide. Bonds, angles, and dihedrals set local helical geometry, softened terms span strand nicks, and dedicated terms hold crossover junctions (Fig. 1b–h, Supplementary Table 1, and Supplementary Fig. 2). Nonbonded interactions are purely repulsive.

**Figure 1.**
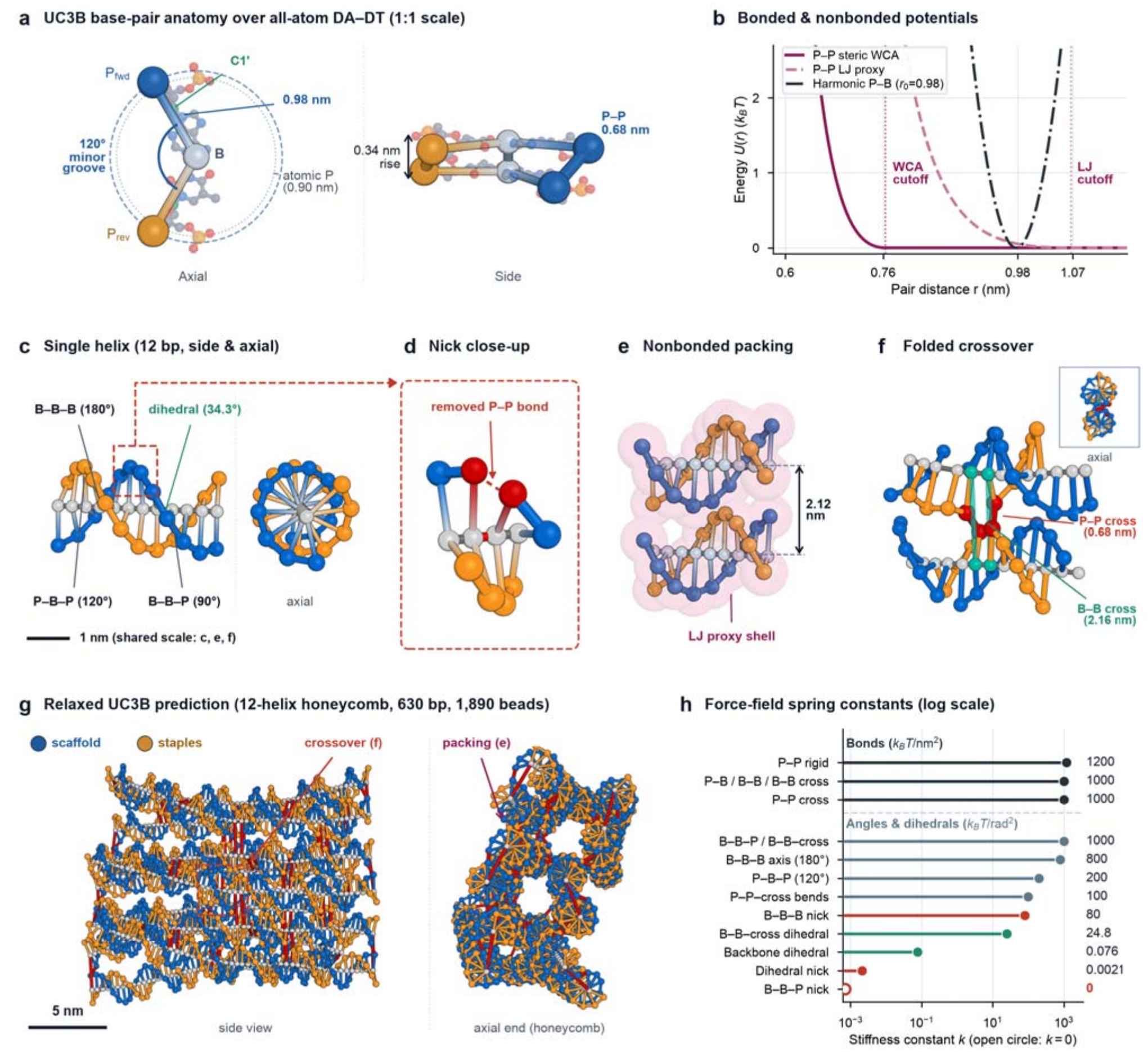
Three-bead coarse-grained (UC3B) representation and force field. **a**, Axial and 2-bp side views of a UC3B base pair (*P*_fwd_, blue; *B*, slate; *P*_rev_, ochre) overlaid on an all-atom dA–dT pair (C1′, teal; dashed circle, atomic phosphorus radius) at 1:1 scale. **b**, Harmonic *P*–*B* bond and purely repulsive Weeks–Chandler–Andersen (WCA) and Lennard-Jones (LJ) proxy potentials. **c**, Angle and dihedral potentials in a 12-bp duplex; scale bar, 1 nm (shared with **e** and **f**). **d**, A strand nick removes one *P*–*P* bond (red dashed); softened terms bridge the break. **e**, Two unattached duplexes at equilibrium spacing with LJ proxy repulsion shells. **f**, Crossover junction from a 12-helix honeycomb origami (scaffold, blue; staples, gold) showing *P*–*P* (crimson) and *B*–*B* (teal) links; inset, axial view. **g**, Relaxed 12-helix origami (630 bp, 1,890 beads) marking the regions in **e** and **f**; scale bar, 5 nm. **h**, Spring constants on a logarithmic scale (bonds, *k*_B_*T*/nm^2^; angles and dihedrals, *k*_B_*T*/rad^2^; open circle, *k* = 0; parameters in Supplementary Table 1).

The protocol adapts to the topology parsed from the Cadnano file (Fig. 2a). Designs with one contiguous domain proceed directly to minimization. Multi-domain designs first undergo compaction: each domain moves as a rigid body, and the bodies are projected onto a bounding sphere that contracts stepwise while springs preserve crossover connectivity (Supplementary Fig. 3 and Supplementary Note 1). Activating every potential at once from lattice coordinates causes severe steric clashes and integrator divergence, so UC3B introduces forces across seven FIRE stages (Fig. 2b). Local helical geometry and steric repulsion come first, followed by crossovers, backbone dihedrals, inter-helix bonds, and a final minimization of all terms. A Langevin relaxation of 2 × 10^6^ steps follows, and the prediction is the iteratively aligned mean of the final 25 frames (Fig. 2a,c).

**Figure 2.**
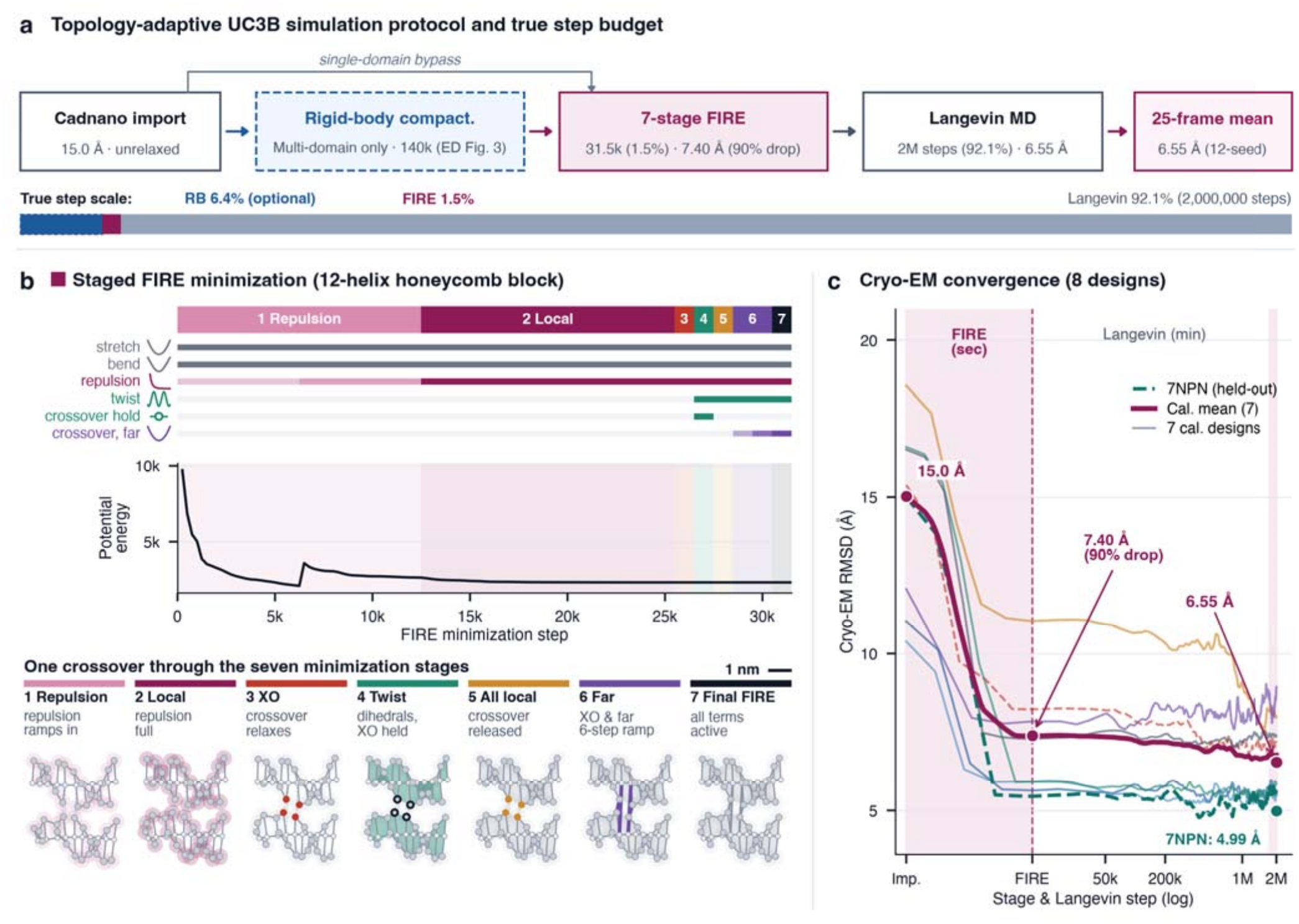
Staged energy minimization and convergence to cryo-EM structures. **a**, UC3B workflow: Cadnano import, optional rigid-body compaction for multi-domain designs (Supplementary Fig. 3), seven-stage FIRE minimization, Langevin relaxation, and an iteratively aligned 25-frame mean per seed (12 independent seeds, without cross-seed coordinate averaging). The linear step-budget bar shows compute allocation; FIRE delivers 90% of the total RMSD reduction. **b**, Seven FIRE stages on a 12-helix honeycomb block (1,890 beads), showing active force terms, potential energy, and a crossover junction at each stage; scale bar, 1 nm. **c**, Base-pair-midpoint cryo-EM RMSD during FIRE (shaded) and 2 × 10^6^ Langevin steps on a logarithmic axis for seven calibration designs (thin lines), their nucleotide-weighted mean (bold mulberry; 15.0 → 7.40 → 6.55 Å), and the withheld honeycomb B brick (7NPN, dashed pine-teal; 4.99 Å) (Source Data).

Staged minimization delivers most of the structural correction. Across the seven calibration designs, nucleotide-weighted root-mean-square deviation (RMSD) from cryo-EM falls from 15.0 Å at import to 7.40 Å after minimization and 6.55 Å after Langevin relaxation (Fig. 2c). Ablations show what the other steps contribute (Supplementary Note 2). Activating all forces at once distorts strained designs, and skipping rigid-body compaction reduces multi-domain completion from nine of nine runs to five of nine. In an earlier ablation cohort, omitting the Langevin relaxation cost 0.22 Å on unstrained bundles and 1.02 Å on two completing bundles strained by insertions and deletions.

### Agreement with cryo-EM reference structures

We calibrated the force field on seven deposited cryo-EM origami models spanning 2,689 to 32,458 nucleotides^24,25^ and on twisted ribbons measured by TEM^3^, then evaluated it on a withheld honeycomb-lattice brick (PDB 7NPN)^26^ (Fig. 3a). Across 12 independent runs per design, the calibration structures relax to 6.55 Å nucleotide-weighted RMSD (95% confidence interval (CI) 6.52–6.59 Å; equal-design mean 6.61 Å), with per-design means from 5.19 to 8.08 Å. The withheld brick relaxes from 15.0 to 4.99 Å (95% CI 4.85–5.12 Å). Across all eight structures, RMSD falls from 15.0 to 6.47 Å (Supplementary Table 2).

**Figure 3.**
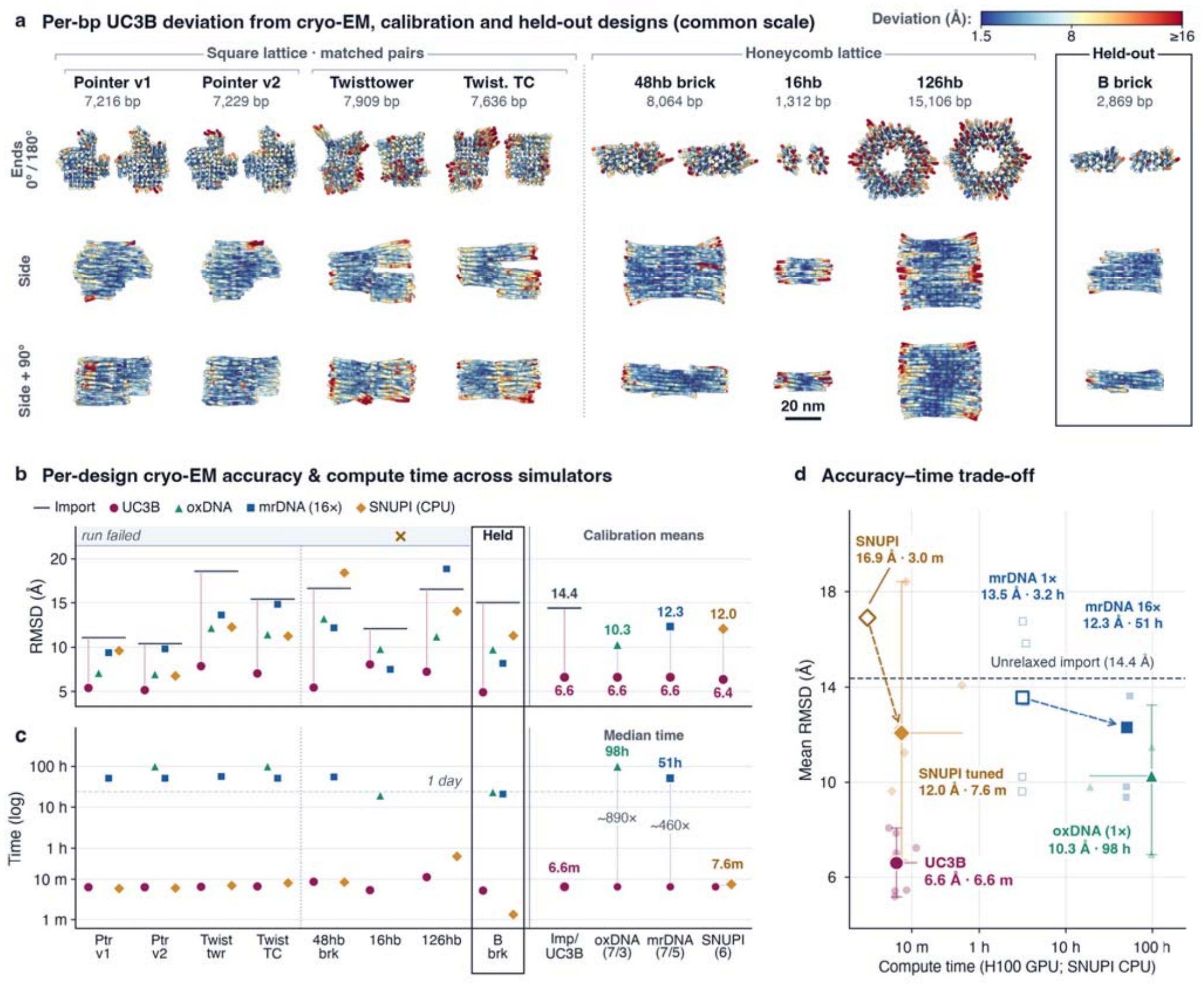
Accuracy against cryo-EM models and comparison with existing simulators. **a**, Per-base-pair deviation of UC3B predictions from cryo-EM models for seven calibration designs and withheld 7NPN (boxed), in opposite-end, side, and 90°-rolled views at matched scale (1.5–16 Å, clipped at ≥16 Å; scale bar, 20 nm). **b**, Base-pair-midpoint RMSD of time-mean structures over the final 25% of trajectories: Cadnano import (bars), UC3B (12 seeds), oxDNA (one trajectory), mrDNA (16-replica average), and static SNUPI v3.10 (4.0 nm cutoff; ×, 16hb failed to initialize), with equal-design calibration means at right (showing both the seven-design UC3B mean, 6.6 Å, and the six-design UC3B mean matching the six converging SNUPI structures, 6.4 Å; SNUPI 12.0 Å rounds 12.05 Å). 7NPN is excluded from means, medians, and **d. c**, Compute time per structure (NVIDIA H100 GPU; SNUPI, eight-core CPU) with calibration medians. **d**, Calibration mean RMSD versus median time. Arrows connect single- to 16-replica mrDNA and 2.5 nm to 4.0 nm SNUPI cutoffs; faint markers show individual designs and whiskers show ranges.

Bonded geometry dominates accuracy across the parameter sweeps (Supplementary Figs. 4 and 5a–c and Supplementary Note 3). In a 137-setting sweep, the phosphate-to-axis radius alone accounts for 81% of RMSD variance, whereas nonbonded repulsion strengths each account for less than 0.1%. Backbone stiffness, nick bending, and crossover strain interact, and adjustments that improve one architecture often degrade another, so the parameters require joint calibration. Reselecting parameters with related design families withheld raises nucleotide-weighted RMSD by 0.20 Å. Independent predictive accuracy rests on the withheld brick.

Most of the remaining error is systematic. Differences between the predicted mean structure and the deposited model account for 90–95% of mean-square error, with the remainder from variation between and within runs (Supplementary Fig. 5a). Fitting each helix independently as a rigid body removes 43–72% of the systematic error, which places much of the residual at the scale of helix and domain placement.

### Comparison with oxDNA, mrDNA, and SNUPI

Published RMSD values for DNA origami simulators are hard to compare because coordinate definitions, topology mappings, and frame-averaging rules can shift RMSD by more than 2 Å. We rescored UC3B (12 runs per design), oxDNA (one trajectory), mrDNA (16 replicas), and static SNUPI v3.10 on the same reference structures with one base-pair-midpoint mapping, averaging trajectories over their final 25% (Fig. 3b–d, Supplementary Fig. 5d–g, and Supplementary Notes 4, 8, and 9). Averaging matters most for simulators that sample larger thermal fluctuations. It lowers mean RMSD by 2.18 Å for oxDNA, 1.31 Å for mrDNA, and 0.20 Å for UC3B, and we report time-averaged structures here.

Across the seven calibration structures, equal-design mean RMSD is 6.60 Å for UC3B, 10.27 Å for oxDNA, and 12.29 Å for the 16-replica mrDNA ensemble. With its published 2.5 nm electrostatic cutoff, SNUPI truncates repulsion below the inter-helix spacing and compresses six converging bundles by 11–16% across their width (mean RMSD 16.91 Å); the 16-helix bundle failed during initialization. Raising the cutoff to 4.0 nm restores most of the spacing and lowers the six-design mean to 12.05 Å. Figure 3 reports this setting. We did not test the dynamic SNUPI framework^17^.

UC3B was calibrated on these seven structures and the other tools were not, so the withheld brick provides the fairest comparison. On that structure, UC3B reaches 4.91 Å in 5.2 min on one H100 GPU (4.99 Å under its standard 25-frame window), compared with 9.76 Å for oxDNA (23.4 GPU-h), 8.16 Å for the mrDNA ensemble (20.6 GPU-h), and 11.27 Å for SNUPI (unchanged between the 2.5 and 4.0 nm cutoffs; 1.4 min on eight CPU cores; Fig. 3b,c and Supplementary Note 7). These tools answer different physical questions. oxDNA and mrDNA sample thermal ensembles, oxDNA models base-pair breaking, mrDNA refines to atomic coordinates, and SNUPI computes dynamics and normal modes. UC3B returns a single relaxed mean shape.

### Twist calibration, monolayer correction, and a curated benchmark set

To calibrate global twist, we used the 60-helix honeycomb bricks of Dietz, Douglas, and Shih, which polymerize into left-handed ribbons at 10 bp/turn (−30.8 ± 4.2° per brick by TEM) and right-handed ribbons at 11 bp/turn (+27.8 ± 4.7° per brick)^3^. UC3B reproduces both handednesses with somewhat smaller magnitudes, −23.6 ± 0.7° and +23.0 ± 0.4° per brick (Fig. 4a). As in oxDNA2 calibration^9^, we excluded the unedited 10.5 bp/turn ribbon because it flattens on the TEM grid^3^; UC3B predicts a right-handed twist of +16.4 ± 0.5° per brick for this design in solution. Predicted twist is within 2.4° of cryo-EM for both the right-handed 48-helix brick and the left-handed 16-helix bundle.

**Figure 4.**
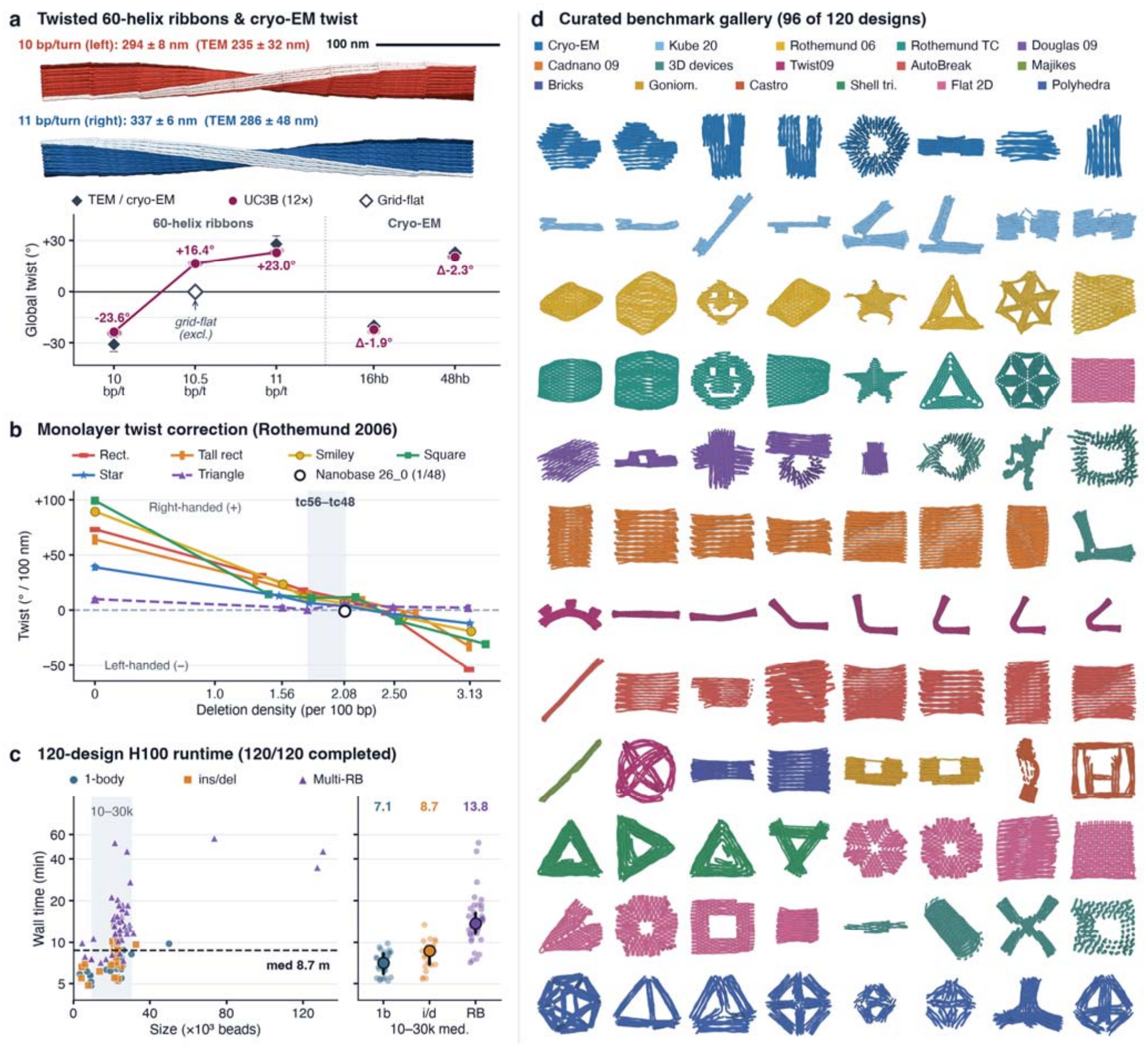
Twist calibration, monolayer correction, and 120-design benchmark. **a**, Top: left- and right-handed 60-helix ribbons at 10 and 11 bp/turn^3^ (pale stripe marks one edge), with predicted (mean ± s.d., 12 seeds: 294 ± 8 and 337 ± 6 nm) and TEM (235 ± 32 and 286 ± 48 nm) 180° half-turn pitches; scale bar, 100 nm. Bottom: experimental twist (mean ± s.d. for TEM) versus 12-seed UC3B predictions (interior brick of trimers for ribbons) and cryo-EM bundles 7ARQ and 7ART; open diamond, grid-flattened 10.5 bp/turn ribbon. **b**, Twist versus deletion density for six 32-bp-crossover Rothemund monolayers^1^ (101-frame means across the second half of the trajectory; s.d. smaller than markers; shaded band, tc56–tc48; open circle, twist-neutral Nanobase 26_0; Supplementary Fig. 7). **c**, Wall time on one NVIDIA H100 NVL GPU versus bead count for all 120 designs, all completing with zero collapsed bonds: unstrained single-domain (*n* = 39), edited single-domain (*n* = 31), and multi-domain (*n* = 50; overall median, 8.7 min). Right: medians and interquartile ranges for size-matched designs (10–30 × 10^3^ beads). **d**, Gallery of 96 folded designs grouped by family, with six Rothemund monolayers and the six-triangle hexagon above their twist-corrected versions (full 120-design gallery, Supplementary Fig. 6).

Programmed curvature provides a test that calibration did not use. We simulated 18-helix honeycomb bundles in which gradients of insertions and deletions program bends of 30° to 180°^3^. UC3B bends every bundle toward its deletion-rich face, and the predicted angle increases monotonically with the designed angle (Source Data). The bends fall short of their targets, reaching 81–88% of the designed angle from 60° to 180° and 16 ± 2° for the 30° bundle.

On Rothemund’s six monolayers with 32-bp crossover spacing, a deletion-density sweep predicts that one skip every 48–56 bp unwinds right-handed twist and minimizes out-of-plane bowing (Fig. 4b and Supplementary Fig. 7).

We curated 120 public Cadnano designs as a reusable community benchmark spanning Rothemund’s original monolayers^1^, the cryo-EM reference structures, and unstrained, curved, and multi-domain three-dimensional assemblies (Fig. 4c,d and Supplementary Fig. 6). Under one fixed protocol, all 120 designs completed with finite coordinates, no final periodic-image wraps, and no final bonds shorter than 0.15 nm. Median wall time was 8.7 min on one H100 GPU (range 4.8–56.3 min; Fig. 4c). Among size-matched designs, multi-domain assemblies took longer than single-domain bundles (median 13.8 versus 7.7 min). A 7-kb bundle took 10.9 min on an RTX 4090 workstation GPU. We release the inputs, provenance manifest, and per-design outcomes so that other simulators can be evaluated on the same designs.

Numerical completion does not guarantee an accurate shape, and most benchmark designs lack reference structures. At least four designs pass every bond check while settling into the wrong three-dimensional shape. A 30-body icosahedron, for example, flattens into a bowl because its blueprint is planar, and an out-of-plane perturbation with adjusted compaction settings recovers the closed shell. Supplementary Note 1 provides a troubleshooting workflow for these designs.

### Unified fast prediction across single- and multi-domain origami

The fast mode predicts a starting pose and refines it with a short minimization (Fig. 5a and Supplementary Fig. 8). For single-domain bundles, an equivariant graph neural network predicts a smooth deformation from lattice coordinates, bond-graph smoothing removes local bond collapses, and 10,000 steps of FIRE minimization refine the structure under the UC3B force field without Langevin dynamics (Route D in Fig. 5b–d). Across the eight cryo-EM structures, this route reaches 6.69 Å nucleotide-weighted RMSD, with 6.71 Å nucleotide-weighted (6.78 Å equal-design, versus 6.61 Å for the full protocol in Fig. 5b,c) on the seven training structures and 6.29 Å on the withheld brick (Fig. 5b–d). A multithreaded C99 minimizer completes the 10,000-step FIRE stage in 1.9–17.6 s on eight CPU cores (mean 8.4 s; 3.7 s on the withheld brick), following ∼0.8 s of CPU smoothing and a 0.02 s GPU network forward pass (Supplementary Note 5). On the withheld brick alone, running staged FIRE directly from lattice coordinates without the network (Route F in Fig. 5b) reaches 5.45 Å in 42 s on a GPU, lower than Route D’s 6.29 Å; the fast mode trades sub-ångström accuracy on simple straight bundles for seconds-scale CPU execution and posing on distorted or multi-domain topologies.

**Figure 5.**
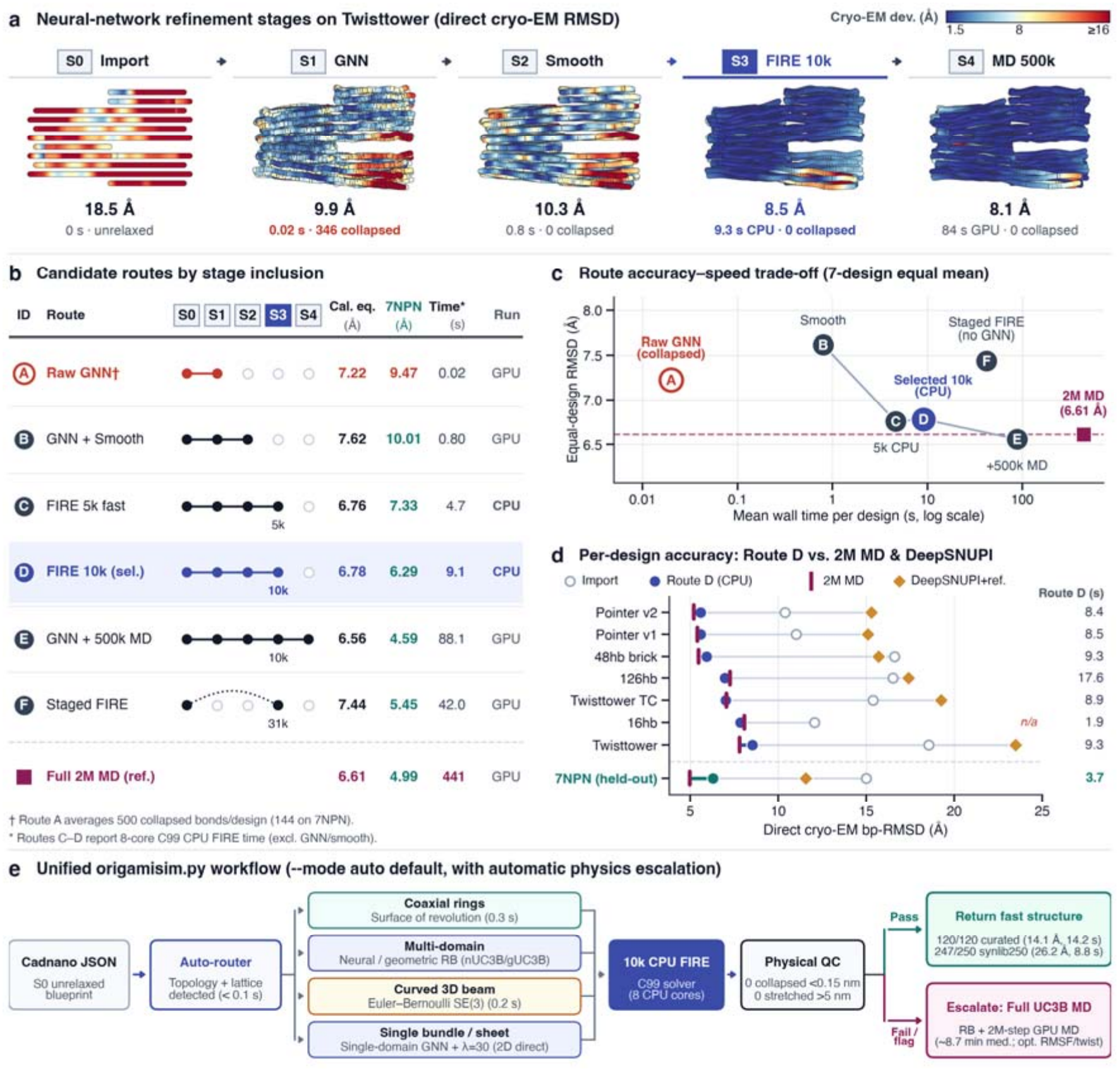
Unified neural-network prediction, rapid CPU refinement, and execution workflow. **a**, Twisttower across five stages colored by per-base-pair cryo-EM deviation (1.5–16 Å): Cadnano import (S0, 18.5 Å), equivariant graph neural network prediction (S1, 9.9 Å), bond-graph Laplacian smoothing at λ = 30 (S2, 10.3 Å), 10,000-step CPU FIRE minimization under UC3B (S3, 8.5 Å), and 500,000-step Langevin dynamics (S4, 8.1 Å). **b**, Candidate routes A–F compared with full 2 × 10^6^-step Langevin dynamics by stages included, equal-design seven-design calibration mean RMSD, withheld 7NPN RMSD, wall time, and device (Routes C–D list the eight-core C99 CPU FIRE stage; excluding ∼0.02 s GPU inference and ∼0.8 s CPU smoothing). Raw network output (Route A) averages 500 collapsed bonds per calibration design (144 on 7NPN). **c**, Equal-design calibration mean RMSD versus wall time (Route D, 6.78 Å; dashed line, full protocol, 6.61 Å). **d**, Per-design cryo-EM RMSD for Cadnano import, DeepSNUPI + 200-step GPU refinement (gold diamonds; native quadrant; *n/a*, 16hb failed SNUPI initialization), selected Route D, and full protocol (mulberry ticks). Route D (10,000-step eight-core C99 CPU FIRE) reaches 6.69 Å nucleotide-weighted RMSD across all eight structures (6.71 Å nucleotide-weighted and 6.78 Å equal-design on the seven calibration structures) with FIRE times of 1.9–17.6 s (mean 8.4 s), including 6.29 Å in 3.7 s on withheld 7NPN (versus 11.56 Å for DeepSNUPI + refinement and 5.45 Å for direct 42-s GPU staged FIRE without the network, Route F). **e**, Unified origamisim.py execution workflow (--mode auto, default): topology auto-routing selects coaxial surface-of-revolution, multi-domain neural or geometric posing (nUC3B / gUC3B), curved Euler–Bernoulli SE(3), or single-domain GNN before 10,000-step C99 CPU FIRE and physical quality control, returning structures in seconds when checks pass (120 of 120 curated in 14.2 s end-to-end median; 247 of 250 synlib250 in 8.8 s median, 198 of 199 for *L*_ss_ ≥ 4 nt) and escalating automatically to full 2 × 10^6^-step GPU dynamics on QC failure or when --mode physics is requested (for example, thermal RMSF or >100-nm ribbon twist). Architecture, 120-design fast benchmark, and synlib250 results appear in Supplementary Figs. 8–10.

DeepSNUPI also predicts origami shape with a graph neural network^18^. With inputs translated into its training coordinate range and its GPU refinement applied, DeepSNUPI reaches 17.70 Å across six calibration structures and 11.56 Å on the withheld brick (Fig. 5d, Supplementary Fig. 8e, and Supplementary Note 5). The 16-helix bundle failed during SNUPI initialization. These errors track those of static SNUPI at its default cutoff (16.91 and 11.27 Å).

Multi-domain and strongly curved designs require rigid-body rearrangements or global bending that the single-domain network cannot produce. Applied alone to the 50 multi-domain benchmark designs, it gives a median RMSD of 61.1 Å to full UC3B. The fast mode therefore inspects the blueprint topology and selects a posing route (Fig. 5e, Methods, and Supplementary Note 10). Closed rings are embedded on a surface of revolution, multi-domain assemblies are posed by neural networks that predict inter-domain distances and refine rigid-body poses (neural mode, nUC3B) or by a training-free connectivity-graph alternative (geometric mode, gUC3B), and curved bundles are pre-bent as elastic beams. Every pose undergoes the same CPU minimization and bond-quality check, and designs that still fail escalate automatically to the full physics protocol.

Across the 120 curated designs, the neural fast mode (nUC3B in the figures) gives a median helix-axis RMSD of 14.1 Å to full UC3B (mean 22.7 Å; 14.5 Å median for gUC3B), compared with 29.5 Å for the single-domain network alone (Supplementary Figs. 9 and 10a,b). The benchmark includes the seven structures used to train that network; no other benchmark design entered training. All 120 designs passed the bond-quality check without escalation in a median end-to-end CPU time of 14.2 s on eight threads, 37× faster than the full protocol. The fast mode also resolved the four designs that settled into wrong three-dimensional shapes under the default full protocol, reaching 8.1 Å on the slotted cross and recovering the open shell or orthogonal-ring topology of the three cages and rings at 22–26 Å global RMSD (Supplementary Fig. 10b and Supplementary Note 1).

Short minimization leaves global twist and programmed curvature incompletely relaxed. The 10 and 11 bp/turn ribbons, which twist in opposite directions under the full protocol, both remain at +0.21°/nm, and strongly bent bundles remain under-bent. We recommend the fast mode for an initial look at foldability and overall layout. The full protocol is more accurate for curved or twisted designs and is needed for thermal fluctuations (Fig. 5e) and cryo-EM refinement.

### Single-scaffold synthetic library and linker-length design rule

We generated 250 multi-domain designs to test the fast mode on unfamiliar architectures and to measure how ssDNA linker length (*L*_ss_) at vertices affects wireframe folding. Each synlib250 design uses one circular scaffold, and the library spans 11 asymmetric wireframe and hinge families across six bundle cross-sections (Supplementary Fig. 10c–g and Supplementary Note 10). All 250 designs completed the full protocol without collapsed or stretched bonds; two required adjusted numerical settings.

A balanced 90-design sweep from *L*_ss_ = 1 to 20 nt in six- and ten-helix bundles supports a linker length of 4–7 nt as a compromise between vertex crowding and shape retention (Supplementary Fig. 10c–e). Linkers of 1–3 nt crowd neighboring struts at the vertices. At 1 nt, designs average 3,120 inter-domain bead contacts within 1.8 nm for six-helix bundles and 3,987 for ten-helix bundles. Linkers of 4–7 nt cut these counts roughly in half while holding RMSD to the ideal geometry at 33.1–38.6 Å and 41.1–47.2 Å, respectively. Longer linkers relieve crowding further but sacrifice vertex rigidity. At 20 nt, the structures flatten and RMSD rises to 54.3 and 60.1 Å. This design rule comes from simulation and awaits experimental testing.

Without retraining, the fast mode reached a median helix-axis RMSD of 26.2 Å to full UC3B across the library and passed the bond-quality check on 247 of 250 designs in a median of 8.8 s (Supplementary Fig. 10a). All 90 designs in the linker sweep passed, along with 198 of 199 designs with linkers of at least 4 nt. The three failures were eight-helix square-plank hinges, and the quality check flagged each for full simulation. A larger distance-prediction network trained on 213 library equilibria reached 13.4% error on 37 held-out designs, compared with 39.6% for shortest-path distances (Supplementary Fig. 10f).

## Discussion

UC3B predicts the three-dimensional shape of assembled DNA origami directly from Cadnano blueprints. The full protocol combines rigid-body compaction, staged force activation, and a short Langevin relaxation, and it completed all 120 curated designs and all 250 synthetic designs without collapsed bonds. The fast mode reduces prediction time from minutes to seconds and escalates designs that fail its bond-quality check. It suits rapid iteration, followed by the full protocol for higher accuracy on curved or twisted structures. The parameter sweeps also suggest a general lesson for coarse-grained origami force fields: a small set of bonded geometric parameters and coupled nick–crossover stiffnesses control global shape, and adjustments that improve one architecture can degrade another.

UC3B returns a mean shape after a fixed relaxation protocol and does not sample a converged equilibrium ensemble. Longer Langevin runs move some structures closer to the deposited coordinates and others modestly away (Supplementary Note 6). Seven of the eight cryo-EM models and the twisted-ribbon measurements informed calibration, leaving one cryo-EM structure for withheld evaluation; on that single withheld brick, direct staged FIRE without the neural network already reaches 5.45 Å, so broader blind prediction of newly solved structures remains the decisive test of generalization for both the force field and the fast mode. RMSD is also measured against pseudoatomic models flexibly fitted into cryo-EM maps of finite resolution^25^. Sub-ångström differences between parameter sets show reproducible agreement with a common target and do not establish coordinate accuracy at that scale.

UC3B is sequence-independent, treats phosphate repulsion with an empirical potential uncalibrated to ionic strength, keeps Watson–Crick pairs intact, and supports square- and honeycomb-lattice Cadnano designs. Questions involving base-pair breaking, strand dissociation, salt-dependent switching, assembly kinetics, atomic refinement, or lattice-free wireframes require oxDNA, mrDNA, dynamic SNUPI, all-atom molecular dynamics, or dedicated wireframe solvers. DeepSNUPI operates on a base-pair graph and learns from SNUPI^18^. Our single-domain network operates on the three-bead graph, learns from UC3B simulations, and initializes minimization under the same force field. Each network tracks the physical model that trained it and inherits the errors of that model.

Future force-field work should correct the under-bending of insertion- and deletion-programmed bundles, add electrostatics calibrated to ionic strength, and model local base-pair disruption at strained junctions. The fast mode needs a way to equilibrate long-wavelength twist in structures longer than 100 nm without full molecular dynamics. We expect the UC3B software, the 120-design benchmark, and the synlib250 library to shorten the design–simulate–build loop and provide shared test sets for comparing DNA origami structure-prediction tools.

## Methods

### Cadnano parsing and topology generation

Input designs are specified as Cadnano JSON files encoding virtual helix positions on a square or honeycomb lattice, scaffold and staple strand routing, crossover locations, and base insertions or deletions^6^. The parser extracts continuous helix segments between crossovers, nick positions (staple termini within helices), single-stranded regions (loops, overhangs, scaffold crossovers), and crossover junction topology. Initial coordinates place helices at idealized lattice positions (2.6 nm center-to-center for honeycomb, 2.8 nm for square lattice) with standard B-DNA geometry (0.34 nm rise per base pair, 10.5 base pairs per turn, 34.3° twist per step). Idealized lattice placement (2.6/2.8 nm), deposited cryo-EM median spacing across all lattice regions (2.53 nm honeycomb, 2.33 nm square; non-crossover regions 2.61–2.77 nm), and the force field’s unrestrained emergent equilibrium spacing (∼2.12 nm) are distinct quantities; in folded multi-helix bundles, crossover connectivity constrains local packing so that realized non-crossover under-spacing relative to deposited coordinates is 0.00–1.28 Å.

### Three-bead representation

Each double-stranded base pair is represented by three coarse-grained beads: *P*_fwd_ (forward-strand phosphate), *B* (base pair at the helix axis), and *P*_rev_ (reverse-strand phosphate). The shared *B* bead couples both strands as a single isotropic site, making the model base-pair-resolved for duplex DNA while retaining cross-sectional packing geometry. Each phosphate bead sits 0.978 nm from the helix axis across a 120° minor-groove cleft (240° major-groove opening). Single-stranded regions use two beads per nucleotide (one phosphate, one base). Bead types depend solely on strand direction (DA forward, DT reverse at parse time); no sequence information enters the force field.

### Rigid-body compaction

In multi-domain designs, relative subdomain poses encoded in the Cadnano lattice do not reflect the folded geometry, so applying the full force field directly causes severe steric clashes and integrator divergence. During ingestion, contiguous helix segments between crossover junctions are grouped into rigid bodies containing all constituent phosphate and base beads, while long single-stranded loops remain flexible. Whenever more than one active rigid body is detected, bodies are projected onto a bounding sphere and iteratively contracted by stepwise reduction of the sphere radius with FIRE energy minimization at each step. Gaussian soft-core potentials allow overlap during early contraction before transitioning to Lennard-Jones excluded volume as the assembly compacts. Harmonic springs (*k* = 100, *r*_0_ = 0.68 nm) preserve crossover connectivity between adjacent rigid bodies. Unit moments of inertia are used by default to preserve the calibrated compaction schedule; if rigid-body minimization raises a numerical error (as occurs on large elongated bodies with strong rotational leverage), the pipeline automatically retries compaction once using principal moments of inertia floored at 1.0 (Supplementary Note 1).

Three temporary stabilization interactions (radial springs anchoring bodies to the sphere center, neighbor-coherence springs during initial expansion, and soft-repulsion pair potentials) are zeroed (*k* = 0) before the UC3B stage so they do not enter the final energy function.

### Simulation protocol

The UC3B stage releases rigid-body constraints and runs in two phases. In phase 1, forces activate incrementally across seven FIRE minimization stages (Fig. 2b): intra-helix bonds and angles remain active while steric repulsion ramps to full strength over stages 1–2, crossover beads relax in stage 3, backbone dihedrals activate in stage 4 while crossover beads are held fixed, crossovers release in stage 5, inter-helix crossover and far bonds ramp across six sub-steps in stage 6, and all terms minimize together in stage 7. The fixed protocol uses one staging iteration with a 62,500-step cap per FIRE minimization call.

In phase 2, the fully activated model is integrated under Langevin dynamics for 2 × 10^6^ steps at *k*_B_*T* = 1.0 with timestep 10^-4^ simulation units, recording 201 frames (every 10,000 steps including the initial state). The reported prediction is the iteratively aligned mean of the final 25 frames, chosen from a window-length analysis to capture plateaued planar bundles without averaging over early transient motion in twisted towers. No post-Langevin quench, annealing schedule, or reference-dependent early stopping is applied. Each trajectory contributes one final-25-frame mean structure, and independent seeds quantify stochastic variability without cross-seed coordinate averaging.

### Force-field specification

The force field registers 9 harmonic bond types and 12 harmonic angle types across near/far and nick variants, using HOOMD-blue conventions *V* = ½*k*(*x* − *x*_0_)^2^. Bonds represent intra-nucleotide *P*–*B*, double- and single-stranded *P*–*P* backbones, *B*–*B* stacking, and *P*–*P* / *B*–*B* crossovers; angles represent *P*–*B*–*P* cross-sections, *B*–*B*–*B* helix axes, *B*–*B*–*P* backbones, and crossover departure/arrival junctions. Because topology construction visits both strands while *B* is shared, *B*–*B* stacking bonds and *B*–*B*–*B* axis angles are instantiated once per strand (two records per interior base-pair step). Nick-axis bend, nick base-axis bend, and nick twist are resolved independently and applied identically to near and far variants. Backbone dihedrals are evaluated from tables on [−π, π] in radians-native harmonic form *V*(φ) = ½κΔφ^2^ with minimum-image displacement Δφ. Crossover dihedrals (b-b-cross-dihedral) use a soft-capped cosine form (δ = 1.2 rad, base κ = 24.82 *k*_B_*T*/rad^2^, φ_0_ = −5.0°) with a lattice-specific crossover-strain rule (reference pitch 32/3 bp/turn; lattice pitch 32/3 bp/turn for square and 10.7 bp/turn for honeycomb; 2° strain bins; φ scale 12.0; 7-bp normalization), indel-strained crossover parameters (κ_indel_ = 110.0 *k*_B_*T*/rad^2^, deletion scale 5.4, insertion scale 2.3, 7.5° deadband), and lattice-specific crossover base-axis equilibrium angles (95.0° square, 88.0° honeycomb).

Excluded-volume interactions use shifted Weeks–Chandler–Andersen (12-6 Lennard-Jones) potentials with cutoff 2^1/6^σ. Neighbor lists exclude same-rigid-body, directly bonded, and constraint-linked pairs; angle-linked 1–3 pairs remain active unless directly bonded. The phosphate electrostatic proxy uses a shifted WCA potential ramped during staging to its final parameters and is not mapped to Debye–Hückel ionic strength. Supplementary Tables 1 and 4 and accompanying machine-readable Source Data enumerate every registered type, coefficient, and code identifier.

### Force-field calibration, sensitivity analysis, and staging ablation

An initial 137-setting, eight-parameter sensitivity surface across five structures characterized dominant parameter directions. Calibration over the seven cryo-EM structures (111,791 paired nucleotides across 54,472 matched base pairs; 115,693 total simulated nucleotides including single-stranded loops, yielding 6.5513 and 6.5546 Å weighted means, both rounding to 6.55 Å) sampled 64 scrambled Sobol points across coupled bonded and crossover parameters (6.93–8.61 Å), followed by noisy expected improvement rounds in BoTorch^27^ (Supplementary Table 3) and targeted crossover-angle and crossover-dihedral refinement jointly balancing cryo-EM RMSD with left- and right-handed twist on the 10 and 11 bp/turn 60-helix honeycomb trimers (b-b-cross-dihedral κ = 24.82 *k*_B_*T*/rad^2^, lattice-specific crossover base-axis angles 95° square and 88° honeycomb). Final parameters are verified in HOOMD-blue 7.2.2 with its native random stream over 12 independent seeds (seeds 42–53) per design and evaluated on the withheld honeycomb brick (7NPN, 12 seeds).

To test parameter-selection sensitivity, we grouped the seven calibration structures into five design families (pairing Pointer v1 with Pointer v2 and Twisttower with Twisttower TC while keeping 48-helix brick, 16-helix bundle, and 126-helix bundle separate) and reselected the nucleotide-weighted minimum over each four-family training split within the candidate pool, reporting the held-out increase relative to seven-design selection (Supplementary Figs. 4 and 5a–c). Controlled staging ablations evaluated phase-1 FIRE variants at seed 42 against the full staged protocol across 12 representative designs spanning unstrained bundles, insertion/deletion-edited objects, and multi-domain assemblies (testing removal of repeated dihedral staging, omission of electrostatics-ramp calls, and collapse to a single simultaneous all-force quench) and four designs chosen to stress the inter-helix force ramp (Source Data). A complementary 90-run, three-seed (seeds 42–44) end-to-end pipeline ablation across nine designs (three multi-domain assemblies, three unstrained cryo-EM bundles, and three insertion/deletion-edited designs) tested the full protocol against a FIRE-only arm omitting Langevin relaxation, a compressed fast-FIRE arm, and a multi-domain arm bypassing rigid-body compaction (Source Data).

### RMSD calculation and cross-simulator comparison

Structural accuracy is quantified by deterministic topology-based base-pair-midpoint RMSD with per-design Kabsch alignment. Simulated coordinates use the UC3B *B* bead; atomic-reference coordinates use the midpoint of the paired purine and pyrimidine ring centroids, matched by deposited Watson–Crick annotations or Cadnano topology (never geometric nearest-neighbor matching). Reference structures require ≥95% resolved double-stranded base pairs (1,312–15,106 matched base pairs per design). The unrelaxed-import baseline is measured on the identical correspondence from idealized lattice coordinates prior to compaction or minimization.

For cross-simulator benchmarking, every value is recomputed directly from trajectories under the identical base-pair-midpoint correspondence across all seven calibration designs and the withheld honeycomb brick (7NPN, 2,869 matched base pairs, 100.0% mapping): UC3B (12 seeds per design), mrDNA (16 replicas per design, multi-resolution 5 bp/bead coarse stage followed by 2 × 10^7^ fine steps at 2 beads/bp in ARBD Brownian dynamics^15^), corrected-sequence oxDNA2 (1 trajectory per design at 0.5 M monovalent salt, 10^9^ production steps after ∼5 h relaxation^9,10^), and static finite-element SNUPI v3.10 (8 CPU cores, ES_MG = 20 mM, comparing published ES_R_CUT = 2.5 nm against 4.0 nm^16^; 16hb aborted during initialization). Standard UC3B predictions score the iteratively aligned mean of the final 25 frames (frames 176–200), whereas cross-simulator comparisons evaluate the final 25% of every trajectory (frames 150–200 for UC3B). Topology mapping fractions are 100.0% for UC3B, 98.53–100.0% for mrDNA, and 97.33–100.0% for oxDNA. Two estimators are computed for every trajectory (mean independently aligned per-frame RMSD and single RMSD of the time-mean structure), alongside the 16-replica mrDNA coordinate ensemble and the Pointer v1 (4V5X) frame-averaging comparison (Supplementary Fig. 5d–g).

### Local geometry residuals and twisted-ribbon analysis

Reference-aligned terminal mean-square error is decomposed into systematic mean-structure error, between-seed variance, and within-seed fluctuation, accompanied by whole-structure and per-helix rigid fits, inter-helix spacing and weave near and away from crossovers, and axial scale (Supplementary Fig. 5a). Coarse helix bend is estimated from cubic centerline fits (≥12 resolved base pairs) and crossover junction angles from 8-bp arm-vector fits across all six pairwise arm angles; both estimators were validated across 9,000 synthetic noisy configurations (worst cell-mean absolute bias ≤1.66° at 0.05 nm noise).

For the Dietz et al. (2009) twisted-ribbon analysis^3^, the left-handed (10 bp/turn, 360 deletions), unedited (10.5 bp/turn), and right-handed (11 bp/turn, 360 insertions) 60-helix honeycomb bricks (10 × 6) were simulated as head-to-tail trimers (eliminating open-end relaxation, alongside standalone monomers in Source Data) across 12 independent seeds under the standard 2 × 10^6^-step UC3B protocol. From the final 25 frames of the interior monomer (Cadnano columns 138–263, 126-column repeat), cross-sectional material-frame rotation relative to the Bishop centerline frame was fitted to obtain signed twist per brick, axial rise, and out-of-axis bend, and propagated head to tail to compute polymerized ribbon handedness and 180° half-turn pitch against TEM node-spacing measurements (Fig. 4a). The same slab decomposition was applied to the honeycomb cryo-EM benchmarks (48-helix brick, 16-helix bundle, 126-helix bundle) and their deposited atomic models.

For the bent bundles of Dietz et al.^3^, each relaxed structure was reduced to a bundle centerline indexed by Cadnano base position, computed as the mean position of the scaffold nucleotides at that base position across the 18 helices. A straight line was fitted to the centerline of each arm (base positions 30–163 and 285–417, which lie at least 14 positions from every insertion or deletion in the seven designs and from the arm ends), and the bend is the angle between the two fitted directions, with 0° for a straight bundle (Source Data).

### Curated benchmark set

The curated benchmark comprises 120 unique public Cadnano designs collected at fixed revisions from public repositories and data deposits, partitioned into 39 unstrained single-domain bundles and monolayers (including Rothemund’s 2006 shapes and unstrained cryo-EM references), 31 insertion/deletion-strained single-domain designs (including twist-corrected monolayers and edited cryo-EM bundles), and 50 multi-domain rigid-body assemblies (provenance manifest in Source Data). Every design is run once (seed 42) under the fixed HOOMD-blue 7.2.2 protocol alongside automated quality checks for bond lengths (<0.15 nm or >5.0 nm), coordinate finiteness, periodic-image wraps, and minor-groove chirality (Supplementary Fig. 6 and Source Data).

### Neural network trained on UC3B simulations

We trained a graph neural network with E(3)-equivariant message-passing layers and an SE(3)-equivariant body-frame polynomial deformation head to initialize UC3B energy minimization directly from idealized Cadnano lattice coordinates (Fig. 5 and Supplementary Fig. 8). The input graph places one node at every UC3B bead (*P*_fwd_, *B*, and *P*_rev_), embedding six chemical/topological node roles (base:parity:0/1, base:ss, phosphate:ds/ss, unknown) summed with a two-layer SiLU/LayerNorm MLP over six node scalars (charge, diameter, mass, and log(1 + degree) for bonds, angles, and dihedrals). Undirected edges connect the endpoint pairs of all registered bonds, angles (1–3 pairs), and dihedrals (1–4 pairs), plus axial base-pair skip connections at strides 2, 4, 8, and 16 bp (32 edge types), paired with a normalized crossover-strain angle scalar (degrees / 180). Four sequential E(3)-equivariant message-passing trunk layers (width 96, edge embedding 32, unit-vector coordinate updates bounded at 2.0 nm per layer, 69,121 parameters per layer) feed parallel one-layer equivariant heads for the terminal mean coordinates and an auxiliary Phase-1 minimum, plus a Softplus RMSF head (378,347 parameters active at inference; 457,069 total including the two training-only auxiliary heads). On top of the mean head, a zero-initialized global deformation head (19,782 parameters) builds a deterministic proper body frame *Q* □ SO(3) from the centered principal covariance axis and indexed coordinate moments (linear, quadratic, and cubic in fixed node order *k* □ [−1, 1], detached from gradients), evaluates all 34 centered and RMS-normalized degree 1–4 monomials in scaled body coordinates, and predicts 34 × 3 = 102 coefficients of a smooth global residual displacement added back in the body frame.

The network was warm-started from a 400-epoch base checkpoint without the global head and jointly fine-tuned on 12-seed UC3B targets (iteratively aligned terminal mean, Phase-1 minimum, and per-bead RMSF) across the seven cryo-EM calibration designs; withheld 7NPN was excluded from base pretraining, fine-tuning, checkpoint selection, and smoothing-strength selection. Training used AdamW (trunk learning rate 2 × 10^-4^, global-head learning rate 5 × 10^-3^, zero weight decay, gradient norm clipping 1.0, bfloat16 mixed precision, random SO(3) rotation augmentation every epoch) for 4,000 epochs (34 min on one NVIDIA H100 GPU; patience 400), minimizing mean coordinate MSE plus 0.5× bond-length MSE on both the mean and auxiliary Phase-1 minimum heads (1.0× auxiliary weight) plus 0.1× RMSF MSE. The checkpoint at epoch 3,992 was selected by lexicographic minimum of worst-case then mean training-design RMSD.

At inference, a bond-graph Laplacian low-pass filter, (*I* + λ*L*)^-1^ solved by conjugate gradients at λ = 30 (selected on the seven calibration designs as the lowest tested λ reaching zero bonds below 0.15 nm across all seven calibration structures and passing live FIRE and Langevin runs without integrator crashes), removed all bonds shorter than 0.15 nm in the eight structures tested before 10,000 steps of FIRE minimization refined the coordinates under the UC3B force field without Langevin dynamics (Supplementary Fig. 8). In Fig. 5b–d, Route C and Route D timings report the standalone multithreaded C99 FIRE stage (1.9–17.6 s, mean 8.4 s, on eight AMD EPYC zen4 CPU cores, whose energies agreed with HOOMD-blue to seven significant digits across all eight cryo-EM structures), excluding the GNN forward pass (∼0.02 s on an H100 GPU or <0.5 s on CPU) and CPU Laplacian smoothing (∼0.8 s; 0.13 s on 7NPN); by contrast, the 120-design curated benchmark (14.2 s median) reports complete end-to-end CPU wall time including topology detection, posing, smoothing, and 10,000-step C99 FIRE on eight threads.

For direct comparison, DeepSNUPI (SSDL-SNU/DeepSNUPI, seven released checkpoints of 7,743,052 parameters each, 54,201,364 parameters total across pre_train, small, bend, twist, hinge, wf2D, and wf3D) was evaluated on the same eight pinned Cadnano inputs in its documented PyTorch 2.0 / PyTorch Geometric 2.3.1 environment on an NVIDIA GeForce RTX 4090 GPU and on eight CPU cores. Initial base-pair graphs (*_DGNN_INIT.mat) were generated with SNUPI v3.10 (DO_STT 0, DO_DYN 0, GEN_INIT_DGNN 1), where 16hb (7ARQ) failed inside set_HJ_INFO. Because DeepSNUPI encodes raw Cartesian coordinates without translation invariance, each SNUPI v3.10 graph was evaluated both as exported (origin-centered) and after rigid translation into DeepSNUPI’s native training quadrant (x_min = +5 nm, y_mean = −44 nm, z_mean = +30.5 nm, matching the median centroid of 25 shipped benchmark samples). For each design, all seven ensemble models were scored by DeepSNUPI’s internal physics energy (get_model_prediction), followed by 200 steps of GPU physics self-refinement (self_refinement, lr = 5 × 10^-5^, epsilon = 0.01, coeff_ele = 1). Predictions were mapped to cryo-EM base-pair midpoints using each node’s virtual-helix index (x[:, 6]) and scored under the same proper Kabsch RMSD estimator (det = +1) used for all simulators; DeepSNUPI’s two shipped sequence-specific cryo-EM samples (2020_NatComm_Pointer_v2 and 2020_NatComm_TwistTower_TWCR_mod_delBPHJ) were scored identically as a verification control (Source Data).

### Fast structure prediction and synthetic design library

The fast predictor matches the initial posing strategy to the large-scale deformation each design requires, then refines every pose under the same UC3B force field (Fig. 5e). An automated analysis of the unrelaxed blueprint identifies rigid domains, inter-domain connections, self-closing rings, and programmed curvature, and assigns the design to a posing route. Coaxial rings are ordered by connectivity and embedded on a common surface of revolution, with azimuthal phases set by inter-ring crossovers and single-stranded linkers placed by Laplacian interpolation. Multi-domain assemblies are posed as connected rigid bodies: an attention-based network (236,081 parameters, trained on 1,600 synthetic reverse-folded assemblies) predicts inter-domain distances, and an SE(3)-equivariant network (196,228 parameters) refines domain positions and orientations before steric clashes are removed and flexible domains are subdivided axially where needed (nUC3B); a training-free alternative derives starting arrangements from connectivity-graph distances (gUC3B). Single-domain bundles with substantial programmed curvature are pre-bent as elastic beams by integrating the axial strain introduced by base-pair insertions and deletions. Remaining single-domain designs are posed by the equivariant graph neural network and bond-graph smoothing described above, while thin twist-corrected sheets proceed directly to minimization. Every pose undergoes 10,000 steps of FIRE minimization on the CPU and a physical quality check requiring finite coordinates and all bonds between 0.15 and 5.0 nm. Structures that fail receive one additional local minimization, and any persistent failure escalates automatically to full rigid-body compaction and 2 × 10^6^-step Langevin dynamics. Agreement with full UC3B is measured as helix-axis RMSD after iterative closest-point alignment over proper rotations. Routing thresholds and solver settings are documented in Supplementary Note 10 and the released code.

To test generalization and quantify how vertex linker length governs folding, we generated 250 synthetic multi-domain origami designs (synlib250), each with one circular scaffold, no circular staples, and no out-of-phase crossovers. The library spans 11 asymmetric wireframe and hinge families across six bundle cross-sections (four- and eight-helix square-lattice and six-, eight-, ten-, and twelve-helix honeycomb-lattice), including a balanced 90-design sweep of single-stranded DNA linker length (*L*_ss_ = 1, 2, 3, 4, 5, 7, 10, 14, and 20 nt) across five motifs in six- and ten-helix bundles. All 250 designs were simulated with the full 2 × 10^6^-step UC3B protocol in HOOMD-blue 7.2.2; two designs required adjusted numerical stability settings without topology changes (Supplementary Note 10). Vertex crowding was measured as the number of bead pairs from distinct rigid bodies within 1.8 nm, and wireframe folding accuracy as the RMSD between domain centroids and ideal edge midpoints after symmetry-aware alignment. To test whether simulated equilibria improve inter-domain distance prediction, we trained a larger distance-prediction network (603,061 parameters) on 213 of the library equilibria blended with 2,400 reverse-folded assemblies and evaluated it on the remaining 37 equilibria; blind benchmarks used the default weights, and the expanded checkpoint is archived on Zenodo.

### Computational infrastructure

All production physics simulations run in a versioned CUDA-enabled Apptainer/Docker container packaging HOOMD-blue 7.2.2 (image SHA-256 9ebea816e7d7a7aa7061f0319ee7d6ab7aa86c98a17848da1d25f6603d02130c, simulator commit 664c5ed, force-field ID uc3b-20261208, recorded under its development alias nopb-20261208 in raw trajectory logs) using the native HOOMD 7 random stream and GPU Cell neighbor list. Subsequent repository commits through the archived release (9ea0e3b) added the unified --mode auto fast-mode entry point, Colab notebook, and documentation without modifying the production UC3B force-field parameters or full-protocol integrator. Every run logs container checksum, input hash, parameters, and seed. GPU timings are reported on NVIDIA H100 NVL GPUs alongside workstation benchmarks on an NVIDIA GeForce RTX 4090; CPU fast-mode and SNUPI timings are reported on eight AMD EPYC zen4 cores.

During manuscript preparation, we used Google Gemini 4 Neon and Anthropic Claude Fable 5.2 to assist with language editing, figure formatting, and development of code for data processing and visualization. The authors reviewed and edited the resulting material and take responsibility for the final manuscript.

## Data availability

Deposited atomic references are available from the Protein Data Bank under accession codes 4V5X, 7ARE, 7ART, 7ARV, 7ARY, 7ARQ, and 7AS5 (calibration) and 7NPN (withheld). Source Data for all figures, force-field parameters (Supplementary Table 1), the 120-design curated benchmark inputs with their provenance manifest and source citations, complete seed-42 simulation outputs for the cryo-EM designs, helix-centerline reductions for the 120-design benchmark, and the complete 250-design single-scaffold synlib250 synthetic library (Cadnano JSONs, manifest, Full-UC3B summary/axes, and linker-length phase data) are archived on Zenodo (https://doi.org/10.5281/zenodo.25210035).

## Code availability

The unified pyOrigamiSim source code (including origamisimulations/fast/ with --mode auto|neural|geometric|physics, bundled default neural checkpoints, and auto-compiled uc3b_fire.c), HOOMD-blue 7.2.2 build recipe, Apptainer/Docker container definitions, example test workflow, and Colab notebook are publicly available at GitHub (https://github.com/douglaslab/pyOrigamiSim) and archived on Zenodo (https://doi.org/10.5281/zenodo.25210035), together with the figure-reproduction scripts, standalone neural training/evaluation code and weights (06_neural_surrogate_and_c99_fire.tar.gz, including archived rb_poser_phys_250.pt), and the synlib250 archive (07_synlib250_synthetic_library.tar.gz).

## Acknowledgements

This work was supported by the National Institutes of Health (R35GM125027 to S.M.D.). We thank Jacob Majikes for contributing benchmark designs. This work used computing resources from Texas Tech University (REPACSS), the San Diego Supercomputer Center (Expanse), and Purdue University (Anvil) through allocation BIO260166 from the Advanced Cyberinfrastructure Coordination Ecosystem: Services & Support (ACCESS) program, supported by U.S. National Science Foundation grants #2138259, #2138286, #2138307, #2137603, #2138296, and #2404438.

## Author contributions

T.A. and S.M.D. conceptualized the project. T.A. performed research, wrote software, and analyzed data. N.F. provided software support. P.D. performed research. S.M.D. provided resources, supervised the project, wrote software, analyzed data, and wrote the manuscript with input from all authors.

