## Supplementary Information for "Rapid prediction of DNA origami structure by staged energy minimization"

[1] Department of Cellular and Molecular Pharmacology, University of California, San Francisco, San Francisco, CA 94143, USA
* Correspondence: turalaksel@gmail.com or shawn.douglas@ucsf.edu


#### Contents


##### Supplementary Tables

- **Supplementary Table 1** — UC3B force-field parameters (HOOMD-blue 7.2.2)
- **Supplementary Table 2** — Structural accuracy on the seven cryo-EM calibration designs and one withheld design
- **Supplementary Table 3** — Historical model-selection confirmation (HOOMD-blue 7.1.0, seeds 169–180)
- **Supplementary Table 4** — UC3B implementation details and code crosswalk
- **Supplementary Table 5** — Published-default versus cutoff-tuned SNUPI v3.10 across all eight designs (Note 4)
- **Supplementary Table 6** — Stage-1 electrostatic parameter probe on Pointer v1 and 48hb brick (Note 4)
- **Supplementary Table 7** — Stage-2 SNUPI v3.10 sweep across seven converging designs (Note 4)
- **Supplementary Table 8** — Historical terminal Langevin leg-length ladder (Note 6)
- **Supplementary Table 9** — Historical split-half terminal motion and signed ΔRMSD (Note 6)
- **Supplementary Table 10** — Protocol parameters and observed benchmark runtimes (Note 7)

##### Supplementary Figures (1–10)

- **Supplementary Figures 1–10** — Coarse-grained representations, force-field gallery, rigid-body compaction, parameter sweeps, calibration sensitivity and cross-simulator contrasts, 120-design Full UC3B benchmark gallery and Full vs. nUC3B runtimes, Rothemund 2006 twist-correction sweep, graph neural network architecture and DeepSNUPI contrast, 120-design Unified nUC3B gallery, and unified fast predictor accuracy, rescues, and synlib250 synthetic library

##### Supplementary Notes

- **Supplementary Note 1** — Troubleshooting difficult designs (Supplementary Note Figs. 1–10)
- **Supplementary Note 2** — Protocol stage ablations and evaluated approaches that did not improve accuracy (Supplementary Note Fig. 11)
- **Supplementary Note 3** — Force-field optimization, sensitivity analysis, and structural residuals (Supplementary Note Fig. 12)
- **Supplementary Note 4** — Independent SNUPI v3.10 verification and electrostatic cutoff tuning (Supplementary Note Fig. 13)
- **Supplementary Note 5** — Neural proposal, C99 fast-FIRE backend, and DeepSNUPI comparison (Supplementary Note Fig. 14)

- **Supplementary Note 6** — Terminal Langevin leg length and global terminal controls
- **Supplementary Note 7** — Runtime and convergence atlas (Supplementary Note Fig. 15)
- **Supplementary Note 8** — Trajectory and replica averaging strategies (Supplementary Note Fig. 16)
- **Supplementary Note 9** — Structural correspondence and RMSD measurement harmonization
- **Supplementary Note 10** — Unified fast predictor (nUC3B / gUC3B) and 250-design synthetic library (synlib250; Supplementary Note Fig. 17)

### Supplementary Table 1

#### UC3B force-field parameters (HOOMD-blue 7.2.2)

| ID | Family | Registered type(s) | Potential | Stiffness ($k$, $\kappa$, or $\varepsilon$) | Coordinate ($r_0$, $\theta_0$, $\varphi_0$, or $\sigma$) | Status and notes |
| --- | --- | --- | --- | --- | --- | --- |
| B1 | Bond | p-p-rigid-near/far | Harmonic | 1200 $k_BT/\mathrm{nm}^2$ | 0.6805 nm | $k$ calibrated |
| B2 | Bond | p-p-soft-near/far | Harmonic | 1000 $k_BT/\mathrm{nm}^2$ | 0.6805 nm | Fixed (ssDNA backbone) |
| B3 | Bond | p-p-cross | Harmonic | 1000 $k_BT/\mathrm{nm}^2$ | 0.6800 nm | $r_0$ calibrated |
| B4 | Bond | p-b | Harmonic | 1000 $k_BT/\mathrm{nm}^2$ | 0.9777 nm | $r_0$ calibrated |
| B5 | Bond | b-b-near/far | Harmonic | 1000 $k_BT/\mathrm{nm}^2$ | 0.2963 nm | $r_0$ calibrated; 2 records/interior bp step |
| B6 | Bond | b-b-cross | Harmonic | 1000 $k_BT/\mathrm{nm}^2$ | 2.1598 nm | $r_0$ calibrated |
| A1 | Angle | p-b-p-angle | Harmonic | 200 $k_BT/\mathrm{rad}^2$ | 120.0° (2.0944 rad) | Fixed minor-groove cleft |
| A2 | Angle | axis-angle-near/far | Harmonic | 800 $k_BT/\mathrm{rad}^2$ | 180.0° ($\pi$ rad) | Fixed; 2 records/interior bp step |
| A3 | Angle | axis-angle-near/far-nick | Harmonic | 80 $k_BT/\mathrm{rad}^2$ | 180.0° ($\pi$ rad) | Calibrated factor 0.10× parent |
| A4 | Angle | b-b-p-angle-near/far | Harmonic | 1000 $k_BT/\mathrm{rad}^2$ | 90.0° ($\pi/2$ rad) | Fixed |
| A5 | Angle | b-b-p-angle-near/far-nick | Harmonic | 0 $k_BT/\mathrm{rad}^2$ | 90.0° ($\pi/2$ rad) | Calibrated factor 0× parent |
| A6 | Angle | b-b-cross-angle | Harmonic | 1000 $k_BT/\mathrm{rad}^2$ | 95.0° sq / 88.0° hc | Lattice-specific equilibrium angle |
| A7 | Angle | p-p-cross-angle-departure | Harmonic | 100 $k_BT/\mathrm{rad}^2$ | 28.6° (0.5000 rad) | $k$ calibrated; shared across lattices |
| A8 | Angle | p-p-cross-angle-arrival | Harmonic | 100 $k_BT/\mathrm{rad}^2$ | 63.0° (1.1000 rad) | $k$ calibrated; shared across lattices |
| A9 | Dihedral | backbone-dihedral-near/far | Harmonic-rad | 0.0762 $k_BT/\mathrm{rad}^2$ | 34.3° (0.5984 rad) | Fixed; minimum-image $\Delta\varphi$ |
| A10 | Dihedral | backbone-dihedral-near/far-nick | Harmonic-rad | 0.00213 $k_BT/\mathrm{rad}^2$ | 34.3° (0.5984 rad) | Fixed factor 0.028× parent |
| A11 | Dihedral | b-b-cross-dihedral | Soft-capped cosine | 24.82 $k_BT/\mathrm{rad}^2$ (110.0 indel) | $\varphi_0$ = −5.0° ($\delta$ = 1.2 rad) | Calibrated; lattice crossover-strain rule* |
| N1 | Nonbonded | h-h | Shifted WCA | 1.00 $k_BT$ | $\sigma$ = 0.850 nm | Cutoff $2^{1/6}\sigma$ = 0.954 nm |
| N2 | Nonbonded | p-b | Shifted WCA | 1.00 $k_BT$ | $\sigma$ = 0.6805 nm | Cutoff $2^{1/6}\sigma$ = 0.764 nm |
| N3 | Nonbonded | p-p-intrin/inter | Shifted WCA | 0.11723 $k_BT$ | $\sigma$ = 0.951 nm | Electrostatic proxy (cutoff 1.067 nm); ramps from $\varepsilon$ = 1, $\sigma$ = 0.6805 nm |
| — | Nonbonded | b-b (ssDNA) | Shifted WCA | 1.00 $k_BT$ | $\sigma$ = 0 nm | Disabled (zero cutoff) |

UC3B force-field specification (uc3b-20261208, simulator commit 664c5ed) using HOOMD-blue potential conventions $V = ½k(x - x_0)^2$ for bonds, angles, and radians-native dihedrals, and shifted Weeks–Chandler–Andersen (WCA) potentials with cutoff $2^{1/6}\sigma$ for nonbonded pairs; graphical interaction terms appear in Supplementary Figure 2. *Lattice-specific crossover-strain rule: reference pitch 32/3 bp/turn, lattice pitch 32/3 bp/turn (square) or 10.7 bp/turn (honeycomb), 2° strain bins, $\varphi$ scale 12.0, 7-bp normalization, indel stiffness $\kappa_{indel}$ = 110.0 $k_BT/\mathrm{rad}^2$, deletion/insertion scales 5.4/2.3 with a 7.5° deadband, background conservation on, and crossover bond-length slope off. Neighbor lists exclude same-rigid-body, directly bonded, and constraint-linked pairs while keeping 1–3 angle pairs active. Full machine-precision parameters are archived in Source Data (table_s1_force_field_parameters.tsv and Supplementary_Tables.xlsx).

### Supplementary Table 2

#### Structural accuracy on the seven cryo-EM calibration designs and one withheld design

| Design or aggregate | Matched / expected bp | Mean RMSD ± cross-seed SD (Å) | Seed-mean 95% CI (Å) | Change when family withheld (Å) |
| --- | --- | --- | --- | --- |
| Pointer v1 (4V5X) | 7,216 / 7,249 | 5.41 ± 0.09 (5.4087 ± 0.0928) | [5.35, 5.47] | 0.00 |
| Pointer v2 (7ARE) | 7,229 / 7,249 | 5.19 ± 0.07 (5.1914 ± 0.0720) | [5.15, 5.24] | 0.00 |
| 48-helix brick (7ART) | 8,064 / 8,064 | 5.47 ± 0.11 (5.4739 ± 0.1079) | [5.41, 5.54] | 0.00 |
| Twisttower (7ARV) | 7,909 / 8,010 | 7.81 ± 0.28 (7.8082 ± 0.2837) | [7.63, 7.99] | +0.72 |
| Twisttower TC (7ARY) | 7,636 / 7,750 | 7.07 ± 0.29 (7.0674 ± 0.2850) | [6.89, 7.25] | +0.72 |
| 16-helix bundle (7ARQ) | 1,312 / 1,312 | 8.08 ± 0.13 (8.0807 ± 0.1280) | [8.00, 8.16] | 0.00 |
| 126-helix bundle (7AS5) | 15,106 / 15,106 | 7.27 ± 0.09 (7.2714 ± 0.0926) | [7.21, 7.33] | 0.00 |
| **Nucleotide-weighted mean (7 calibration)** | — | **6.55 ± 0.06 (6.5546 ± 0.0596)** | **[6.52, 6.59]** | **+0.20** |
| **Equal-design mean (7 calibration)** | — | **6.61 ± 0.06 (6.6145 ± 0.0579)** | **[6.58, 6.65]** | **+0.21** |
| **B brick, withheld (7NPN)** | **2,869 / 2,869** | **4.99 ± 0.21 (4.9865 ± 0.2110)** | **[4.85, 5.12]** | — |
| **Nucleotide-weighted mean (all 8)** | — | **6.47** | — | — |

Symmetric base-pair-midpoint RMSD evaluated in HOOMD-blue 7.2.2 (container SHA-256 9ebea816..., native random stream, production release runs) over 12 independent trajectories per design (seeds 42–53, iteratively aligned mean of the final 25 frames of the $2 \times 10^6$-step window; coordinates are not averaged across seeds). Intervals are 95% $t$ intervals over the 12 seed means. Nucleotide weighting uses total simulated nucleotides (115,693 nt including single-stranded loops → 6.5546 Å; weighting by 54,472 matched base pairs across 111,791 paired nucleotides gives 6.5513 Å, both rounding to 6.55 Å). The rightmost column reports family-level parameter-selection sensitivity when related design families (Pointer v1/v2 together, Twisttower/Twisttower TC together, averaging +1.52 Å on Twisttower and −0.12 Å on Twisttower TC to +0.72 Å for the family) are withheld during reselection across the 73-candidate optimization pool (Note 3 also reports the broader 109- and 348-candidate pools).

### Supplementary Table 3

#### Historical model-selection confirmation (HOOMD-blue 7.1.0, seeds 169–180)

During historical bonded-parameter selection (earlier phase-binned crossover dihedral), candidate settings were evaluated against the untuned minor-groove model across all seven calibration designs with matched seeds 169–180 in HOOMD-blue 7.1.0 at the $2 \times 10^6$-step window. Intervals for same-seed effects are 95% $t$ intervals over the 12 matched seeds.

| Setting | Nt-weighted RMSD (Å) | Δ vs. untuned (Å; 95% CI) | Equal-design RMSD (Å) | Δ vs. untuned (Å; 95% CI) |
| --- | --- | --- | --- | --- |
| Untuned minor-groove model | 7.5709 | 0 | 7.5867 | 0 |
| Best first-round Bayesian observation | 6.8841 | −0.6868 [−0.7350, −0.6387] | 6.8978 | −0.6889 [−0.7317, −0.6461] |
| Crossover strain reference alone | 6.6892 | −0.8817 [−0.9178, −0.8456] | 6.7526 | −0.8341 [−0.8670, −0.8012] |
| Sobol runner-up | 6.4612 | −1.1096 [−1.1544, −1.0649] | 6.6228 | −0.9638 [−1.0062, −0.9215] |
| **Selected setting** | **6.3920** | **−1.1789 [−1.2406, −1.1172]** | **6.6074** | **−0.9793 [−1.0435, −0.9151]** |

Per-design selected minus untuned shifts (Å, 95% CI): Pointer v1 −0.4455 [−0.4884, −0.4026] (6.0526 → 5.6071), Pointer v2 −0.8585 [−0.9019, −0.8151] (6.3191 → 5.4606), 48hb brick −1.1771 [−1.2318, −1.1223] (6.7036 → 5.5265), Twisttower −3.3949 [−3.5688, −3.2210] (10.9331 → 7.5381), Twisttower TC −0.4248 [−0.6930, −0.1565] (7.5587 → 7.1340), 16hb +0.4920 [+0.3877, +0.5962] (7.9749 → 8.4669), and 126hb −1.0462 [−1.1117, −0.9806] (7.5648 → 6.5186). Across the Kube regions of the two Twisttower structures at 4× production length, pooled absolute regional-twist error moved from 0.1665 to 0.1545 deg/bp (matched change −0.0120 deg/bp [−0.0161, −0.0080]). Full release verification precision is reported in Supplementary Table 2 and Source Data.

### Supplementary Table 4

#### UC3B implementation details and code crosswalk

| Blueprint ID | Code identifier(s) | Instantiation / runtime detail |
| --- | --- | --- |
| B1–B6 | p-p-rigid-near/far, p-p-soft-near/far, p-p-cross, p-b, b-b-near/far, b-b-cross | Interior b-b-near/far bonds instantiate twice per bp step (summed across both strands) |
| A1–A8 | p-b-p-angle, axis-angle-near/far{,-nick}, b-b-p-angle-near/far{,-nick}, b-b-cross-angle, p-p-cross-angle-{departure,arrival} | Interior axis-angle-near/far instantiate twice per bp step; nick multipliers apply independently to near/far |
| A9–A11 | backbone-dihedral-near/far{,-nick}, b-b-cross-dihedral | backbone-dihedral uses minimum-image radians; b-b-cross-dihedral uses 2°-binned softcap-cos with background conservation |
| N1–N3 | h-h, p-b, p-p-intrin/inter, b-b (disabled) | N3 ramps from $\varepsilon = 1$, $\sigma = 0.6805$ nm during staged minimization; exclusions omit same-RB, bonded, and constraint pairs (1–3 active) |

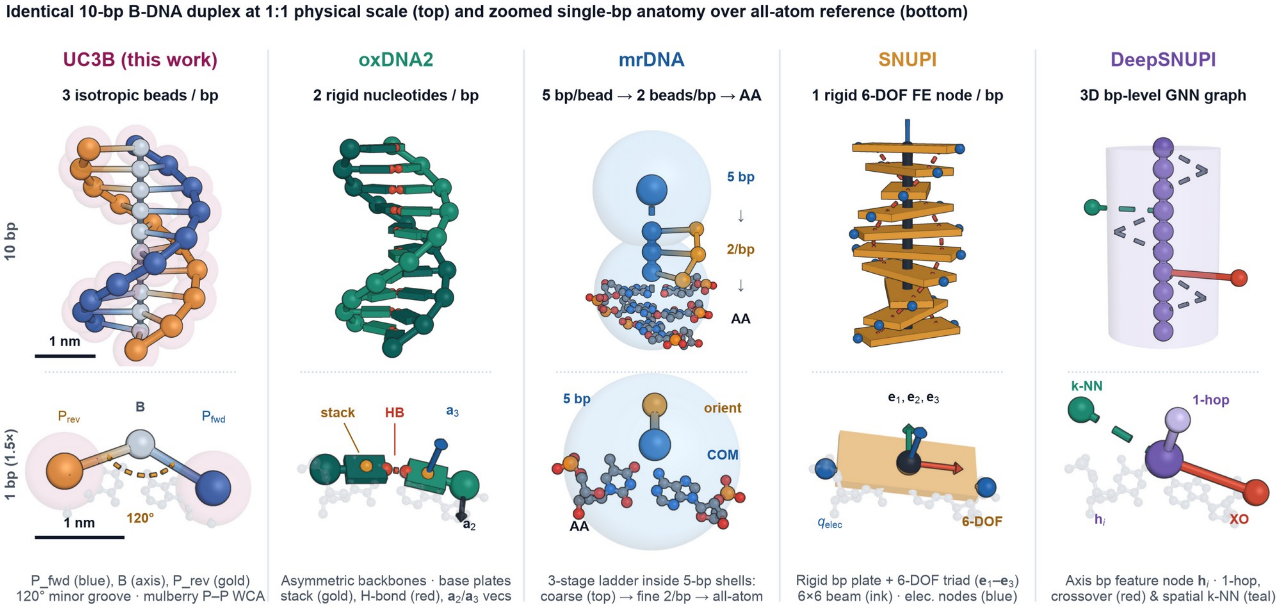


**Supplementary Figure 1 | Coarse-grained DNA origami representations at matched scale.** Identical 10-bp B-DNA duplex at 1:1 scale (top) and single base pair at 1.5× zoom over an all-atom reference (bottom; scale bars, 1 nm) comparing UC3B (three beads per base pair), oxDNA2 (two rigid nucleotides), mrDNA (multi-resolution from 5 bp per bead to all-atom), SNUPI (one rigid 6-DOF base-pair node with beam stiffness), and DeepSNUPI (base-pair graph with 1-hop, crossover, and spatial *k*-NN edges). Interaction terms are compared in Supplementary Fig. 2.

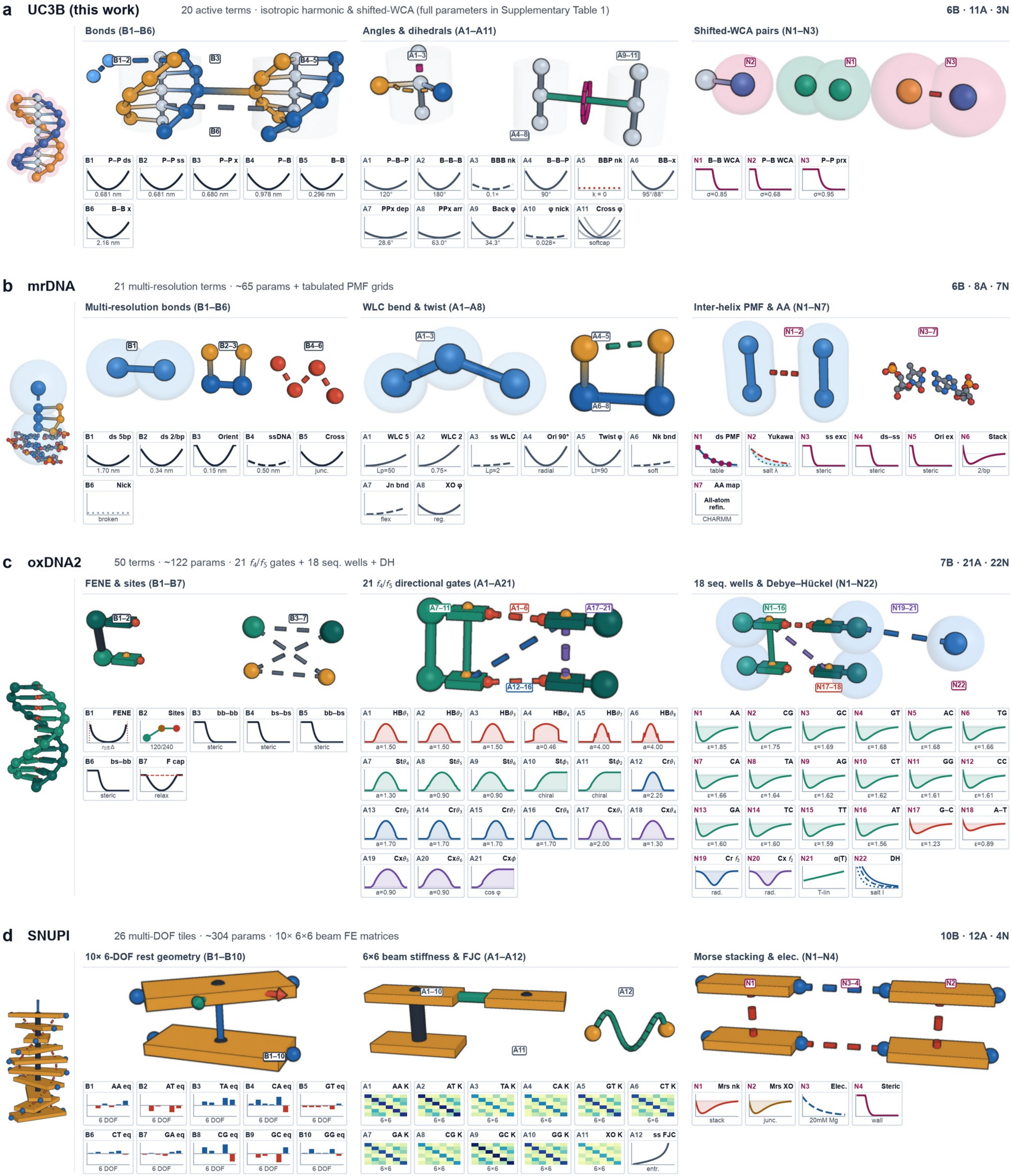


**Supplementary Figure 2 | Force-field terms and parameter counts across simulators.** Analytical interaction terms grouped beneath their 3D molecular geometries (bonded, angular or orientational, and nonbonded terms) for **a**, UC3B (20 active terms; full parameters in Supplementary Table 1), **b**, mrDNA (21 multi-resolution terms, ~65 parameters plus tabulated grids), **c**, oxDNA2 (50 terms, ~122 parameters), and **d**, SNUPI (26 interaction tiles, ~304 parameters).

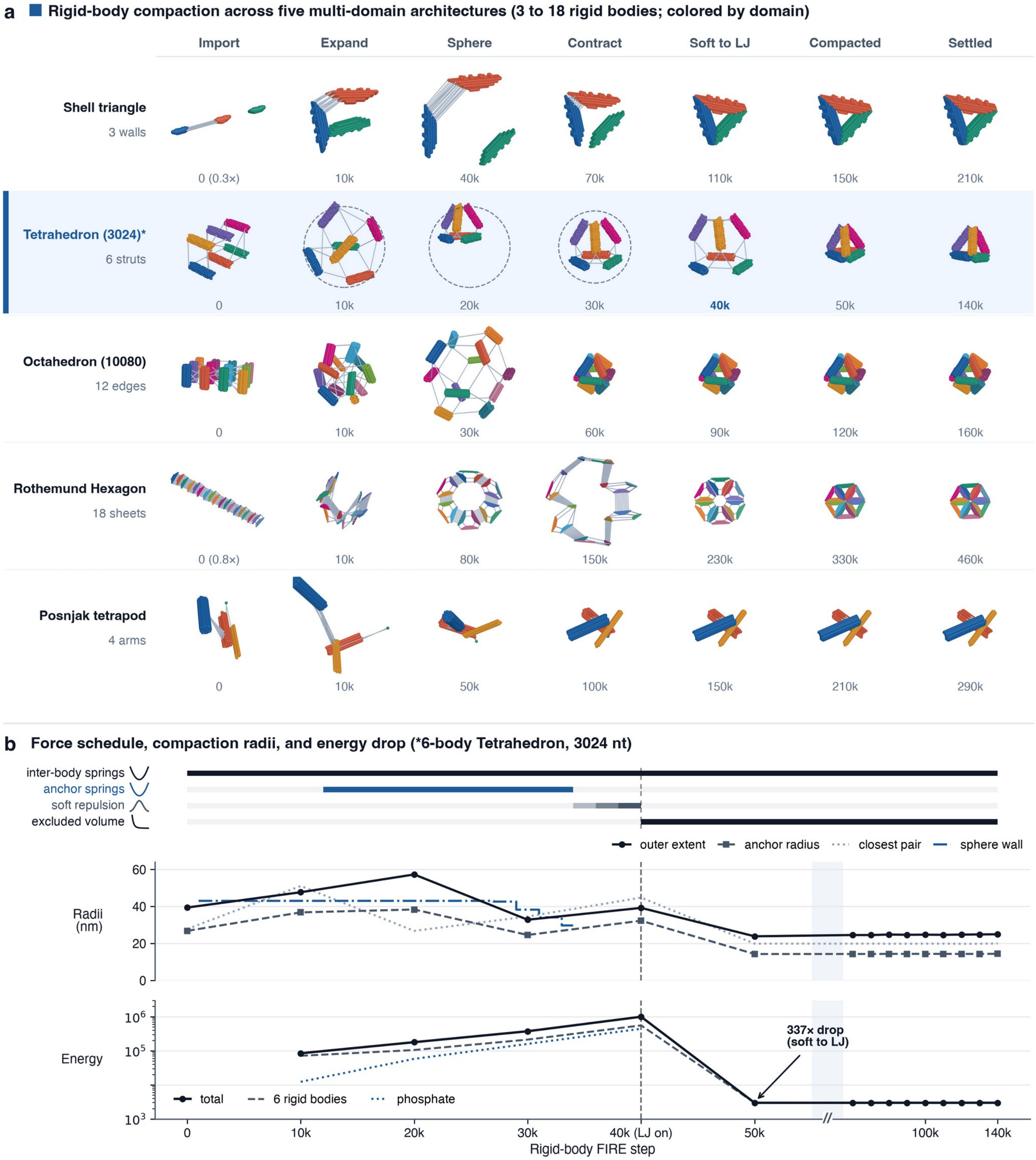


**Supplementary Figure 3 | Rigid-body compaction of multi-domain designs.** **a**, Compaction trajectories for five designs with 3 to 18 rigid bodies: Shell triangle (3), Tetrahedron (6; 3,024-nt scaffold), Octahedron (12; 10,080-nt scaffold), Rothemund Hexagon tc48 (18; 240-nm hexagon), and Posnjak tetrapod (4 arms). Domains are colored distinctly and joined by light-grey crossover springs at matched scale within each row; parenthetical factors mark zoomed-out initial blueprints. **b**, Compaction schedule for the highlighted Tetrahedron showing active force terms, structural radii, and potential energy, which drops 337× at the 40,000-step transition from soft repulsion to Lennard-Jones excluded volume. Troubleshooting and recovery workflows appear in Supplementary Note 1.

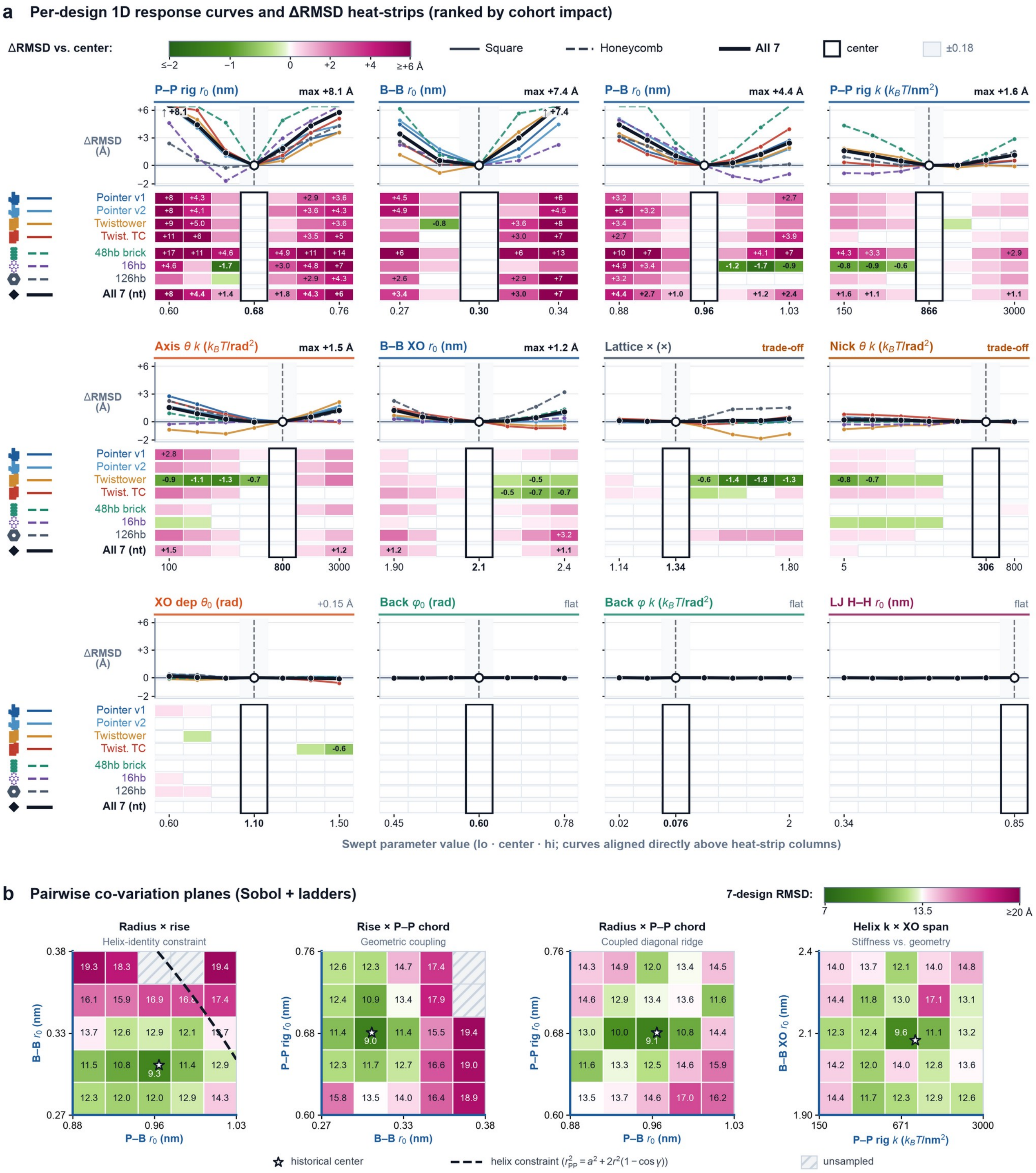


**Supplementary Figure 4 | Sensitivity to twelve force-field parameters.** **a**, One-at-a-time parameter sweeps across the seven cryo-EM calibration designs (73 settings × 7 designs × 3 seeds = 1,533 trajectories), ranked by ΔRMSD impact with per-design curves and signed ΔRMSD heat strips. Sweeps center on an earlier minor-groove calibration (6.41 Å nucleotide-weighted RMSD; slightly shifted baseline centers such as *P–B* 0.96 versus 0.978 nm and *B–B* 0.30 versus 0.296 nm). Bonded rest lengths dominate accuracy, whereas nonbonded cutoffs and backbone dihedral stiffness have little effect over the tested range. **b**, Paired parameter planes from development before minor-groove geometry was introduced, showing coupled helix geometry ($r_{PP}^2 = a^2 + 2r^2(1 - \cos \gamma)$) and stiffness–geometry trade-offs.

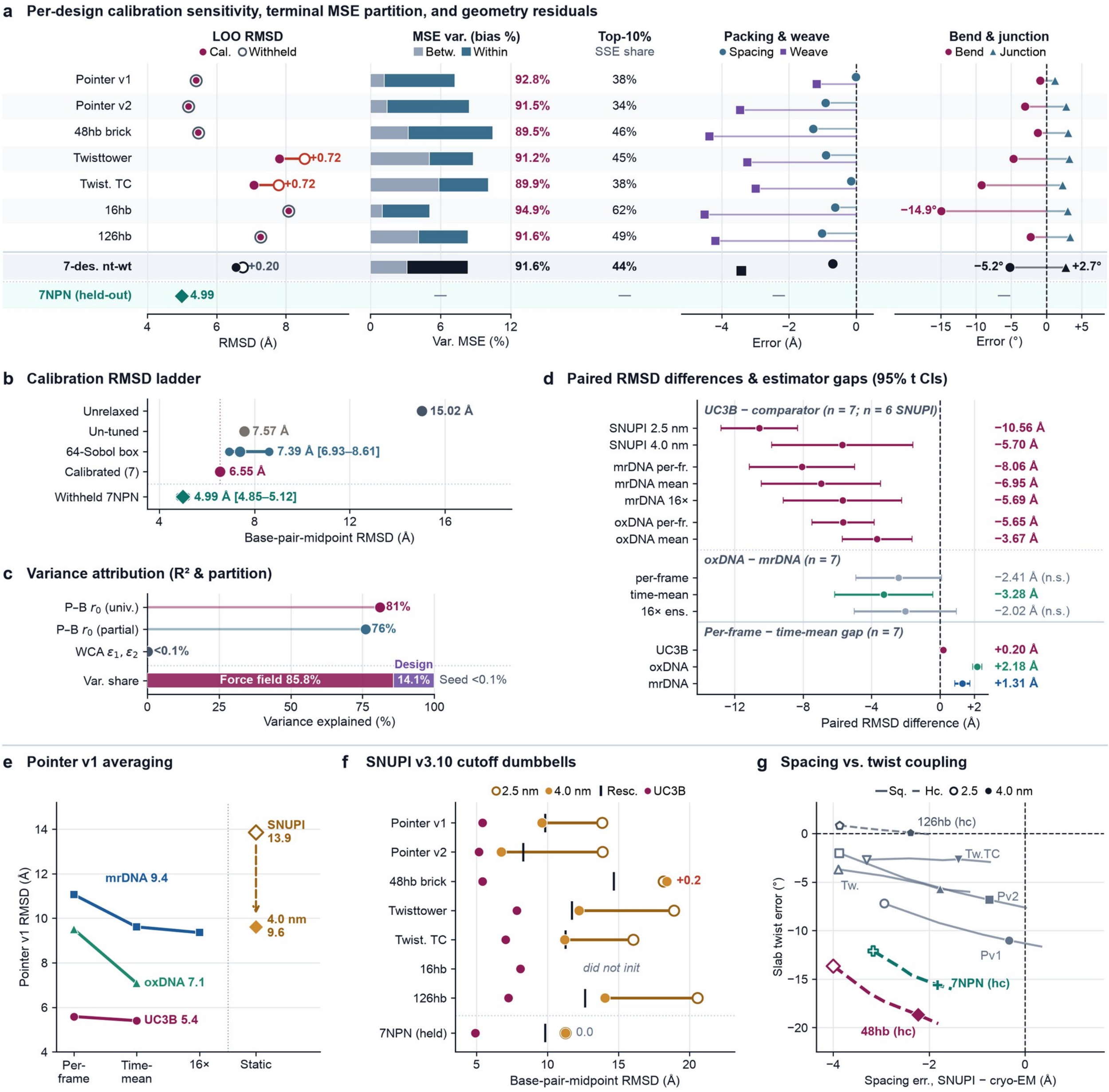



**Supplementary Figure 5 | Calibration sensitivity, residual error decomposition, and simulator contrasts.** **a**, Shared per-design diagnostic matrix across the seven calibration designs, their mean, and withheld 7NPN: leave-one-family-out (LODO) RMSD dumbbells (filled, 7-design calibrated; open, family-withheld from 73-candidate pool; Supplementary Table 2), non-systematic terminal MSE (between-seed and within-seed variance, 0–12% axis) with systematic bias share printed (89.5–94.9%), share of systematic squared error from the worst 10% of base pairs (34–62%), signed inter-helix spacing (−0.004 to −1.28 Å) and weave-amplitude residuals, and signed coarse helix-bend (mean −5.2°) and crossover-junction (+2.7°) residuals (12 seeds). **b**, Nucleotide-weighted RMSD ladder from lattice import (15.02 Å) through starting parameters, 64-point Sobol search range, calibrated force field (6.55 Å), and withheld 7NPN (4.99 Å). **c**, RMSD variance explained across the 137-setting sweep ($R^2$ dots, top) and additive variance partition across force field (85.8%), design (14.1%), and seed (<0.1%, bottom). **d**, Paired cross-simulator RMSD differences and seven-design per-frame minus time-mean estimator gaps (95% $t$ intervals; $n = 7$ designs, $n = 6$ for SNUPI; grey crosses zero). **e**, Pointer v1 (4V5X) RMSD across per-frame, time-mean, and 16-replica averaging alongside static SNUPI v3.10 (2.5 and 4.0 nm cutoffs). **f**, SNUPI v3.10 cutoff dumbbells (open, 2.5 nm; filled, 4.0 nm; tick, transverse-rescaled default; magenta dot, UC3B; 16hb failed to initialize). **g**, SNUPI inter-helix spacing versus slab-twist error across 2.5–4.0 nm cutoffs (solid, square; dashed, honeycomb; highlighting honeycomb 48hb and withheld 7NPN).

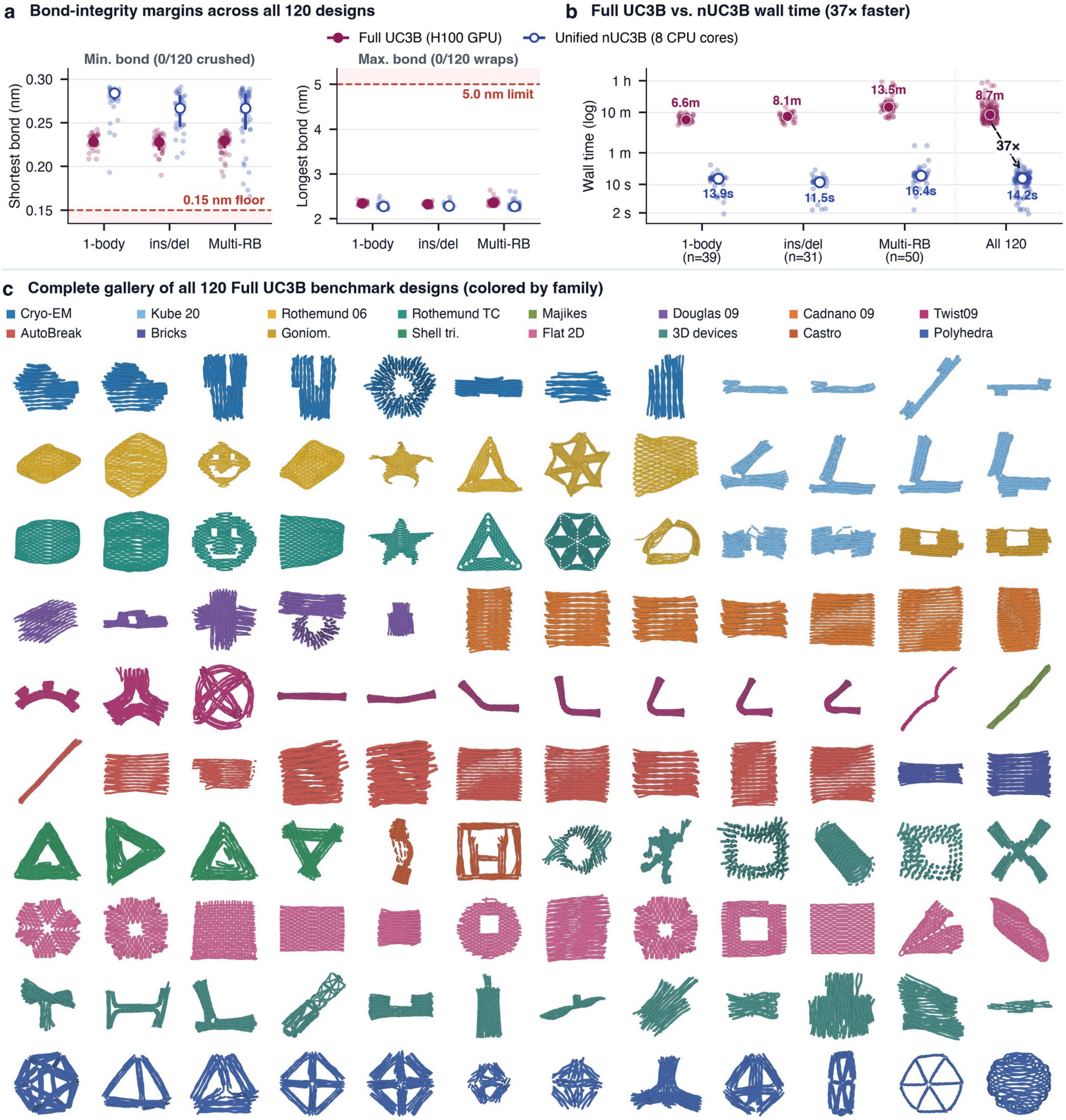


**Supplementary Figure 6 | Bond integrity, Full UC3B versus nUC3B runtimes, and complete 120-design Full UC3B gallery.** **a**, Shortest (Full UC3B: 0.189–0.242 nm, median 0.229 nm; nUC3B: 0.162–0.291 nm) and longest (Full UC3B: 2.25–2.64 nm; nUC3B: 2.21–2.62 nm) final bond per design by architectural class across all 120 curated designs (medians and interquartile ranges). All 120 designs completed above the 0.15 nm collapse floor and below the 5.0 nm stretch limit in both modes (Source Data). **b**, Direct wall-time comparison on a shared logarithmic scale between Full UC3B on one H100 GPU (medians 6.6 min unstrained, 8.1 min ins/del, 13.5 min multi-domain, 8.7 min overall, mean 11.3 min) and unified nUC3B solo on eight CPU threads (13.9 s, 11.5 s, 16.4 s, and 14.2 s overall; 37× speedup). **c**, Complete pose-locked gallery of all 120 Full UC3B folded designs colored by family (1-to-1 pose-locked companion to unified nUC3B in Supplementary Fig. 9c); Rothemund monolayers and the six-triangle hexagon (row 2) sit above their twist-corrected versions (row 3). Four structurally trapped designs (Douglas09_SlottedCross, row 4 col 3; Twist09_Beachball, row 5 col 3; Douglas09_icosa, row 10 col 1; Sphere_match, row 10 col 12) show Supplementary Note 1 rescued endpoints; panels **a** and **b** report fixed-protocol runs (Source Data).

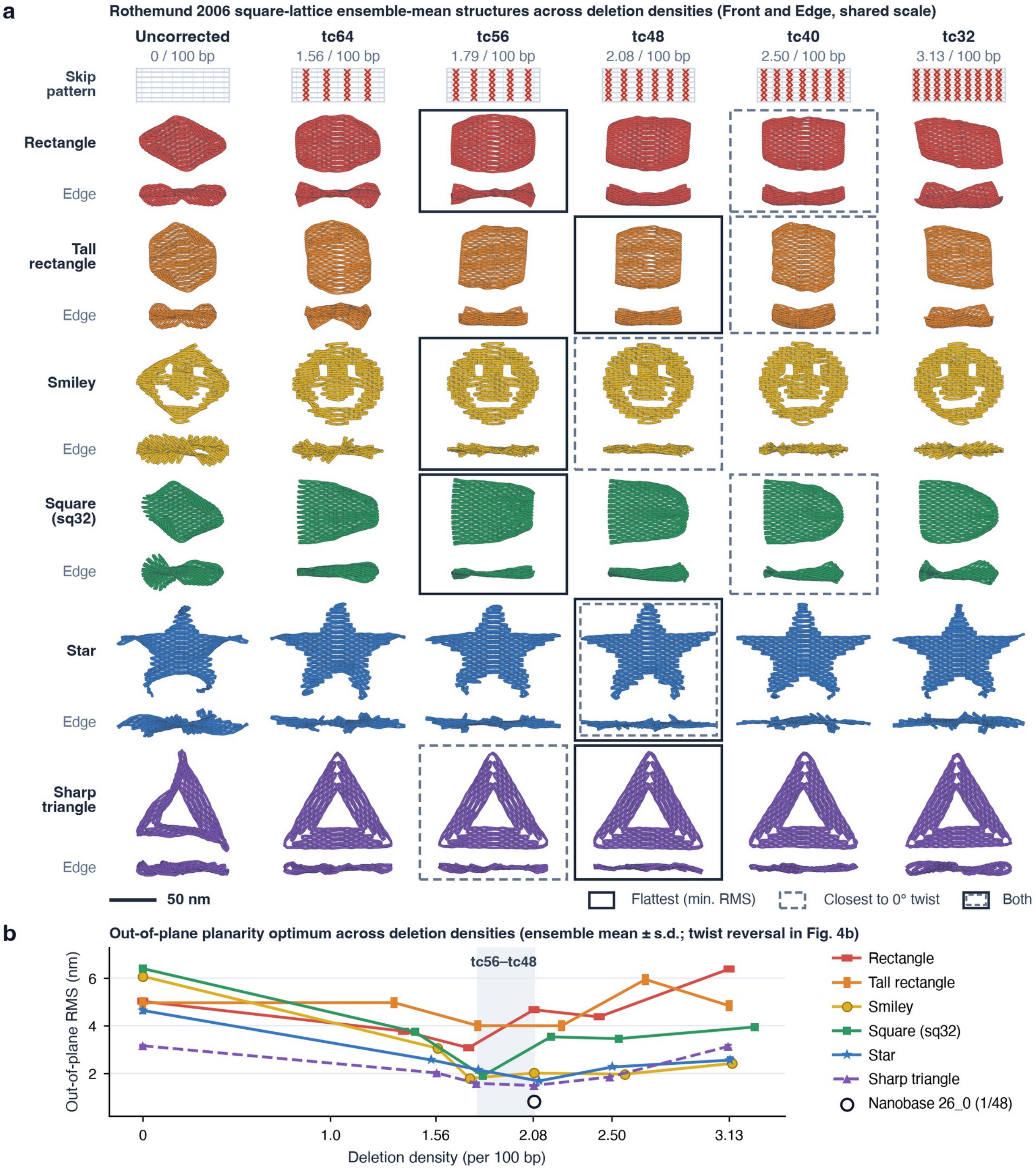



**Supplementary Figure 7 | Twist correction of Rothemund monolayers across deletion densities.** Six 32-bp-crossover shapes (sq32, 10.67 bp/turn)[1] were given uniform off-crossover single-base deletions every 64 to 32 bp (tc64–tc32); all 30 modified designs and 6 controls completed with zero collapsed bonds (Source Data). **a**, Aligned 101-frame mean structures (second half of the trajectory, chosen to average long-wavelength monolayer fluctuations) in front and edge views beneath a 288-bp deletion schematic (×); scale bar, 50 nm. Solid charcoal frames mark the flattest design (tc56 for Rectangle, Smiley, Square; tc48 for Tall rectangle, Star, Sharp triangle); dashed slate frames mark minimum absolute twist (global twist-reversal curves appear in Fig. 4b). **b**, Out-of-plane RMS flatness (101-frame mean; s.d. smaller than markers) reaches its minimum in the tc56–tc48 band (1.49–1.90 nm mean-structure RMS for Smiley, Square, Star, and Sharp triangle; 1.52–1.93 nm per-frame mean), while narrow rectangles retain a steady C-bow (3.07–4.00 nm); open circle, twist-neutral Nanobase 26_0. The six flattest variants enter the benchmark (Fig. 4d and Supplementary Fig. 6c).

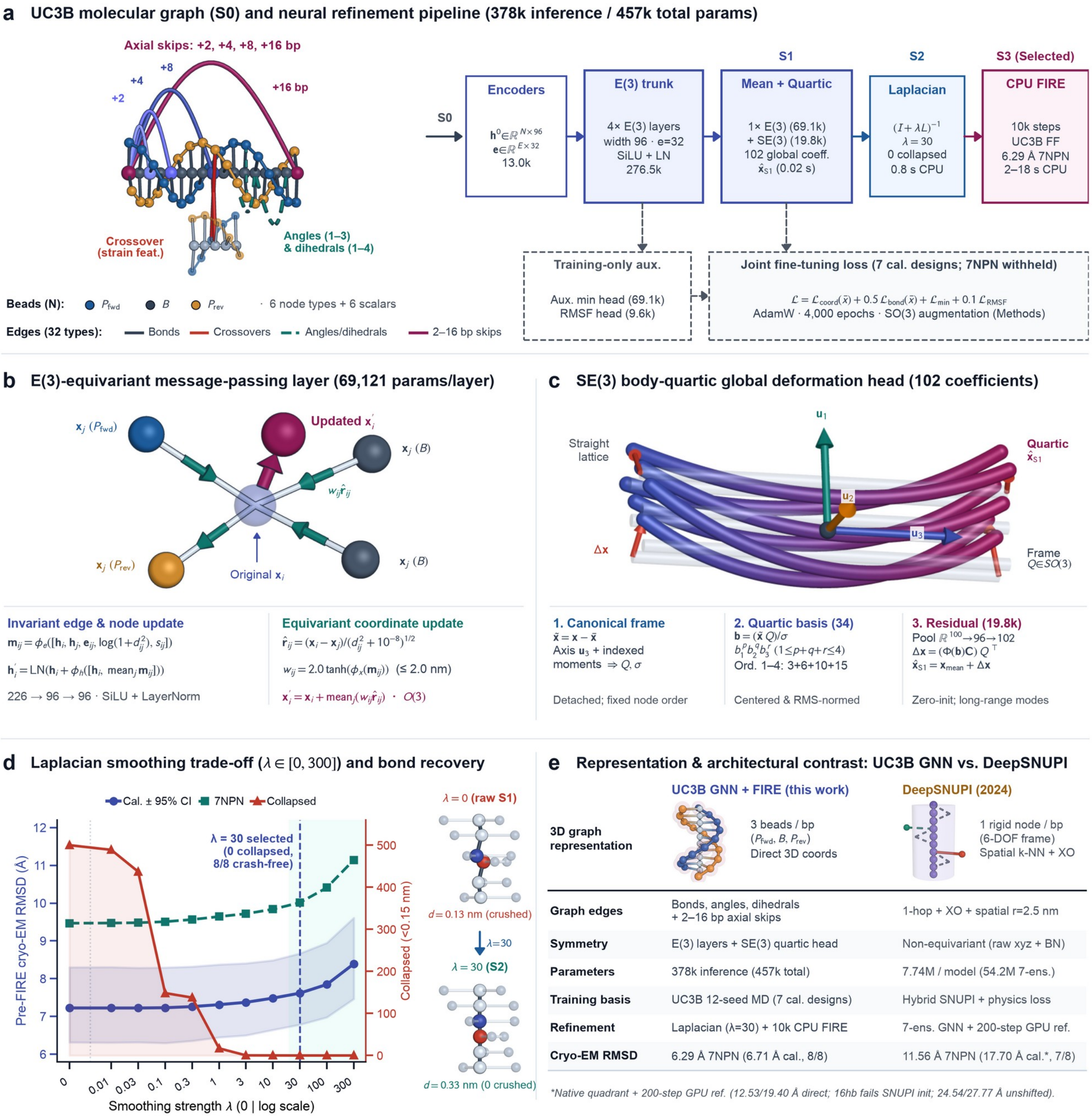



| | UC3B GNN + FIRE (this work) | DeepSNUPI (2024) |
| --- | --- | --- |
| **3D graph representation** | 3 beads / bp<br>($P_{\text{fwd}}$, $B$, $P_{\text{rev}}$)<br>Direct 3D coords | 1 rigid node / bp<br>(6-DOF frame)<br>Spatial k-NN + XO |
| **Graph edges** | Bonds, angles, dihedrals<br>+ 2–16 bp axial skips | 1-hop + XO + spatial r=2.5 nm |
| **Symmetry** | E(3) layers + SE(3) quartic head | Non-equivariant (raw xyz + BN) |
| **Parameters** | 378k inference (457k total) | 7.74M / model (54.2M 7-ens.) |
| **Training basis** | UC3B 12-seed MD (7 cal. designs) | Hybrid SNUPI + physics loss |
| **Refinement** | Laplacian (λ=30) + 10k CPU FIRE | 7-ens. GNN + 200-step GPU ref. |
| **Cryo-EM RMSD** | 6.29 Å 7NPN (6.71 Å cal., 8/8) | 11.56 Å 7NPN (17.70 Å cal.*, 7/8) |

*Native quadrant + 200-step GPU ref. (12.53/19.40 Å direct; 16hb fails SNUPI init; 24.54/27.77 Å unshifted).

**Supplementary Figure 8 | Neural-network architecture, smoothing trade-off, and DeepSNUPI contrast.** **a**, Pipeline mapping the UC3B three-bead graph (S0) through four E(3)-equivariant trunk layers, local mean and global deformation heads (S1; 378,347 inference / 457,069 total parameters including dashed training-only auxiliary heads), bond-graph Laplacian smoothing (S2), and 10,000-step eight-core CPU FIRE refinement (S3). 7NPN was withheld from pretraining, fine-tuning, and checkpoint selection. **b**, One E(3)-equivariant message-passing layer (69,121 parameters), updating node features and coordinates (capped at ≤2.0 nm per layer). **c**, SE(3)-equivariant global head adding a fourth-order polynomial deformation (34 normalized monomials, 102 coefficients) in a canonical body frame $Q \in \text{SO}(3)$. **d**, Pre-FIRE cryo-EM RMSD across smoothing strength $\lambda \in [0, 300]$ for seven calibration designs (mean ± 95% bootstrap CI) and withheld 7NPN (dashed), overlaid with collapsed bonds (<0.15 nm, red) and 3D bond-recovery close-ups. $\lambda = 30$ is the lowest tested value giving zero collapsed bonds across all seven calibration designs and crash-free runs on all eight (Source Data). **e**, 3D representation and architectural contrast with DeepSNUPI[2], evaluated on the eight cryo-EM designs in its native training quadrant after 200-step GPU self-refinement (footnote reports unrefined 7NPN / 6-design calibration means: 12.53 / 19.40 Å direct in the native quadrant and 24.54 / 27.77 Å unshifted at the origin; 16hb failed SNUPI initialization; Source Data).

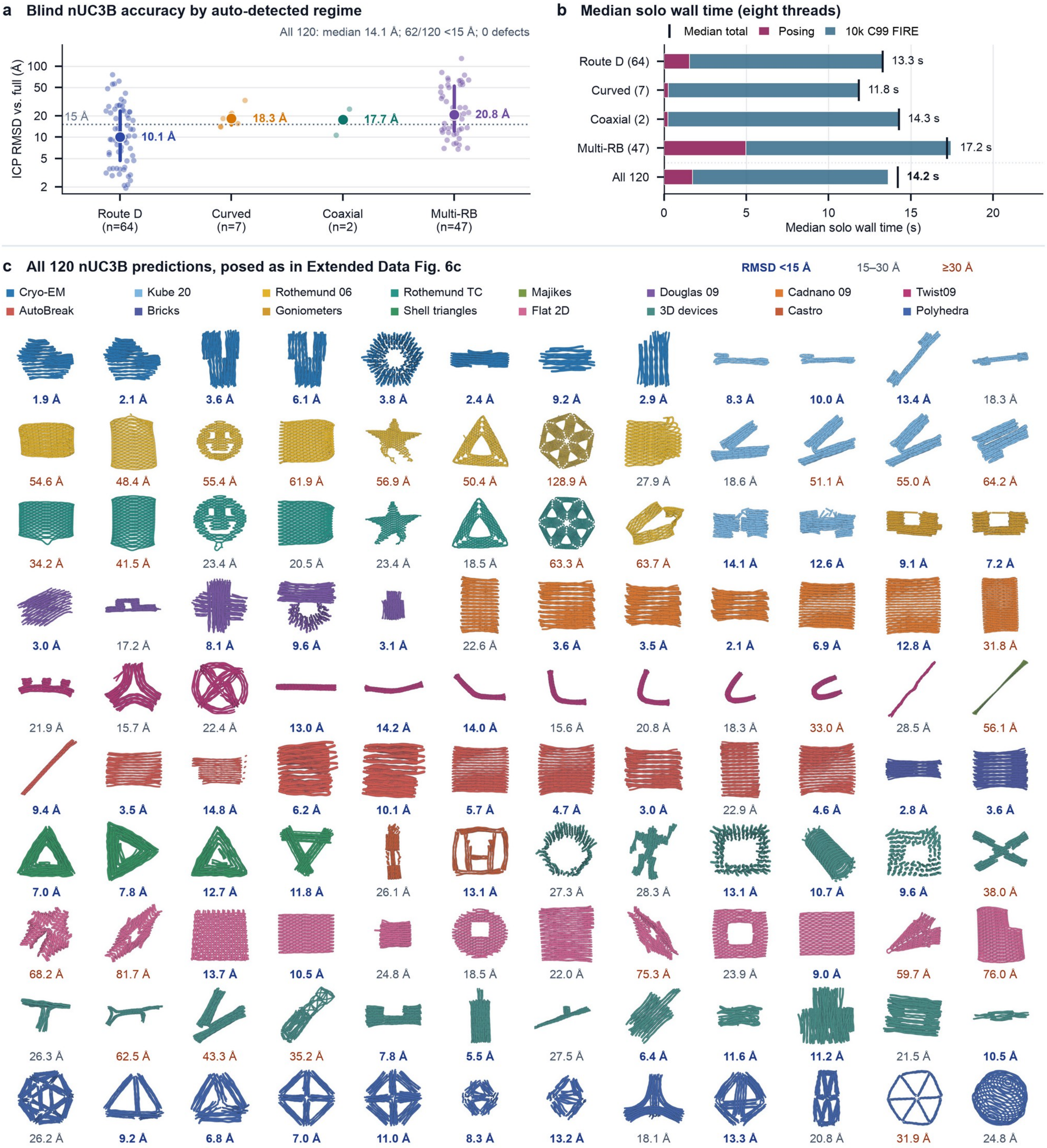


**Supplementary Figure 9 | Complete 120-design Unified nUC3B pose-locked gallery, regime accuracy, and solo wall-time breakdown.** **a**, Blind 28-start proper-SO(3) helix-axis ICP RMSD to full $2 \times 10^6$-step UC3B stratified by auto-detected structural regime (route_d, $n = 64$, 10.1 Å median; euler_bernoulli, $n = 7$, 18.3 Å; surface_of_revolution, $n = 2$, 17.7 Å; multi_rb, $n = 47$, 20.8 Å; all 120 designs 14.1 Å median, 62 of 120 under 15 Å, zero defects). **b**, Solo eight-thread wall-time breakdown into posing (median 1.7 s) and 10,000-step C99 CPU FIRE minimization (median 11.9 s; 14.2 s total median across all 120 designs; segments show component medians and vertical ticks show median totals). **c**, Complete 10 × 12 pose-locked gallery of all 120 unified nUC3B predictions in the exact grid order, family colors, and camera views of Full UC3B (Supplementary Fig. 6c), with per-design helix-axis ICP RMSD printed beneath each structure (blue <15 Å, slate 15–30 Å, rust >30 Å, highlighting uncorrected sq32 twisted monolayers in row 2 that require --mode physics for long-wavelength global twist relaxation; Source Data).

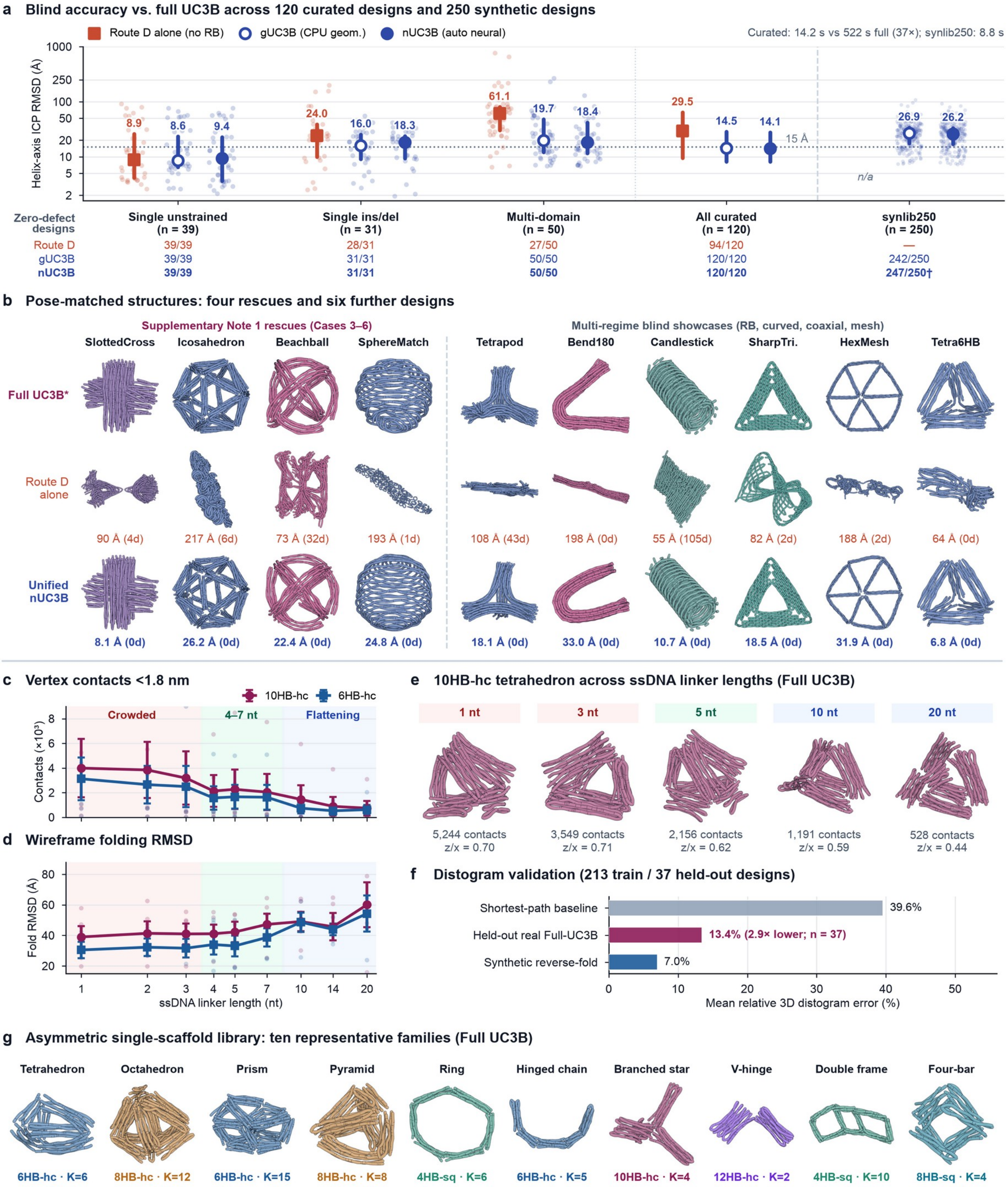


**Supplementary Figure 10 | Unified fast predictor (nUC3B / gUC3B) across 120 curated designs and the synlib250 synthetic library.** **a**, Blind helix-axis ICP RMSD to full UC3B across 120 curated designs and 250 synlib250 designs (median, IQR, and zero-defect counts below; nUC3B completes 120 of 120 curated at 14.1 Å in 14.2 s and 247 of 250 synlib250 at 26.2 Å in 8.8 s, including 198 of 199 for $L_{ss} \geq 4$ nt, †). **b**, Pose-matched structures comparing full UC3B (*, Supplementary Note 1 rescued references for Cases 3–6), Route D alone, and unified nUC3B across four rescues and six further designs (d, bond defects).* ***c,d**, Balanced 90-design linker sweep (*n* = 5 motifs per point, mean ± s.e.m.): vertex contacts <1.8 nm (**c**) and wireframe folding RMSD (**d**) across crowding (1–3 nt), 4–7 nt optimum, and flattening (10–20 nt). **e**, 10HB-hc tetrahedron equilibria across $L_{ss}$ = 1–20 nt with contact counts and $z/x$ aspect ratio. **f**, Held-out real-physics 3D distogram error for RBPoser-Phys (213 train / 37 validation designs). **g**, Representative asymmetric library equilibria across 11 families and six cross-sections ($K$, rigid bodies; 250 of 250 zero-defect; Source Data).

### Supplementary Note 1 | Troubleshooting difficult designs

Every design in the 120-design curated benchmark (HOOMD-blue 7.2.2, Supplementary Fig. 6) completes under the fixed release protocol with finite coordinates, zero final periodic-image wraps, and zero collapsed bonds < 0.15 nm (shortest bonds 0.189–0.242 nm). Within that benchmark, two elongated designs pass via automatic principal-inertia retry (nanobase 277_0, 52_0), six designs enter as link-free source derivatives (HT3P and five honeycomb blocks), and four designs (Douglas09_SlottedCross, Douglas09_icosa, Twist09_Beachball, and Sphere_match) pass all numerical bond checks under the final release build while settling into wrong three-dimensional shapes under the default full protocol.

This note pairs each failure mode with its first observable symptom (**Supplementary Note Fig. 1**), visual evidence (**Supplementary Note Figs. 2–10**), executable intervention, and residual limitations, followed by a general reproducibility checklist. None of these adaptations alters the final force field or silently edits a source topology, and single-seed rescues establish feasibility only until multi-seed variance is quantified.

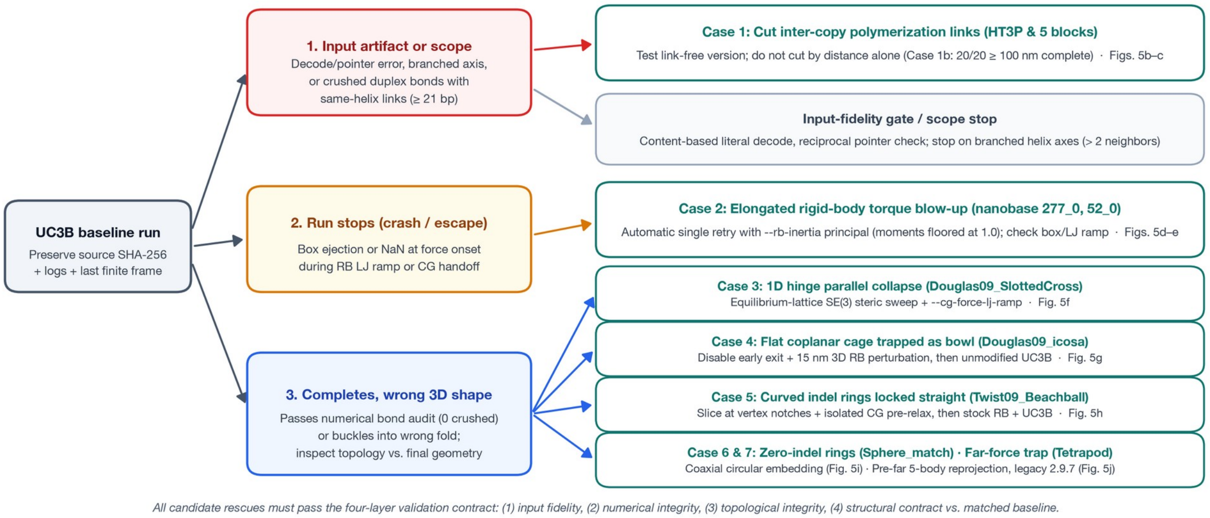


**Supplementary Note Fig. 1 | Symptom-first troubleshooting triage for UC3B simulations.** Practitioners branch from the first observable symptom (input artifact/scope stop, numerical crash during rigid-body compaction, or numerical completion with the wrong 3D shape) to the matching worked case and validation checks.

#### Failure-mode index

| Symptom group | Case | Observable symptom | Intervention and outcome | Figure |
|---|---|---|---|---|
| Input artifact | 1. HT3P & 5 blocks | Collapsed duplex bonds away from indels with same-helix links (≥ 21 bp) | Cut inter-copy links in a new versioned input file; 0 collapsed bonds (HT3P + 5/5 blocks) | Supplementary Note Fig. 2 |
| Counterexample | 1b. Long flat jumps | Flat connections span 100–1,620 nm | Inspect connector role; do not cut by length (20/20 ≥ 100 nm complete with 0 collapsed) | Supplementary Note Fig. 3 |
| Run stops | 2. nanobase 277_0, 52_0 | Elongated rigid body ejects during RB LJ ramp under unit inertia | Automatic single retry with --rb-inertia principal (moments floored at 1.0); 0 collapsed | Supplementary Note Figs. 4–5 |
| Wrong 3D shape | 3. Douglas09_SlottedCross | Passes bond audit (0 collapsed), but two 42hb blocks collapse parallel (5.9°) | Equilibrium-lattice SE(3) steric sweep (95°) + --cg-force-lj-ramp; interlocked + (89.0°) | Supplementary Note Fig. 6 |

| Symptom group | Case | Observable symptom | Intervention and outcome | Figure |
| --- | --- | --- | --- | --- |
| Wrong 3D shape | 4. Douglas09_icosa | Coplanar 30-body cage stalls as a flattened bowl (z/x = 0.50, 0 collapsed) | Disable early exit + 15 nm 3D RB perturbation → stock UC3B; isotropic shell ($r = 43.3 \pm 2.7$ nm) | Supplementary Note Fig. 7 |
| Wrong 3D shape | 5. Twist09_Beachball | Flat RB locks three indel-curved rings straight; folds crumpled | Slice at 4 notches/ring (15 arcs) + isolated CG pre-relax → stock RB + UC3B; orthogonal rings (3/6 vertices inverted) | Supplementary Note Fig. 8 |
| Wrong 3D shape | 6. Sphere_match | 22 straight zero-indel RB rods buckle into a ball (axis ratio 0.63) | Coaxial circular embedding ($R = L/2\pi$) → stock UC3B; spherical shell (axis ratio 0.92, 0 collapsed) | Supplementary Note Fig. 9 |
| Wrong 3D shape | 7. Six-strut tetrapod | Strut 2 (vh 8–15) bends 92.4° ± 20.0° after far-force onset (legacy 2.9.7) | Pre-far checkpoint + 5-body RB reprojection → unchanged final model (4.9° ± 2.1°, $n = 3$) | Supplementary Note Fig. 10 |

##### Case 1: Inter-copy polymerization staple links (HT3P and five honeycomb blocks)

HT3P (8,038 scaffold bp, 74 honeycomb helices, 260 insertions, 234 deletions) contains 36 same-helix staple links spanning opposite ends (idx 16 ↔ 162 and 12 ↔ 158, 49.6 nm flat). Under the default HOOMD-blue 7.2.2 protocol (seed 42), those 36 links pull paired helix ends to 0.35–0.98 nm, squashing the tile shut with 99 crushed duplex bonds $< 0.15$ nm (min 0.013 nm; **Supplementary Note Fig. 2**, panel **a**); longer or split ramps and relaxed starts all retained 75–118 crushed bonds. Five honeycomb blocks (5_stackedcross, iii_8x8–vi_3x20) showed the same signature (60–74 links at 42.5 nm flat), either crashing or leaving $> 500$ crushed bonds. Cutting the inter-copy links in a versioned derivative file (ht3p.v2_noconn) with unchanged simulator and force field lets HT3P relax into its open three-face curved tile with 0/47,839 crushed bonds across all 201 saved Phase 2 frames (min 0.196 nm, cut spans 35.4–58.0 nm; **Supplementary Note Fig. 2**, panels **b–c**), and resolves all five blocks (5/5 pass in 282–440 s). At startup, origamisim.py prints an advisory list of same-helix links spanning $\geq 21$ positions.

Jump distance alone does not identify this artifact (**Supplementary Note Fig. 3**). Across the validation plate, all 20 designs with flat jumps $\geq 100$ nm (up to 1,620.1 nm in Rothemund06_ThirdSquare) complete with 0 crushed bonds (18/20 under stock initialization; Twist09_Beachball at 142.5 nm and Sphere_match at 138.0 nm need ring initialization, Cases 5–6), whereas the six polymerization-link cases fail at 42.5–49.6 nm. Outside the plate, a super-loose triangle with six 285.3 nm seam closures completed 201 finite frames in HOOMD-blue 7.1.0 when initial expansion was staged (numerical completion only). Always verify connector role (seam closure, tether, inter-domain link, or inter-copy link) before editing an input.

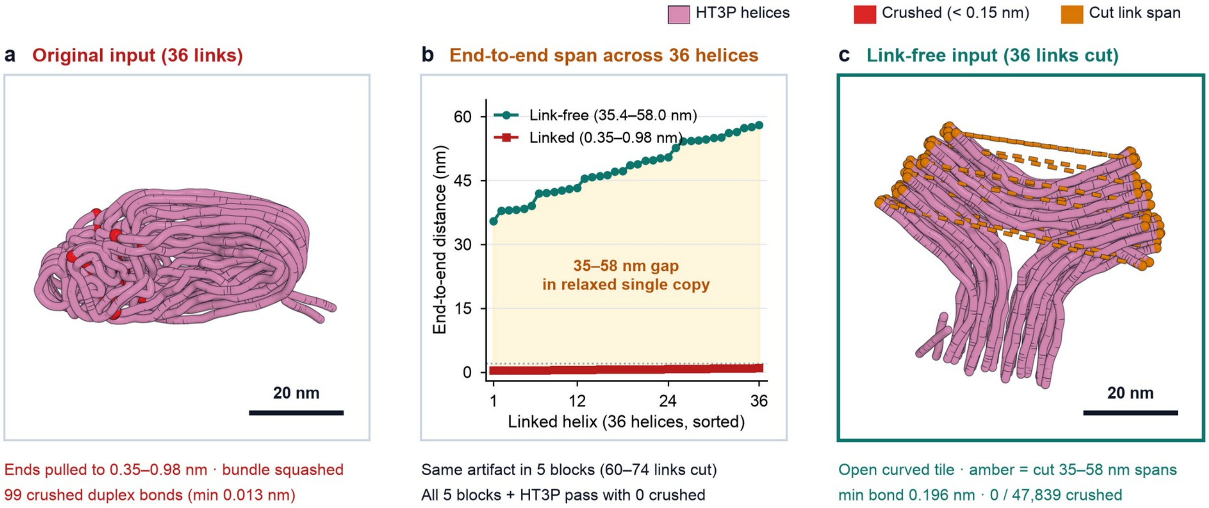


**Supplementary Note Fig. 2 | Removing inter-copy polymerization staple links in HT3P and five honeycomb blocks. a**, Original HT3P (36 same-helix links) collapses with 99 crushed bonds < 0.15 nm (red; scale bar, 20 nm). **b**, End-to-end spans across all 36 linked helices comparing linked (0.35–0.98 nm, red) against relaxed link-free (35.4–58.0 nm, teal). **c**, Link-free HT3P relaxing into its open curved tile (0/47,839 crushed; amber dashed chords mark cut spans).

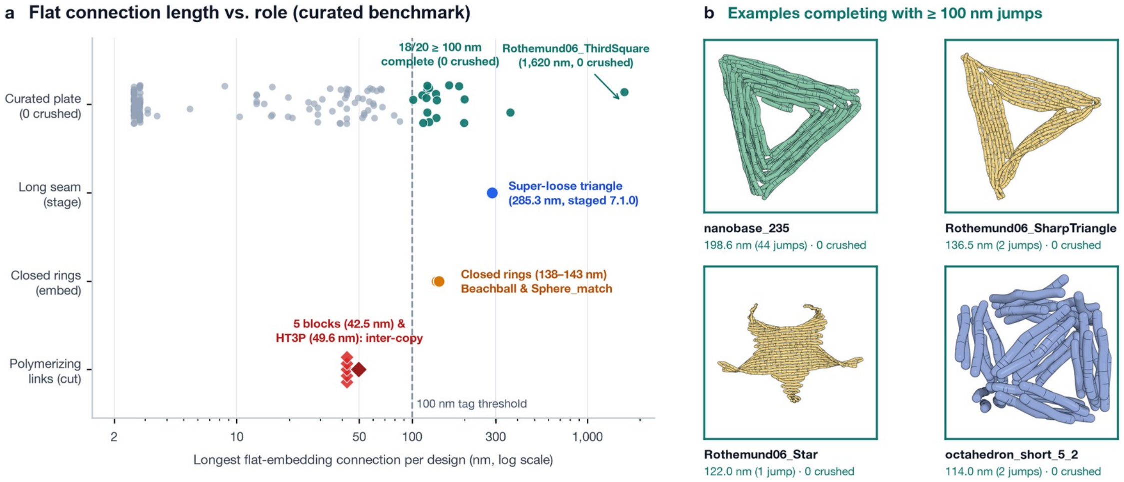


**Supplementary Note Fig. 3 | Flat-embedding connection length versus connector role. a**, Longest flat-embedding connection per design (log scale) across the validation plate (green, 18/20 ≥ 100 nm completing with 0 crushed bonds), the staged 285.3 nm super-loose triangle (blue), closed-ring designs (138–143 nm, amber), and the six polymerization-link designs failing at 42.5–49.6 nm (red diamonds). **b**, Four representative ≥ 100 nm designs completing cleanly.

##### Case 2: Rigid-body rotational blow-up on elongated domains (nanobase 277_0, 52_0)

Under default unit rotational inertia ($I = [1, 1, 1]$), distal tip contacts generate angular accelerations scaling as $R^2 / I$ and eject elongated bodies during the rigid-body LJ ramp: nanobase 277_0 (four 5,331-bead arms, $R_{max}$ = 32.4 nm, $I_{max}$ = 281.7) fails at RB step 82,000 (LJ $\varepsilon = 1.0$, $dt = 10^{-4}$; **Supplementary Note Fig. 4**), and nanobase 52_0 (14,894-bead shaft, $R_{max}$ = 74.0 nm, $I_{max}$ = 1,675.5) fails at step 56,000 (LJ $\varepsilon = 0.4$, $dt = 10^{-5}$, 22 overlaps < 0.7 nm; **Supplementary Note Fig. 5**). Because making geometric inertia global slows multi-body cages enough to trip the 1 nm stopping rule prematurely, unit inertia remains the default first attempt and origamisim.py automatically retries once with --rb-inertia principal (moments floored at 1.0) upon RB failure. Both designs then complete cleanly (277_0: 0/41,638 crushed, min 0.218 nm, 731 s; 52_0: 0/45,249 crushed, min 0.209 nm, 1,043 s).

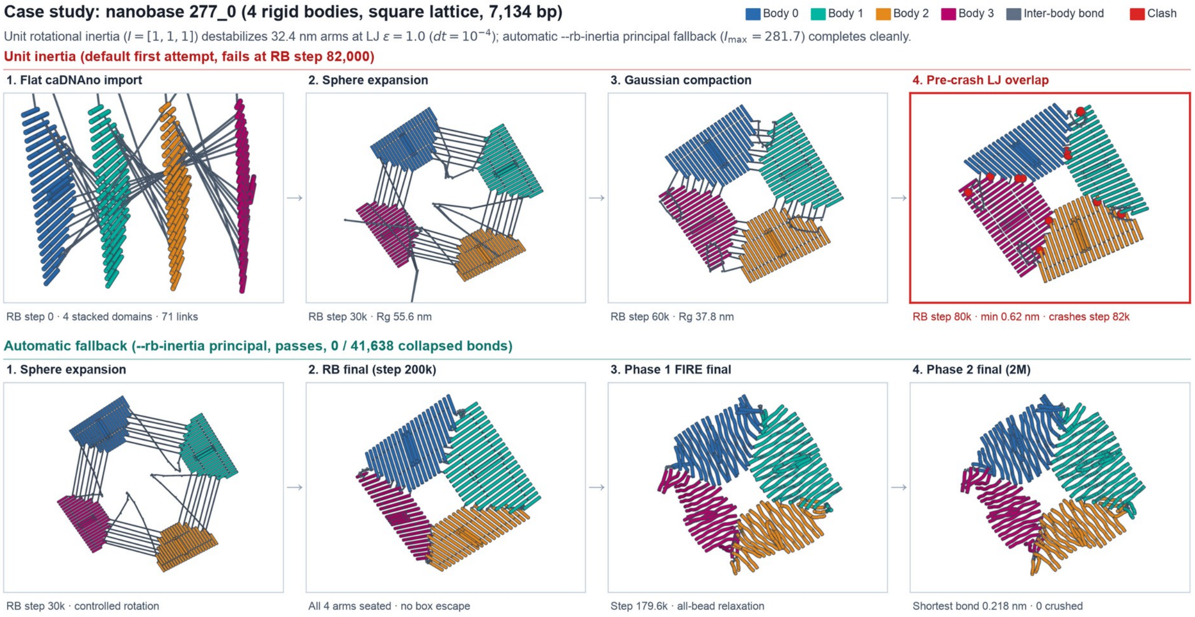


**Supplementary Note Fig. 4 | Rigid-body progression on nanobase 277_0 under unit inertia and automatic principal-inertia fallback.** Top: unit inertia causes tip overlaps at step 80,000 (red) and ejects at 82,000. Bottom: automatic --rb-inertia principal retry (I_max = 281.7) completes Phase 2 with 0/41,638 crushed bonds (HOOMD-blue 7.2.2, seed 42).

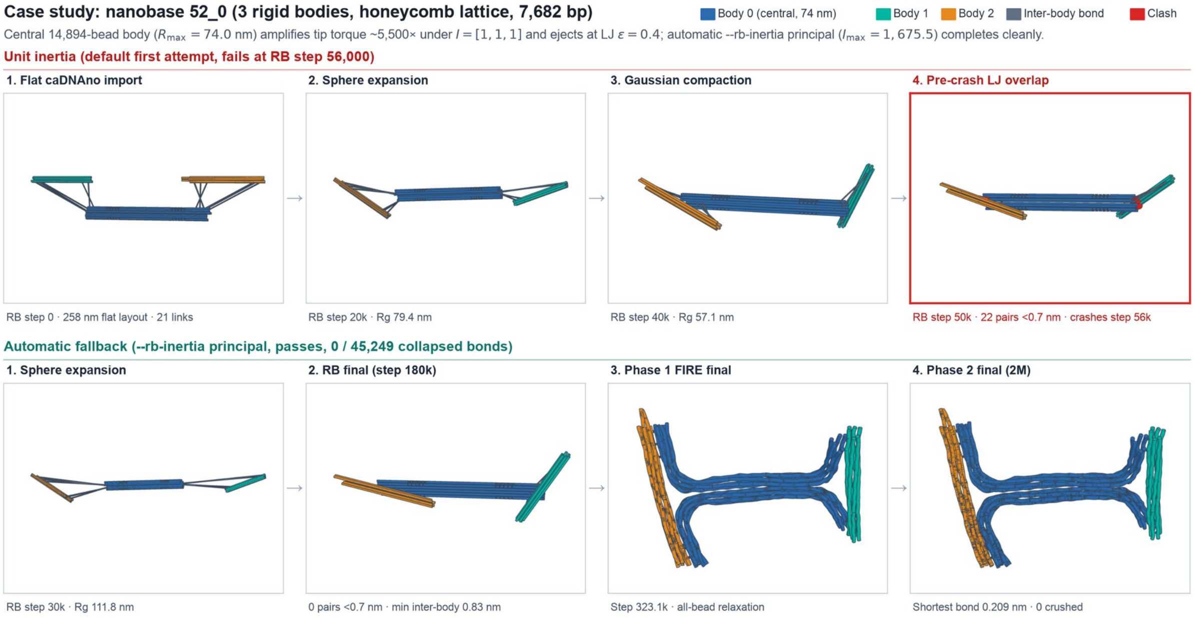


**Supplementary Note Fig. 5 | Rigid-body progression on nanobase 52_0 under unit inertia and automatic principal-inertia fallback.** Top: the 74.0 nm central shaft fails at step 56,000 under unit inertia. Bottom: automatic --rb-inertia principal retry (I_max = 1,675.5) maintains ≥ 0.83 nm clearance and finishes Phase 2 with 0/45,249 crushed bonds (HOOMD-blue 7.2.2, seed 42).

##### Case 3: Silent parallel collapse on a collinear 1D hinge (Douglas09_SlottedCross)

Douglas09_SlottedCross (8,634 scaffold bp, 84 honeycomb helices, 25,902 beads, 51,548 bonds) joins a notched block (vh 0–41) and a tunneled block (vh 42–83) by four collinear scaffold bonds (col 15, idx 71–72), leaving hinge rotation unconstrained. Under the fixed-protocol baseline (seed 42), the blocks collapse parallel (5.94°

crossing, 12.99 nm COM offset, 0 crushed; **Supplementary Note Fig. 6**, panel **a**). Aligning the anchor centroids and collinear hinge axes at equilibrium honeycomb spacing (1.0× lattice, avoiding the 364 wall overlaps on the 34%-expanded RB lattice) and sweeping $\theta \in [0°, 360°)$ in 5° steps (7.6 s, no target angle) identifies two symmetric perpendicular minima (130 contacts < 2.0 nm at 95°, min_d = 0.581 nm; 143 at 270°) versus ~3,700 parallel clashes (**Supplementary Note Fig. 6**, panel **b**). Running unmodified origamisim.py -rb skip --cg-init-coords --cg-force-lj-ramp (needed because the 46.3 nm crossed extent sits below the 50.0 nm auto-ramp threshold) finishes with 0/51,548 crushed bonds (min 0.235 nm), an 89.03° interlocked + crossing, and a 0.95 nm COM offset (**Supplementary Note Fig. 6**, panel **c**; single seed).

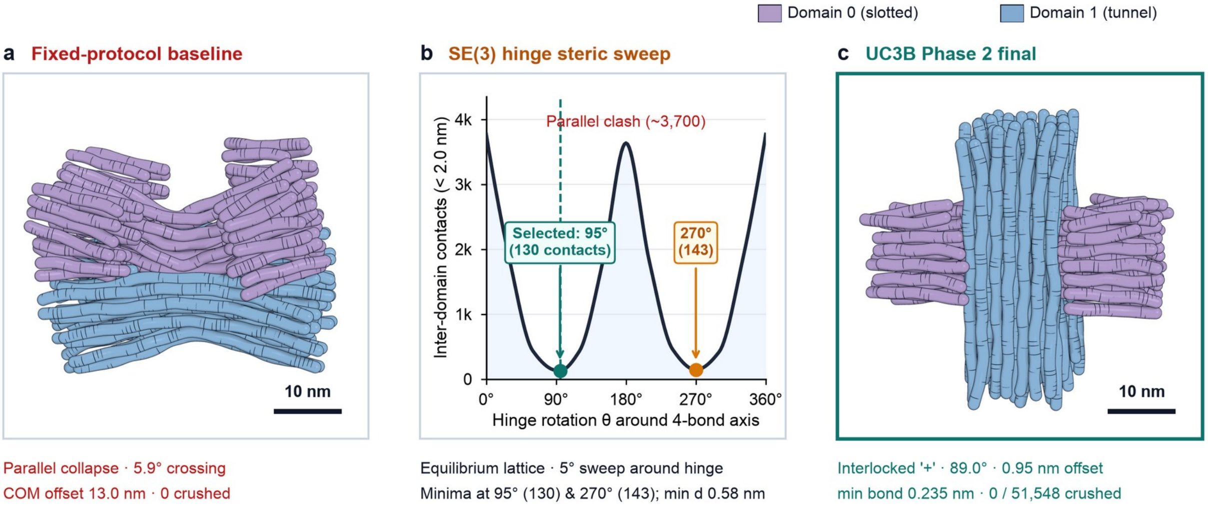


**Supplementary Note Fig. 6 | Anchor-frame SE(3) steric-clearance rescue of Douglas09_SlottedCross. a**, Fixed-protocol baseline collapsing parallel (5.9°, 13.0 nm offset; scale bar, 10 nm). **b**, 5° steric sweep around the 4-bond axis showing perpendicular minima at 95° (130 contacts) and 270° (143). **c**, Unmodified UC3B Phase 2 endpoint (--cg-force-lj-ramp, seed 42; 89.0°, 0.95 nm offset, 0 crushed).

##### Case 4: Planar-collapse symmetry trap (Douglas09_icosa)

Douglas09_icosa (24,300 scaffold bp, 180 honeycomb helices, 73,512 beads, 30 struts) places all rigid-body centroids near $z = 0$ at import. Coplanar radial compaction trips the per_bond_r0 early-exit shortcut as a flattened bowl ($z/x = 0.50$, 0 crushed; **Supplementary Note Fig. 7**, top). Disabling that convergence shortcut and adding a 15 nm 3D centroid perturbation before unmodified $2 \times 10^6$-step UC3B recovers an isotropic hollow shell (std = [25.3, 25.2, 24.6] nm, radius 43.3 ± 2.7 nm, 0 crushed, 0 wraps; **Supplementary Note Fig. 7**, bottom; single seed).

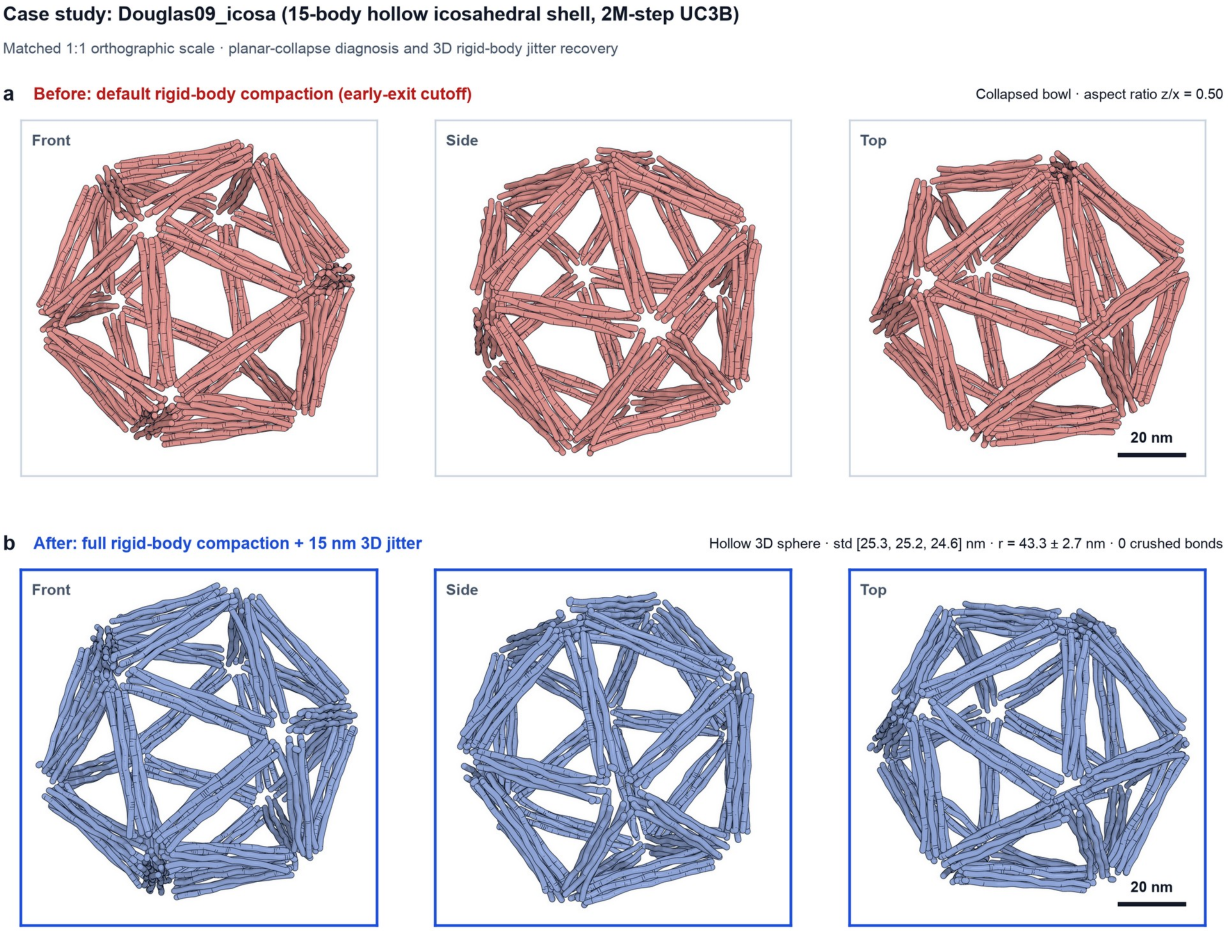


**Supplementary Note Fig. 7 | Planar-collapse diagnosis and 3D shell recovery of Douglas09_icosa.** Matched 1:1 Front, Side, and Top views comparing default coplanar compaction (top, red; flattened bowl z/x = 0.50) against early-exit-disabled compaction plus 15 nm 3D RB perturbation and full $2 \times 10^6$-step UC3B (bottom, blue; hollow shell r = 43.3 ± 2.7 nm, 0 crushed).

#### Case 5: Curved multi-helix rings locked straight (Twist09_Beachball)

Twist09_Beachball (6,936 scaffold bp, three 420-bp 6HB rings with 168 insertions and 180 deletions, 20,772 beads, 41,130 bonds, 142.5 nm seam closures) groups into three straight 140-nm rods (n_bodies = 3) under default RB clustering, freezing indel curvature straight and crumpling the assembly (**Supplementary Note Fig. 8**, panel **a**). In the final release benchmark build (664c5ed), the default fixed protocol completes with 0 collapsed bonds (min 0.203 nm, 889 s) while remaining crumpled; the rescue comparison below used the pre-release development build (22b3e23c, seed 42), where the crumpled baseline retained one collapsed bond (0.134 nm), and tested three target-free interventions feeding into unmodified origamisim.py -rb skip --cg-init-coords:

| Intervention | RB bodies | Pre-relax / RB / UC3B | Collapsed (< 0.15 nm) | Min / max bond (nm) | Ring radii (nm) | Max $\lvert n_i \cdot n_j \rvert$ | $R_g$ / thickness | Outcome |
|---|---|---|---|---|---|---|---|---|
| Pre-release baseline (22b3e23c)* | 3 straight | n/a / 862 s | 1 | 0.134 / 2.509 | 12.82, 13.00, 12.26 | 0.970 | 16.13 nm / 0.555 | Crumpled |
| 1. Slice at 4 notches (principal) | 15 straight | 0 / 321 s / 1,631 s | 3 | 0.090 / 2.430 | 20.18, 16.91, 18.59 | 0.834 | 20.26 nm / 0.581 | Pinched, oblique |
| 2. Pre-relax 3 closed rings | 3 closed | 1,195 / 422 / 1,491 s | 2 | 0.092 / 2.446 | 17.36, 19.76, 18.14 | 0.848 | 19.91 nm / 0.517 | Rings separated |

| Intervention | RB bodies | Pre-relax / RB / UC3B | Collapsed (< 0.15 nm) | Min / max bond (nm) | Ring radii (nm) | Max $\lvert n_i \cdot n_j \rvert$ | $R_g$ / thickness | Outcome |
|---|---|---|---|---|---|---|---|---|
| **3. Slice 15 + CG pre-relax** | **15 curved** | **164 / 340 / 1,397 s** | **0** | **0.200 / 2.328** | **21.58, 21.41, 20.72** | **0.118** | **21.68 nm / 0.836** | **Orthogonal rings; 3/6 vertices inverted** |

*In the final release build (664c5ed, 120-design benchmark), the default fixed protocol completes Twist09_Beachball with 0 collapsed bonds (min 0.203 nm, max 2.554 nm, 889 s) in the same crumpled geometry. Slicing each ring at its four missing-helix notch midpoints (idx 55, 160, 265, 370 → 9 quarter-arcs + 6 seam-split half-arcs) and pre-relaxing the 15 isolated arcs with far potentials off (164 s) curls each quarter-arc to ~90° before --rb-inertia principal compaction and stock UC3B, recovering mutually orthogonal circular rings (CV = 0.086–0.141, planarity 0.123–0.141, 0/41,130 collapsed). **Limitation:** three of six vertices retain inverted half-lap radial ordering (2.2–2.6 nm), leaving a 4.4–5.2 nm inter-ring COM offset (single seed).

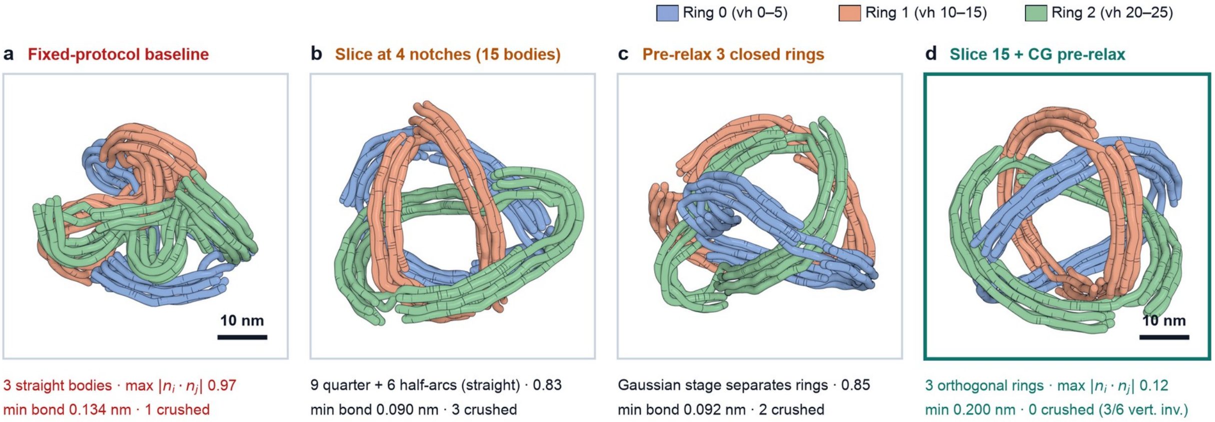


**Supplementary Note Fig. 8 | Rescue comparison for Twist09_Beachball (HOOMD-blue 7.2.2, seed 42).** **a**, Pre-release fixed-protocol baseline (max $|n_i \cdot n_j| = 0.97$, 1 collapsed; final release build finishes crumpled with 0 collapsed). **b**, Slicing at 4 notches alone (3 collapsed). **c**, Pre-relaxing 3 closed rings alone (Gaussian stage separates rings, 2 collapsed). **d**, 15-arc slicing plus isolated CG pre-relaxation into stock RB and UC3B (orthogonal rings, max $|n_i \cdot n_j| = 0.12$, 0 collapsed; 3/6 vertices inverted; scale bars, 10 nm).

##### Case 6: Zero-indel latitude rings (Sphere_match)

Sphere_match (6,626 scaffold bp, 24 square-lattice latitude rings of 54–407 bp, 0 indels, 19,890 beads, 39,101 bonds, 339 crossovers, 138.0 nm closures) forms 22 straight rods under default RB and buckles into a collapsed ball under the default fixed protocol (in the final release build 664c5ed, 0 collapsed bonds, min 0.208 nm, 1,274 s; in the pre-release development build 22b3e23c used for the rescue study below, PCA axis ratio 0.626, shell 15.62 ± 4.37 nm, CV = 0.280, 1 collapsed bond; **Supplementary Note Fig. 9**, panel **a**). Embedding each closed helix as a circle ($R_h = L_h / 2\pi$) preserving local B-DNA frames, ordering rings by crossover adjacency, stacking coaxially at meridian spacing $d = \max(2.60 \text{ nm}, 1.03 \max |\Delta R|) = 2.843$ nm ($D = 44.05$ nm, $H = 45.18$ nm), and jointly fitting 47 per-ring azimuth and roll phases against the 339 crossovers (**Supplementary Note Fig. 9**, panel **b**) followed by unmodified UC3B recovers a smooth hollow sphere (axis ratio 0.92, shell 19.9 ± 1.5 nm, CV = 7.8%, 0/39,101 collapsed; **Supplementary Note Fig. 9**, panel **c**; single seed).

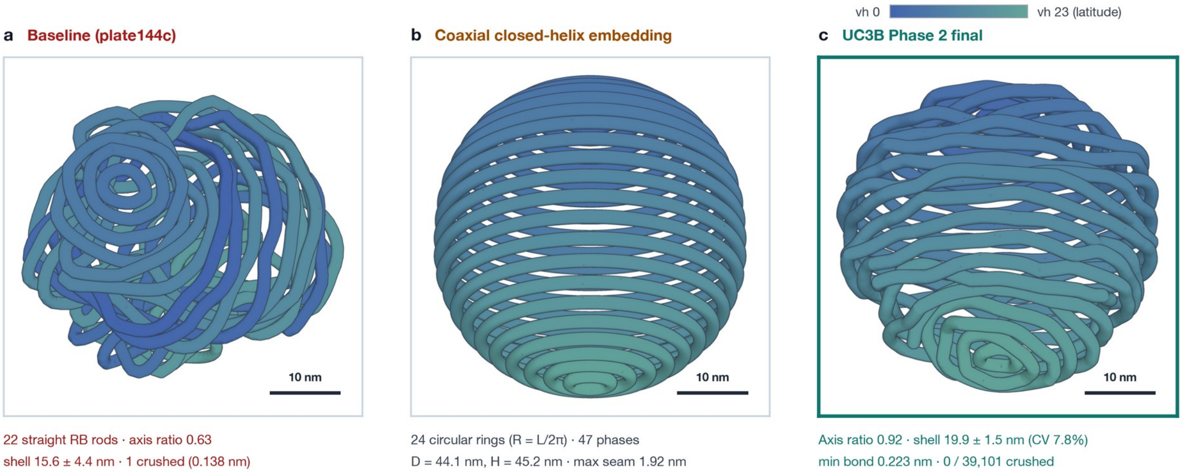


**Supplementary Note Fig. 9 | Coaxial closed-helix embedding rescue of Sphere_match (HOOMD-blue 7.2.2, seed 42).** **a**, Pre-release fixed-protocol baseline (axis ratio 0.63, shell 15.6 ± 4.4 nm, 1 collapsed; final release build finishes buckled with 0 collapsed). **b**, Coaxial circular embedding (24 rings, 47 fitted azimuth/roll phases). **c**, Unmodified UC3B Phase 2 endpoint (axis ratio 0.92, shell 19.9 ± 1.5 nm, CV = 7.8%, 0 collapsed). Scale bars, 10 nm.

#### Case 7: Mid-trajectory strut reversal at far-force onset (Six-strut tetrapod, legacy HOOMD-blue 2.9.7)

In legacy HOOMD-blue 2.9.7 development runs of the six-strut tetrapod[3] (9,276 scaffold bp, 48 honeycomb helices; the locked HOOMD-blue 7.2.2 benchmark finishes with 0 crushed bonds, min 0.194 nm), the default four-body protocol folded five struts while strut 2 (vh 8–15) bent backward 92.4 ± 20.0° within ~13,000 steps of far-force onset (seeds 42, 46, 50; **Supplementary Note Fig. 10**). Checkpointing immediately before far-force activation, reloading by stable Cadnano bead identity, isolating vh 8–15 as a fifth rigid body (keeping all crossovers intact), running ordinary RB compaction, and resuming unchanged six-stage far-force activation resolved the reversal across all three paired seeds while a four-body replay negative control remained trapped (147.8°, seed 46):

| Structural observable | Stock (4-body) | Reprojected (5-body) | Paired change | 95% $t$ interval |
| --- | --- | --- | --- | --- |
| Terminal reversal angle | 92.4 ± 20.0° | 4.9 ± 2.1° | −87.6 ± 21.8° | [−141.7, −33.5]° |
| Signed terminal progress | −0.10 ± 1.61 nm | +5.31 ± 0.02 nm | +5.41 ± 1.63 nm | [+1.36, +9.45] nm |
| Lateral tip deflection | 8.48 ± 0.54 nm | 0.77 ± 0.41 nm | −7.72 ± 0.15 nm | [−8.08, −7.35] nm |
| Affected-arm RMS spread | 7.84 ± 0.55 nm | 5.69 ± 0.12 nm | −2.15 ± 0.62 nm | [−3.69, −0.62] nm |
| Affected-arm distance SD | 2.61 ± 0.24 nm | 0.60 ± 0.36 nm | −2.01 ± 0.51 nm | [−3.28, −0.74] nm |
| Triangle-angle RMS from 60° | 24.7 ± 1.2° | 5.9 ± 3.0° | −18.8 ± 2.4° | [−24.9, −12.8]° |

Fixed-phase pre-far reprojection also reduced mean and maximum absolute Gauss linking across open helix-segment pairs (0.124 → 0.033, paired −0.091 ± 0.008; max Δ = −2.70 ± 0.09). **Residual limitation:** the rescued arm retains a reproducible +0.46 ± 0.08 nm over-opening relative to the other three arms.

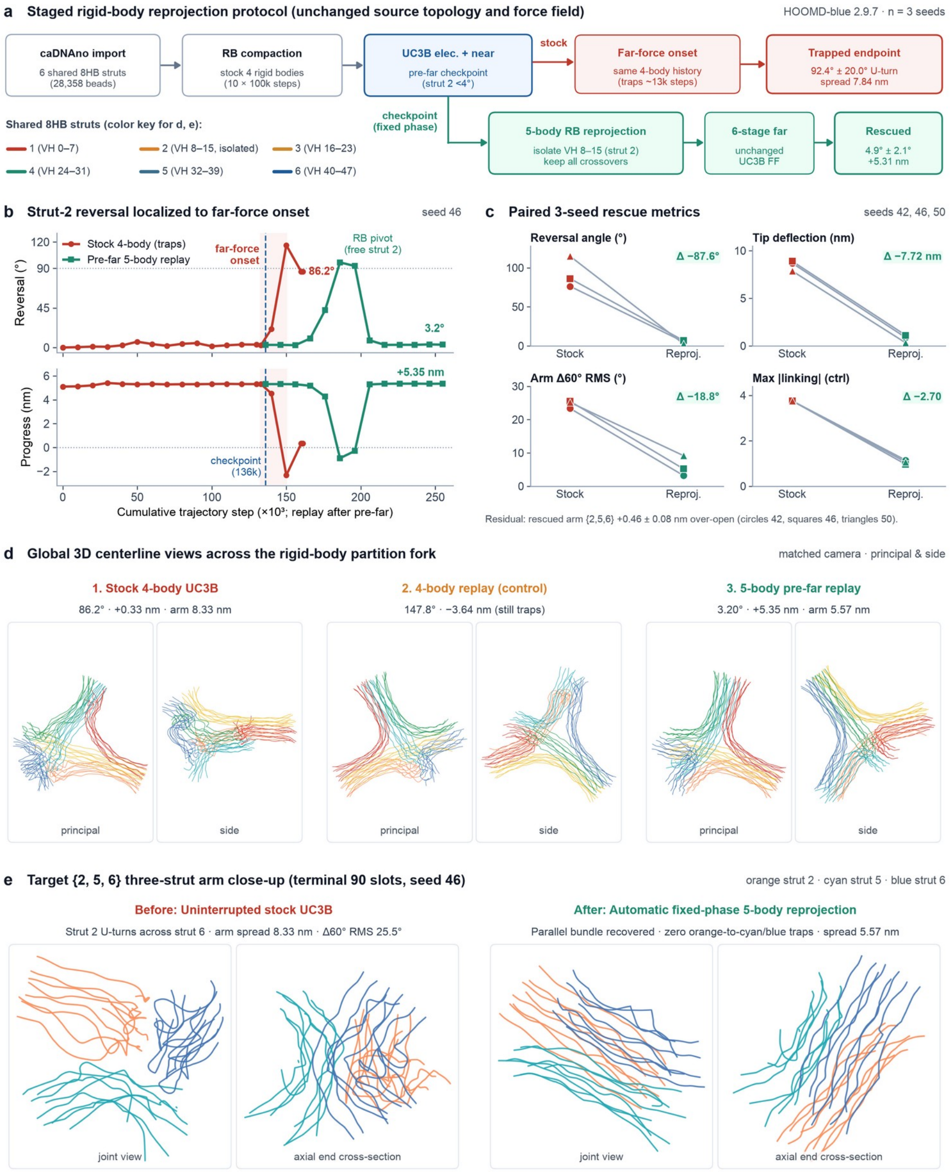


**Supplementary Note Fig. 10 | Tetrapod kinetic-trap rescue (legacy HOOMD-blue 2.9.7).** **a**, Default four-body protocol versus fixed-phase pre-far five-body reprojection isolating strut 2 (vh 8–15). **b**, Seed-46 reversal angle and signed progress traces. **c**, Paired three-seed geometry and maximum absolute linking rescue (n = 3). **d**, Global views comparing stock 4-body, 4-body replay control (147.8°), and 5-body reprojection. **e**, Target {2, 5, 6} arm close-ups.

#### General workflow, validation, and provenance

Match the first informative symptom to one mechanism, change one variable at a time against a matched-seed control, and record exact source SHA-256, simulator commit, container digest, CLI flags, random seed, failure phase/step, box dimensions, and any declared target coordinates. Choose decoders from content (ast.literal_eval for Python-literal .json files, written to a new strict-JSON derivative), reject reciprocal pointer mismatches or zero-duplex files, and stop on branched helix axes (> 2 axis neighbors, unsupported by the crossover-strain term).

**Validation.** Every candidate rescue must pass four checks (any failure is a hard stop): (1) **Input fidelity** (exact source or versioned derivative checksummed and all edits logged), (2) **Numerical integrity** (expected phases/frames, finite coordinates and energies, unchanged particle count/topology unless declared), (3) **Topological integrity** (reciprocal routing, connected components, periodic-image compatibility; recenter and resize box after any pre-positioning), and (4) **Structural check** against a retained matched-seed control (single-seed runs establish feasibility only). Untested boundaries: no benchmark design has an occupied insertion ≥ 150 nt (max 126 nt, nanobase 29_0, passed); never omit paired duplex insertions, and declare explicitly whether any SE(3) placement is topology-only (Case 3) or angle-conditioned. Runnable commands and YAML rescue schemas are maintained in troubleshooting.md in the Zenodo release.

| Case | Baseline build | Intervention backend | Seed(s) | Archive record |
|---|---|---|---|---|
| 1. HT3P & 5 blocks | Release build (_noconn derivatives) | HOOMD-blue 7.2.2 | 42 | block-source-correction-20261207.md |
| 1b. Long flat jumps | Release build + HOOMD 7.1.0 triangle | Stock UC3B / staged expansion | 42 | audit_curated120.tsv |
| 2. nanobase 277_0, 52_0 | Pre-release unit-inertia baseline | HOOMD-blue 7.2.2 (auto retry) | 42 | troubleshooting.md |
| 3. Douglas09_SlottedCross | Pre-release build | HOOMD-blue 7.2.2 (stock UC3B) | 42 | sphere-and-slottedcross-rescue-20261211.md |
| 4. Douglas09_icosa | Release build | HOOMD-blue 7.2.2 (stock UC3B) | 42 | audit_curated120.tsv |
| 5. Twist09_Beachball | Pre-release build | HOOMD-blue 7.2.2 (stock RB+UC3B) | 42 | beachball-rescue-20261211.md |
| 6. Sphere_match | Pre-release build | HOOMD-blue 7.2.2 (stock UC3B) | 42 | sphere-and-slottedcross-rescue-20261211.md |
| 7. Six-strut tetrapod | Legacy HOOMD 2.9.7 (4-body) | Legacy HOOMD 2.9.7 (5-body replay) | 42, 46, 50 | troubleshooting.md |

#### Supplementary Note 2 | Protocol stage ablations and evaluated approaches that did not improve accuracy

We evaluated both the required pipeline stages (§2.1) and nine protocol or parameter alternatives that failed to improve agreement with cryo-EM models (§§2.2–2.3, **Supplementary Note Fig. 11**). All values are Kabsch-aligned base-pair-midpoint RMSDs in Ångströms (negative Δ improves accuracy; design-balanced means weight each design equally). Historical tests (§§2.2–2.3) used the force field current at the time; each reported Δ against its matched control is the test result, and absolute RMSD levels should not be compared across sections or against the final release.

##### 2.1 Protocol stage ablations

Controlled ablations quantified each stage of the full physics protocol across four test groups: 12 designs at seed 42 for staged minimization, four ramp-stress designs for the inter-helix force ramp, three multi-domain calibration designs × 3 seeds (9 runs) for rigid-body compaction, and a complementary 90-run / nine-design cohort for terminal Langevin omission (Source Data).

| Ablated stage | Cohort | Measured effect |
|---|---|---|
| Collapse 7 minimization stages into 1 all-force quench | 12 designs (seed 42) | Strained designs distort with bond lengths changing up to 5.10 nm |
| Omit inter-helix force ramp | 4 ramp-stress designs | Particle displacements exceed 100 nm |
| Skip rigid-body compaction | 3 multi-domain designs × 3 seeds | Completion drops from 9/9 to 5/9 runs |
| Stop after staged FIRE (omit $2 \times 10^6$-step Langevin) | 9 designs (90 runs, earlier ablation cohort) | Saves ~6.6× GPU time in the 9-design cohort (~10.5× on the 7 cryo-EM structures, 42.0 s vs. 441 s in Note 5); costs 0.22 Å on unstrained bundles and 1.02 Å on two completing indel-strained bundles |

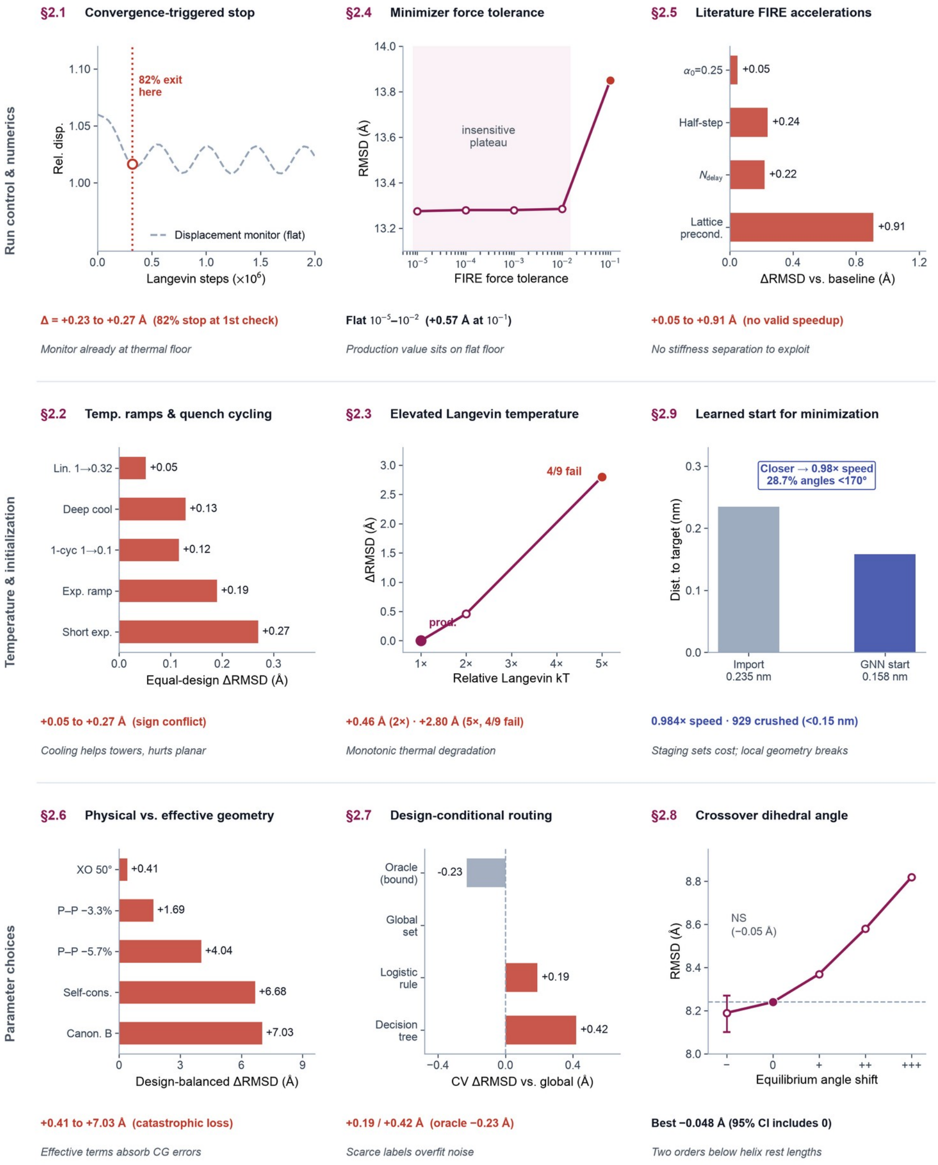


**Supplementary Note Fig. 11 | Summary of nine evaluated protocol and parameter approaches that did not improve accuracy.** Three-by-three atlas grouped by run control and numerics, temperature and initialization, and parameter choices. Each panel pairs its measured curve or bar chart against the matched baseline (grey) with its effect size and primary failure mechanism.

#### 2.2 Matrix of eight evaluated protocol and parameter alternatives

| Approach (Supplementary Note Fig. 11 card) | Tested settings and cohort | Measured effect vs. matched control | Disposition and mechanism |
| --- | --- | --- | --- |
| **Convergence-triggered stop** (panel a) | Default displacement monitor + 2,249 window/patience/tol combinations (7 designs × 12 seeds, 168 runs + 2nd cohort) | +0.23 Å (+0.27 Å 2nd cohort); 82% exit at earliest possible step; level/slope Spearman $\rho = -0.43, -0.61$ | **Rejected.** Mobile-particle displacement varies only 1–10% and sits at the thermal floor before check 1; every top setting acted as a fixed step. |
| **Temperature ramps & quench cycling** (panel b) | Historical exp. (+0.19 Å), short exp. (+0.27 Å), linear (−0.05 Å), anneal-cycle (+0.14 Å); greedy basin-hopping (+0.49 Å brick, −0.12 Å tower, +7–62% wall time); plus 1,008-run cooling & 504-run cycle ladders (Note 6) | Shallow linear cooling 1 → 0.316: +0.052 Å (+0.129 Å deep); one-cycle 1 → 0.1: +0.116 Å (+0.023 Å at 4 → 0.4, still worsening Pointer v2 and 16hb) | **Rejected.** Per-design sign conflict persists across cooling depths and high-temperature envelopes (Note 6). |

| Approach (Supplementary Note Fig. 11 card) | Tested settings and cohort | Measured effect vs. matched control | Disposition and mechanism |
| --- | --- | --- | --- |
| **Elevated Langevin $kT$** (panel c) | 2× and 5× production $kT$ (9 runs) | +0.46 Å (2×); +2.80 Å (5×, 4/9 trajectories failed) | **Rejected.** Monotonic thermal degradation; reduced $kT$ also fails sign coherence (Note 6). |
| **Minimizer force tolerance** (panel d) | $10^{-5}$ to $10^{-1}$ (3 designs × 6 seeds) | 13.275, 13.280, 13.280, 13.285 Å ($10^{-5}$–$10^{-2}$, 167–190 s); 13.850 Å (+0.57 Å) at $10^{-1}$ | **Retained default.** Production sits in a three-decade insensitive plateau ($10^{-5}$ to $10^{-2}$). |
| **FIRE 2.0 & preconditioning** (panel e) | FIRE 2.0 ($\alpha_0=0.25$, N_min=20, half-step-back, N_delay=20, dt_min), mass preconditioning, lattice preconditioning, step ceiling $5×10^4$, neighbor-check reduction | $\alpha_0=0.25$: +0.05 Å, 7% slower; half-step-back: 8% faster but +0.24 Å (different basin); N_delay: +0.22 Å, 3% slower; combined: +0.21 Å, no speedup; mass precond.: worse both ways; lattice precond.: +21% steps (82.8k → 100.4k) and +0.91 Å (initial steric clashes); ceiling/neighbor checks: null within ±4% | **Rejected.** UC3B bonded/nonbonded terms lack the orders-of-magnitude stiffness separation targeted by materials-science FIRE accelerations. |
| **Physical vs. effective geometry** (panel f) | Historical force field: phosphate $r_0$ shifts (−3.3%, −5.7%, self-consistent, canonical B-DNA); lattice cryo-EM spacing; 50° crossover angle | Phosphate $r_0$: +1.69 [+1.22, +2.25], +4.04 [+3.19, +5.02], +6.68 [+5.52, +8.03], +7.03 [+5.65, +8.51] Å; spacing+angle combined on Twisttower: 13.35 → 21.05 Å (3/3 seeds); 50° XO angle: +0.41 Å (+1.30 Å Twisttower) | **Rejected.** In that historical parameterization, single-term physical substitutions broke compensating effective terms, especially at inter-domain crossovers; global rest-length calibration is treated jointly in Note 3. |
| **Design-conditional routing** (panel g) | Design-level CV of logistic regression & decision tree on 3 topology features vs. global set (9.91 Å) and oracle (9.68 Å) | Logistic +0.19 Å (10.10 Å); tree +0.42 Å (10.33 Å); oracle ceiling only −0.23 Å (below seed noise); separate LODO mean penalty 0.39 Å (max 0.91 Å) | **Rejected.** Label scarcity causes routing rules to overfit noise; UC3B uses one global force field. |
| **Crossover dihedral equilibrium angle** (panel h) | Sweep around 0° (5 designs × 3 seeds) | Best −0.048 Å (95% CI −0.139 to +0.033); positive shifts degrade monotonically (8.24 → 8.37 → 8.58 → 8.82 Å); total dihedral leverage ~0.03 Å | **Retained default.** Two orders of magnitude weaker than helix rest lengths (Note 3). |

##### 2.3 Learned starting structure for staged minimization (Supplementary Note Fig. 11, panel i)

Before developing the deployed terminal-relaxation replacement (Note 5), we tested feeding a graph neural network’s predicted coordinates directly into the full staged minimization pipeline. Although the network moved initial structures closer to the minimized target across 28 withheld inputs (0.2346 → 0.1584 nm, paired reduction 0.0762 nm [95% CI 0.0408–0.1299], 25/28 improved, 3.8 ms median inference), staged minimization converted none of that proximity into speed because stage count is governed by the force-activation schedule:

| Metric | Cohort | Measured result |
| --- | --- | --- |
| Coordinate proximity (import → GNN) | 28 withheld inputs | 0.2346 → 0.1584 nm (−0.0762 nm, 25/28 improved, 3.8 ms) |
| End-to-end staged minimization speedup | 12 withheld designs × 3 seeds (36 runs) | 0.9836× (0.9556–0.9992, 3.683 s slower; 11/12 identical step counts; largest design added 15,625 LJ-init steps) |
| Raw GNN local geometry defects | 12 serialized designs | 929 collapsed bonds < 0.15 nm (min 0.0323 nm; 0 in import/true); 25.7% bonds outside [p0.1, p99.9]; 28.7% axis angles < 170° (min 53.1°, 0% in true/import; ~15% of particles carry half of MSE; 0.5 bond-loss weight did not prevent collapse) |

| Metric | Cohort | Measured result |
| --- | --- | --- |
| Second smooth global correction head | Native post-minimization labels | Absorbs 0.0307 of 0.5670 nm gap (within 0.0003 nm of output-family upper bound), leaving post-minimization cryo-EM RMSD worse by +0.0947 Å [+0.0042, +0.2209] |

Replacing the terminal Langevin leg via Laplacian smoothing plus native FIRE (Note 5) resolves both local admissibility and wall-clock cost.

#### Supplementary Note 3 | Force-field optimization, sensitivity analysis, and structural residuals

Complete graphical interaction terms appear in **Supplementary Figure 2**, full parameters in **Supplementary Table 1**, and 12-parameter sweeps and per-design response maps in **Supplementary Figures 4 and 5**. Here we summarize the coupled optimization design, factorial interactions, local sensitivity curvature, cross-validation, and geometric residuals (**Supplementary Note Fig. 12**).

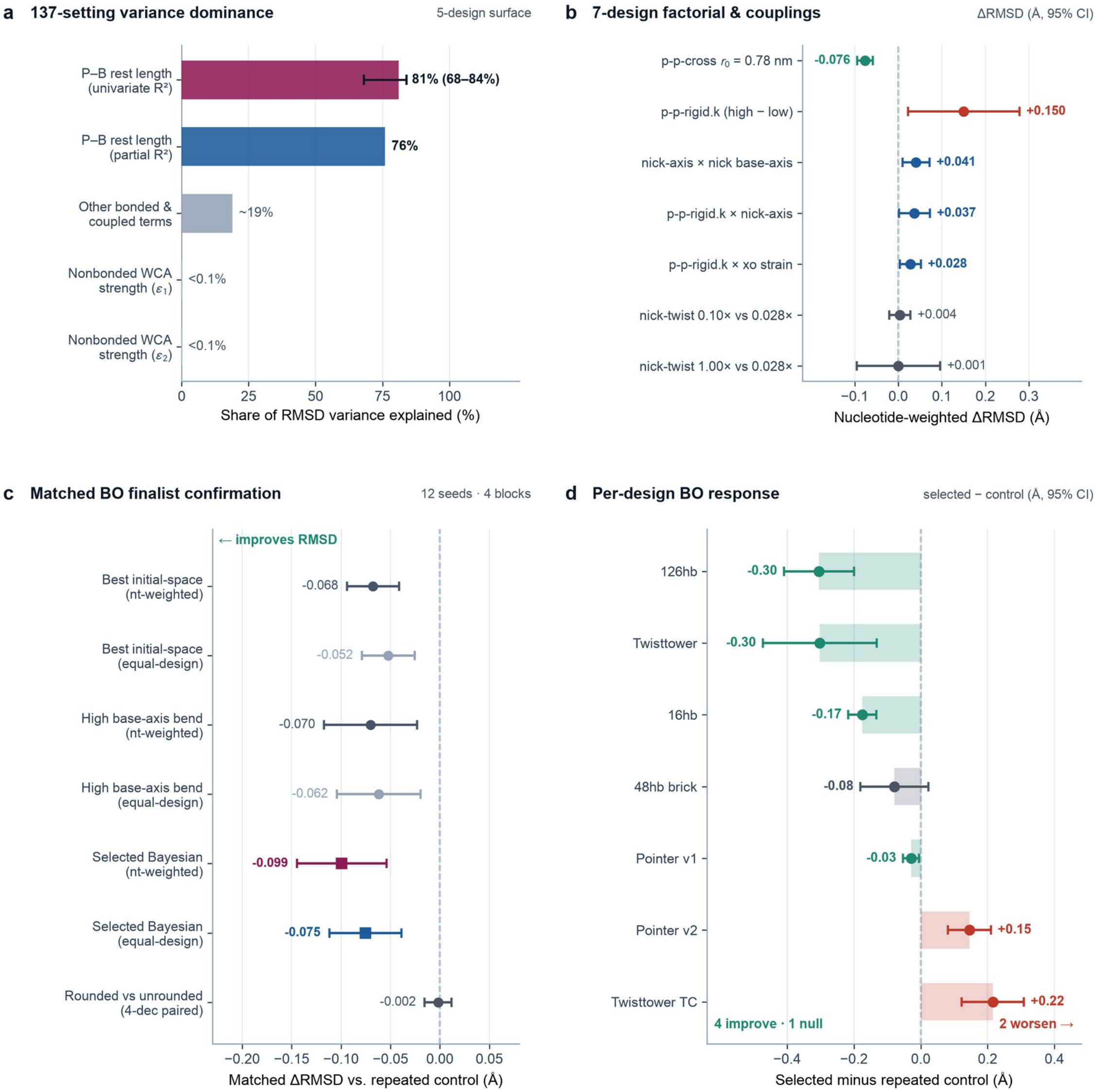



**Supplementary Note Fig. 12 | Force-field sensitivity dominance, factorial couplings, and matched Bayesian optimization response.** **a**, Variance decomposition on the historical 137-setting, five-design surface (P–B rest length explains 81% of RMSD variance, partial $R^2=0.76$; nonbonded strengths <0.1%). **b**, Seven-design factorial main effect, three resolved two-factor couplings, nick-twist screen, and p-p-cross rest-length shift (95% CIs). **c**, Matched 12-seed confirmation across finalists and four-decimal rounding check. **d**, Per-design shift from repeated control to selected setting (four improve, one unresolved, two worsen).

##### 3.1 Optimization design and couplings

Nick-axis (A3), nick base-axis (A5), and nick-twist (A10) coefficients were resolved independently across near and far types because a single scalar multiplier cannot express the selected nonzero-axis / zero-base-axis combination. Two coupled stages defined the bonded geometry: (1) a 64-point scrambled Sobol nine-parameter minor-groove initialization (b-b.r0, b-b-cross.r0, p-b.r0, square-lattice crossover asymmetry, p-p-rigid.k, crossover-strain scale, resolved nick-axis and nick base-axis factors, p-p-cross.r0; all 64 points scored 6.93–8.61 Å nt-weighted, median 7.39 Å, equal-design 6.97–8.39 Å, median 7.37 Å), and (2) an earlier five-variable coupled Bayesian refinement (p-p-rigid.k, crossover-strain scale, nick-axis bend, nick base-axis bend, p-p-cross.r0; 32 scrambled Sobol starts plus three six-candidate noisy-expected-improvement rounds, all seven calibration designs × 3 paired seeds with a physically repeated control, followed by 12-seed confirmation in four three-seed blocks). The primary objective weights each design by exact simulated nucleotide count while retaining equal-design means and individual responses (keeping Twisttower and Twisttower TC separate).

On the initial five-design, 137-setting development surface, log-transformed p-b.r0 explained 81% of RMSD variance (bootstrap 95% CI 68–84%, partial $R^2=0.76$), whereas both nonbonded WCA strengths had $R^2<0.001$. On the seven-design panel, the high-minus-low p-p-rigid.k main effect was +0.1505 Å [+0.0227, +0.2783], with three resolved two-factor couplings: nick-axis × nick base-axis +0.0409 [+0.0096, +0.0721], p-p-rigid.k × nick-axis +0.0372 [+0.0015, +0.0728], and p-p-rigid.k × crossover strain +0.0278 [+0.0036, +0.0520] Å. Nick-twist multipliers 0.10, 0.30, 1.0 relative to 0.028 were unresolved (+0.0039 [−0.0204, +0.0283], +0.0234 [−0.0016, +0.0484], +0.0005 [−0.0952, +0.0962] Å), so nick twist remained fixed. Shortening geometry-derived p-p-rigid.r0 by 0.010 nm improved 16hb (−1.1969 Å [−1.3423, −1.0515]) and regional twist (−0.0575 deg/bp [−0.0758, −0.0392]) but shifted the seven-design nt-weighted mean by +0.1910 Å [−0.0697, +0.4516]. Raising p-p-cross.r0 to 0.78 nm improved the aggregate by −0.0762 Å [−0.0944, −0.0581] over six seeds (with mixed per-design signs, and no further gain at 0.80–0.84 nm), motivating joint optimization.

##### 3.2 Centered 12-parameter sensitivity sweep (HOOMD-blue 7.2.2)

To map local curvature around the frozen four-decimal minor-groove force field sharing the release bonded rest lengths (3-seed center 6.410 ± 0.059 Å nt-weighted, 6.619 Å equal-design; distinct from the locked uc3b-20261208 release at 6.5546 ± 0.0596 Å), we ran 73 symmetric one-at-a-time settings (center plus six steps × 12 parameters × 7 designs × 3 seeds = 1,533 trajectories; **Supplementary Fig. 4** and Param_Sweep_1D):

| Parameter | Tested range | Max cohort Δ (Å) | Regime / per-design trade-off |
| --- | --- | --- | --- |
| p-p-rigid.r0 | 0.601–0.761 nm | +10.59 | Sensitive; 16hb gains −2.1 Å shorter while large bundles degrade +2 to +11 Å |
| b-b.r0 | 0.251–0.341 nm | +7.60 | Sensitive; cohort minimum at center (0.00 Å) |
| p-b.r0 | 0.903–1.053 nm | +4.92 | Sensitive; 16hb gains −1.2 to −2.1 Å larger while large bundles degrade |
| b-b-cross.r0 | 1.910–2.410 nm | +1.86 | Sensitive; opposing per-design trade-off (> 0.25 Å) |
| axis-angle.k | 200–3,200 | +1.32 | Sensitive; opposing per-design trade-off |
| p-p-rigid.k | 400–3,600 | +1.11 | Sensitive; opposing per-design trade-off |

| Parameter | Tested range | Max cohort Δ (Å) | Regime / per-design trade-off |
|---|---|---|---|
| latticefactor | 1.14–1.54 | +0.50 | Moderately sensitive; cohort minimum at center |
| p-p-cross-angle-departure.r0 | 0.15–0.85 rad | +0.47 | Moderately sensitive; cohort minimum at center |
| axis-angle-nick.k | 8–800 | +0.17 | Weak univariate impact |
| backbone-dihedral.r0 | 0.438–0.758 rad | ≤ 0.02 | Flat (inside seed noise; stiff p-p-rigid dominates duplex twist) |
| backbone-dihedral.k | 0.0076–0.7615 | ≤ 0.02 | Flat |
| lj-h-h.r0 | 0.70–1.00 nm | ≤ 0.02 | Flat (bonded crossover spans govern inter-helix packing) |

##### 3.3 Release verification, cross-validation, and structural residuals

Under HOOMD-blue 7.2.2 (seeds 42–53), the locked release (uc3b-20261208, commit 664c5ed; **Supplementary Tables 1–2**) reaches 6.5546 ± 0.0596 Å nt-weighted (95% CI 6.5168–6.5924 Å) and 6.6145 ± 0.0579 Å equal-design (6.5778–6.6513 Å), relaxing withheld 7NPN from 15.00 Å to 4.9865 ± 0.2110 Å (4.8525–5.1206 Å). Rounding bonded parameters to four decimal places in the historical confirmation cohort was neutral (−0.0017 Å [−0.0154, +0.0119] nt-weighted, −0.0004 Å [−0.0120, +0.0112] equal-design over 12 paired seeds).

Retrospective family-grouped leave-one-family-out (LODO) reselection held out matched families (Pointer v1+v2, Twisttower+TC, 48hb, 16hb, 126hb) across three nested minor-groove candidate pools (**Supplementary Table 2** reports the 73-candidate optimization pool, where the Twisttower family penalty of +0.72 Å averages +1.52 Å on Twisttower and −0.12 Å on Twisttower TC, yielding +0.20 Å nt-weighted and +0.21 Å equal-design penalties):

| Held-out family or check | Optimization pool ($n$ = 73) LODO Δ (Å) | BO pool ($n$ = 109) LODO Δ (Å) | Full minor-groove pool ($n$ = 348) LODO Δ (Å) |
|---|---|---|---|
| Pointer family (v1 + v2), 48hb, 16hb, 126hb (each) | 0.00 | 0.00 | 0.00 |
| Twisttower family (Twisttower + TC) | +0.72 (+1.52 / −0.12) | +0.72 (+1.52 / −0.12) | +0.89 (+1.99 / −0.25) |
| Mean family-level / aggregate (nt-wt & eq.) penalty | +0.14 / +0.20 & +0.21 | +0.14 / +0.20 & +0.20 | +0.18 / +0.25 & +0.25 |
| Five-design temporal hold-out (16hb + 126hb) | 0.00 | 0.00 | 0.00 |

Out-of-sample geometric validation and structural residuals across calibration and withheld designs:

| Observable / cohort | Measured UC3B result |
|---|---|
| Withheld honeycomb B brick (7NPN, 12 seeds) | 4.99 ± 0.21 Å (down from 15.00 Å import) |
| Bundle twist residuals (48hb right-handed / 16hb left-handed; full-length Bishop frame) | −2.33° residual vs. +22.6° cryo-EM (predicted +20.3°) / −1.93° residual vs. −20.2° cryo-EM (predicted −22.1°) |
| Per-helix rigid-fit decomposition | Removes 43–72% of systematic error on calibration (49% on 7NPN); non-crossover helices pack 0.0–1.3 Å closer and bow less between junctions |
| Out-of-sample 18-helix programmed curvature (12 seeds, mean ± s.d.) | 30° → 16 ± 2°, 60° → 53 ± 3°, 90° → 77 ± 4°, 120° → 106 ± 5°, 150° → 121 ± 7°, 180° → 149 ± 7° (81–88% of target for 60°–180°) |

#### Supplementary Note 4 | Independent SNUPI v3.10 verification and electrostatic cutoff tuning

Under SNUPI v3.10’s published static defaults (DO_ES = 1, ES_MG = 20 mM, ES_R_CUT = 2.5 nm, STT_STEP = 30, ES_TEMP = 300 K), harmonized base-pair-midpoint RMSDs across the six converging calibration designs averaged 16.91 Å (13.85–20.57 Å), above unrelaxed Cadnano import (14.74 Å across those six designs; 14.36 Å across all seven calibration designs). To separate scoring artifacts, user-adjustable parameters, and finite-element formulation limits, we independently re-scored every static equilibrium (*_STT.xyz), probed 15 .snp parameter settings on Pointer v1 and 48hb brick, and swept ES_R_CUT across all seven converging designs (8-core AMD EPYC zen4, MKL_NUM_THREADS=8).

#### 4.1 Verification and transverse-compression diagnosis

All six converging calibration designs and withheld 7NPN reported SOLUTION CONVERGED, passed directional and proper-Kabsch checks (det = +1 beat −1 by > 100 Å), and matched archived default RMSDs to four decimals across all six converging calibration designs (including Twisttower TC at 16.0395 Å). Matched bp counts in Supplementary Table 5 differ by 3–90 bp from Note 9 on four designs because SNUPI’s internal .xyz exporter retains simulator-specific terminal base pairs; per-design scores use each simulator’s full deterministic topology support. The 16hb bundle (7ARQ) aborted during initialization (exit 249, ~11 s) in set_HJ_INFO (line 215) regardless of DO_PAR_REL = 0, confirming an internal Holliday-junction parser failure.

At ES_R_CUT = 2.5 nm (25.0 Å, shorter than folded 26.1–27.7 Å inter-helix spacing), Debye–Hückel repulsion truncates prematurely: axial length (PC1) matched cryo-EM within 1–3% (0.970–1.012), whereas both transverse axes (PC2/PC3) compressed 11–16% (re-expansion factor 1.122–1.190), accounting for 34.8–64.4% (mean 53.9%) of default static MSE across calibration designs (23.9% on 7NPN).

**Supplementary Table 5 | Published-default (ES_R_CUT = 2.5 nm) versus cutoff-tuned (ES_R_CUT = 4.0 nm) SNUPI v3.10 across all eight designs (ES_MG = 20 mM, STT_STEP = 30, 8-core zen4).**

| Design (PDB) | Lattice | Status | Matched bp | Default RMSD (Å) | Tuned RMSD (Å) | ΔRMSD (Å) | Default spacing (Å) | Tuned spacing (Å) | Cryo-EM spacing (Å) | Default MSE comp. (%) | Tuned MSE comp. (%) | Default wall (s) | Tuned wall (s) |
|---|---|---|---|---|---|---|---|---|---|---|---|---|---|
| Pointer v1 (4V5X) | Square | converged | 7,219 | 13.85 | 9.62 | −4.23 | 23.49 | 26.10 | 26.43 | 49.7 | 0.7 | 163 | 353 |
| Pointer v2 (7ARE) | Square | converged | 7,246 | 13.89 | 6.75 | −7.14 | 23.70 | 26.84 | 27.58 | 64.4 | 1.1 | 161 | 363 |
| Twisttower (7ARV) | Square | converged | 7,982 | 18.92 | 12.23 | −6.68 | 22.99 | 25.11 | 26.88 | 61.6 | 13.5 | 248 | 418 |
| Twisttower TC (7ARY) | Square | converged | 7,726 | 16.04 | 11.23 | −4.81 | 22.79 | 24.70 | 26.09 | 50.6 | 5.4 | 174 | 492 |
| 48hb brick (7ART) | Honeycomb | converged | 8,064 | 18.18 | 18.40 | +0.22 | 23.67 | 25.44 | 27.67 | 34.8 | 3.3 | 192 | 513 |
| 16hb (7ARQ) | Honeycomb | failed init (set_HJ_INFO) | — | — | — | — | — | — | — | — | — | 11 | 11 |
| 126hb (7AS5) | Honeycomb | converged | 15,106 | 20.57 | 14.06 | −6.51 | 23.15 | 24.63 | 27.02 | 62.2 | 45.7 | 671 | 2,280 |
| **Six-design calibration mean** | **6 / 7** | **converged** | — | **16.91** | **12.05** | **−4.86** | **23.30** | **25.47** | **26.95** | **53.9** | **11.6** | **183 (med.)** | **455 (med.)** |
| B brick (7NPN, held-out) | Honeycomb | converged | 2,869 | 11.27 | 11.27 | −0.01 | 23.24 | 24.59 | 26.41 | 23.9 | −0.4 | 80 | 81 |

##### 4.2 Stage-1 electrostatic parameter probe and Stage-2 cutoff sweep

On Pointer v1 and 48hb brick (Supplementary Table 6, **Supplementary Note Fig. 13a**), ES_R_CUT = 4.0 nm at published ES_MG = 20 mM minimized Pointer v1 error (9.62 Å, compression MSE 0.7%); lowering ES_MG (10 → 0.5 mM) over-expanded spacing past cryo-EM, overriding ES_QEFF_USER (0.5, 1.0, 2.0) worsened RMSD (11.42–23.69 Å), and doubling solver iterations (ES_ITER_NUM = 6, STT_STEP = 50) reproduced coordinates to four significant figures.

**Supplementary Table 6 | Stage-1 electrostatic parameter probe on Pointer v1 (4V5X) and 48hb brick (7ART).**

| Setting | Design | RMSD (Å) | SNUPI spacing (Å) | Transverse scale | Rescaled RMSD (Å) | Comp. MSE (%) |
|---|---|---|---|---|---|---|
| DO_ES = 0 (off) | Pointer v1 | 21.41 | 21.03 | 1.246 | 11.96 | 68.8 |
| ES_R_CUT = 2.5 nm, 20 mM (default) | Pointer v1 | 13.85 | 23.49 | 1.122 | 9.82 | 49.7 |
| ES_R_CUT = 3.5 nm, 20 mM | Pointer v1 | 9.85 | 25.55 | 1.036 | 9.42 | 8.6 |
| **ES_R_CUT = 4.0 nm, 20 mM (tuned)** | **Pointer v1** | **9.62** | **26.10** | **1.014** | **9.58** | **0.7** |
| ES_R_CUT = 4.0 nm, 10 / 5 / 2 / 1 / 0.5 mM | Pointer v1 | 9.85 / 10.40 / 11.23 / 11.68 / 12.00 | 26.77–28.31 | 0.992–0.945 | 9.78–10.46 | 1.3–24.0 |
| 4.0 nm, 20 mM, ES_QEFF_USER = 0.5 / 1.0 / 2.0 | Pointer v1 | 11.42 / 11.87 / 23.69 | 24.34 / 28.40 / 33.34 | 1.078 / 0.944 / 0.828 | 9.53 / 10.30 / 13.23 | 30.4 / 24.7 / 68.8 |
| 4.0 nm, 5 mM, ES_CONN = 2 | Pointer v1 | 10.11 | 27.23 | 0.976 | 9.75 | 7.1 |
| 4.0 nm, 2 mM, ITER=6, STEP=50 | Pointer v1 | 11.23 | 27.87 | 0.957 | 10.25 | 16.6 |
| DO_ES = 0 (off) | 48hb brick | 22.05 | 21.36 | 1.244 | 11.09 | 74.7 |
| ES_R_CUT = 2.5 nm, 20 mM (default) | 48hb brick | 18.18 | 23.67 | 1.129 | 14.68 | 34.8 |
| ES_R_CUT = 3.5 nm, 20 mM | 48hb brick | 18.20 | 24.74 | 1.073 | 17.23 | 10.4 |
| **ES_R_CUT = 4.0 nm, 20 mM (tuned)** | **48hb brick** | **18.40** | **25.44** | **1.046** | **18.10** | **3.3** |
| ES_R_CUT = 4.0 nm, 10 / 2 / 1 / 0.5 mM | 48hb brick | 18.89 / 20.05 / 20.32 / 20.54 | 25.86–26.73 | 1.031–0.997 | 18.79–20.42 | 1.1–1.2 |
| 4.0 nm, 2 mM, ITER=6, STEP=50 | 48hb brick | 20.03 | 26.50 | 1.006 | 19.97 | 0.6 |

Across all seven converging designs (35 runs, Supplementary Table 7, **Supplementary Note Fig. 13b–c**), setting ES_R_CUT = 4.0 nm at 20 mM lowered the six-design calibration mean monotonically from 16.91 to 12.05 Å (−4.86 Å; square-lattice mean 15.67 → 9.96 Å, matching or exceeding mrDNA on all four and oxDNA on three; 126hb 20.57 → 14.06 Å with +0.10° twist error) at 1.7–3.4× higher CPU wall time (median 3.0 → 7.6 min; 7NPN 80 → 81 s startup-limited). Dropping ES_MG to 10 mM worsened 6/7 designs (12.18 Å mean) and caused Newton bisections on 126hb.

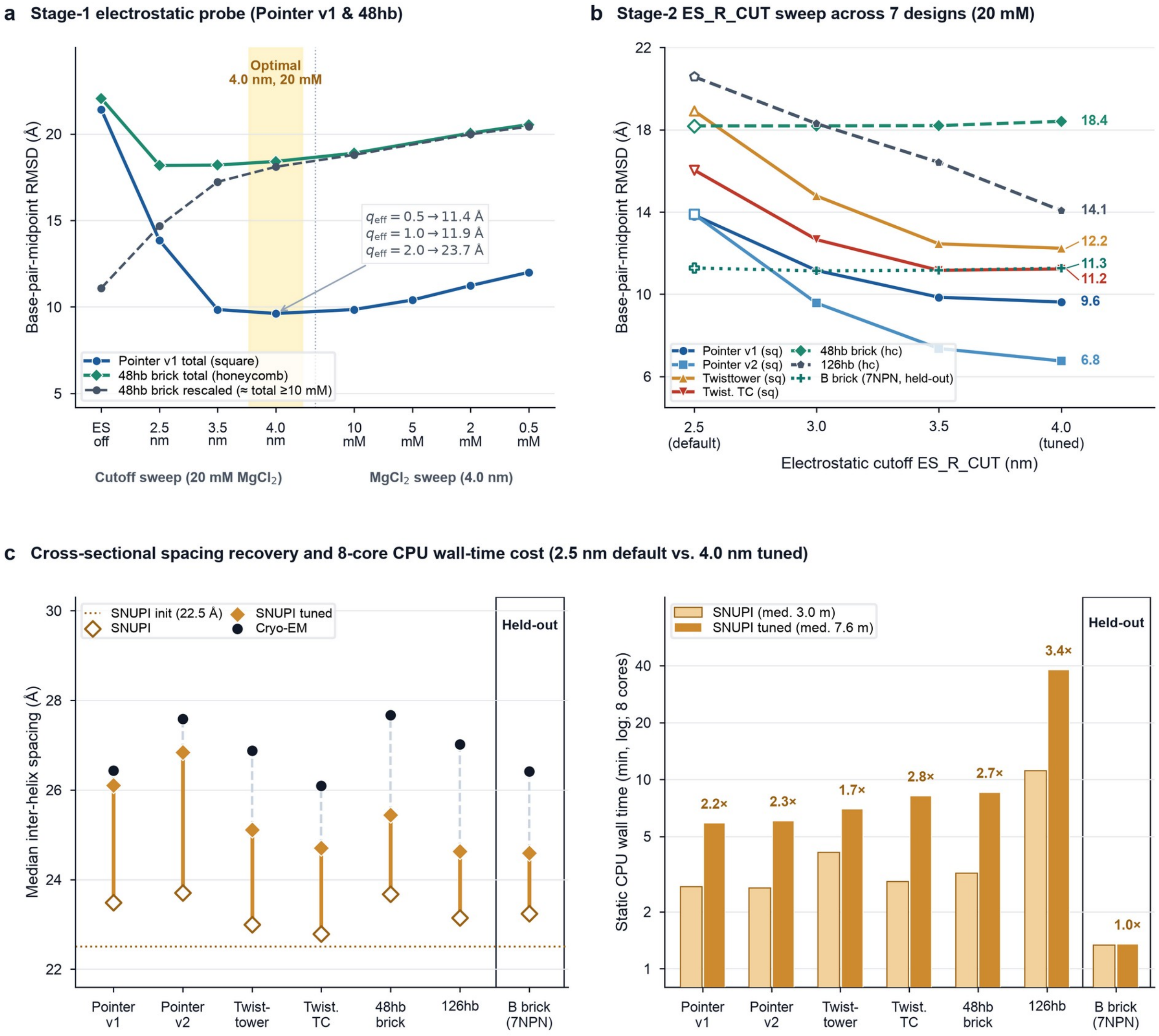


**Supplementary Note Fig. 13 | Systematic SNUPI v3.10 electrostatic parameter tuning across seven converging designs.** **a**, Stage-1 probe on Pointer v1 and 48hb brick sweeping cutoff (2.5–4.0 nm) and $MgCl_2$ (10–0.5 mM), plus 48hb rescaled RMSD and $q_{eff}$ inset. **b**, Stage-2 cutoff sweep (2.5 → 4.0 nm, 20 mM) across six calibration designs and withheld 7NPN (hollow markers: 2.5 nm defaults). **c**, Left: inter-helix spacing recovery relative to 22.5 Å init and cryo-EM; right: 8-core zen4 static CPU wall time (log scale).

**Supplementary Table 7 | Stage-2 SNUPI v3.10 sweep across seven converging designs.** Slab twist measures proximal-to-distal SE(3) rotation across interior slabs (12% end trim, distinct from full-length Bishop-frame twist in Note 3); Δtwist is SNUPI minus cryo-EM (Source Data).

| Design | Metric | Default (2.5 nm) | 3.0 nm | 3.5 nm | **Tuned (4.0 nm)** | 4.0 nm, 10 mM |
| --- | --- | --- | --- | --- | --- | --- |
| Pointer v1 (4V5X, sq) | RMSD / Spacing / Δtwist / Wall | 13.85 / 23.49 / −7.2° / 163 s | 11.15 / 24.64 / −9.2° / 196 s | 9.85 / 25.55 / −10.4° / 268 s | **9.62 / 26.10 / −11.0° / 353 s** | 9.85 / 26.77 / −11.7° / 366 s |
| Pointer v2 (7ARE, sq) | RMSD / Spacing / Δtwist / Wall | 13.89 / 23.70 / −2.0° / 161 s | 9.57 / 25.09 / −4.6° / 209 s | 7.36 / 26.10 / −6.0° / 289 s | **6.75 / 26.84 / −6.8° / 363 s** | 7.24 / 27.60 / −7.7° / 428 s |
| Twisttower (7ARV, sq) | RMSD / Spacing / Δtwist / Wall | 18.92 / 22.99 / −3.7° / 248 s | 14.78 / 23.92 / −4.4° / 444 s | 12.45 / 24.77 / −5.2° / 803 s | **12.23 / 25.11 / −5.7° / 418 s** | 12.72 / 25.72 / −6.0° / 765 s |

| Design | Metric | Default (2.5 nm) | 3.0 nm | 3.5 nm | **Tuned (4.0 nm)** | 4.0 nm, 10 mM |
|---|---|---|---|---|---|---|
| Twisttower TC (7ARY, sq) | RMSD / Spacing / Δtwist / Wall | 16.04 / 22.79 / −2.7° / 174 s | 12.65 / 23.68 / −2.6° / 225 s | 11.16 / 24.38 / −2.8° / 269 s | **11.23 / 24.70 / −2.7° / 492 s** | 11.68 / 25.36 / −2.9° / 328 s |
| 48hb brick (7ART, hc) | RMSD / Spacing / Δtwist / Wall | 18.18 / 23.67 / −13.6° / 192 s | 18.18 / 24.42 / −16.4° / 189 s | 18.20 / 24.74 / −17.3° / 223 s | **18.40 / 25.44 / −18.7° / 513 s** | 18.89 / 25.86 / −19.6° / 837 s |
| 126hb (7AS5, hc) | RMSD / Spacing / Δtwist / Wall | 20.57 / 23.15 / +0.8° / 671 s | 18.29 / 23.69 / +0.5° / 1,146 s | 16.41 / 24.03 / +0.4° / 1,164 s | **14.06 / 24.63 / +0.1° / 2,280 s** | 12.70 / 25.02 / −0.1° / 2,313 s |
| **Six-design cal. mean** | **Mean [95% *t* CI] / Med. wall** | **16.91 [14.00, 19.81] / 183 s** | **14.10 [10.29, 17.92] / 217 s** | **12.57 [8.30, 16.85] / 279 s** | **12.05 [7.87, 16.22] / 455 s** | **12.18 [8.10, 16.27] / 597 s** |
| B brick (7NPN, held-out) | RMSD / Spacing / Δtwist / Wall | 11.27 / 23.24 / −12.1° / 80 s | 11.13 / 23.82 / −13.8° / 82 s | 11.17 / 24.05 / −14.6° / 89 s | **11.27 / 24.59 / −15.6° / 81 s** | 11.40 / 24.88 / −16.0° / 117 s |

##### 4.3 Parameter limits versus formulation coupling

Increasing electrostatic repulsion monotonically shifts every untwist-corrected bundle left-handed (Pointer v1: +5.1° → +1.3° vs. +12.3° cryo-EM; 48hb: −1.7° → −6.8° vs. +11.9°; 7NPN: +5.4° → +1.9° vs. +17.5°; all measured by 12%-end-trimmed interior-slab SE(3) twist, distinct from full-length Bishop-frame twist in Note 3; **Supplementary Fig. 5f–g**). On slender right-handed honeycomb bricks (48hb and 7NPN), removing cross-sectional compression at 4.0 nm (34.8% → 3.3% and 23.9% → −0.4% MSE) simultaneously raises transverse-rescaled shape error (14.68 → 18.10 Å on 48hb, 9.83 → 11.29 Å on 7NPN), leaving total RMSD flat (18.40 and 11.27 Å vs. 5.47 and 4.99 Å in UC3B). Thus ES_R_CUT = 4.0 nm corrects default transverse compression (−4.86 Å gain across calibration), whereas radial-expansion-to-left-handed-twist coupling in slender honeycomb bricks and 16hb’s set_HJ_INFO failure were not resolved by the tested user-level parameter adjustments.

#### Supplementary Note 5 | Neural proposal, C99 fast-FIRE backend, and DeepSNUPI comparison

To accelerate prediction beyond the $2 \times 10^6$-step Langevin leg, we pair a single-pass equivariant graph neural network with bond-graph Laplacian smoothing and short native FIRE minimization under the locked UC3B force field (uc3b-20261208; **Supplementary Table 2**, **Main Fig. 5**, and **Supplementary Fig. 8**). All accuracy metrics below are base-pair-midpoint RMSDs scored directly against the deposited cryo-EM atomic models (Source Data).

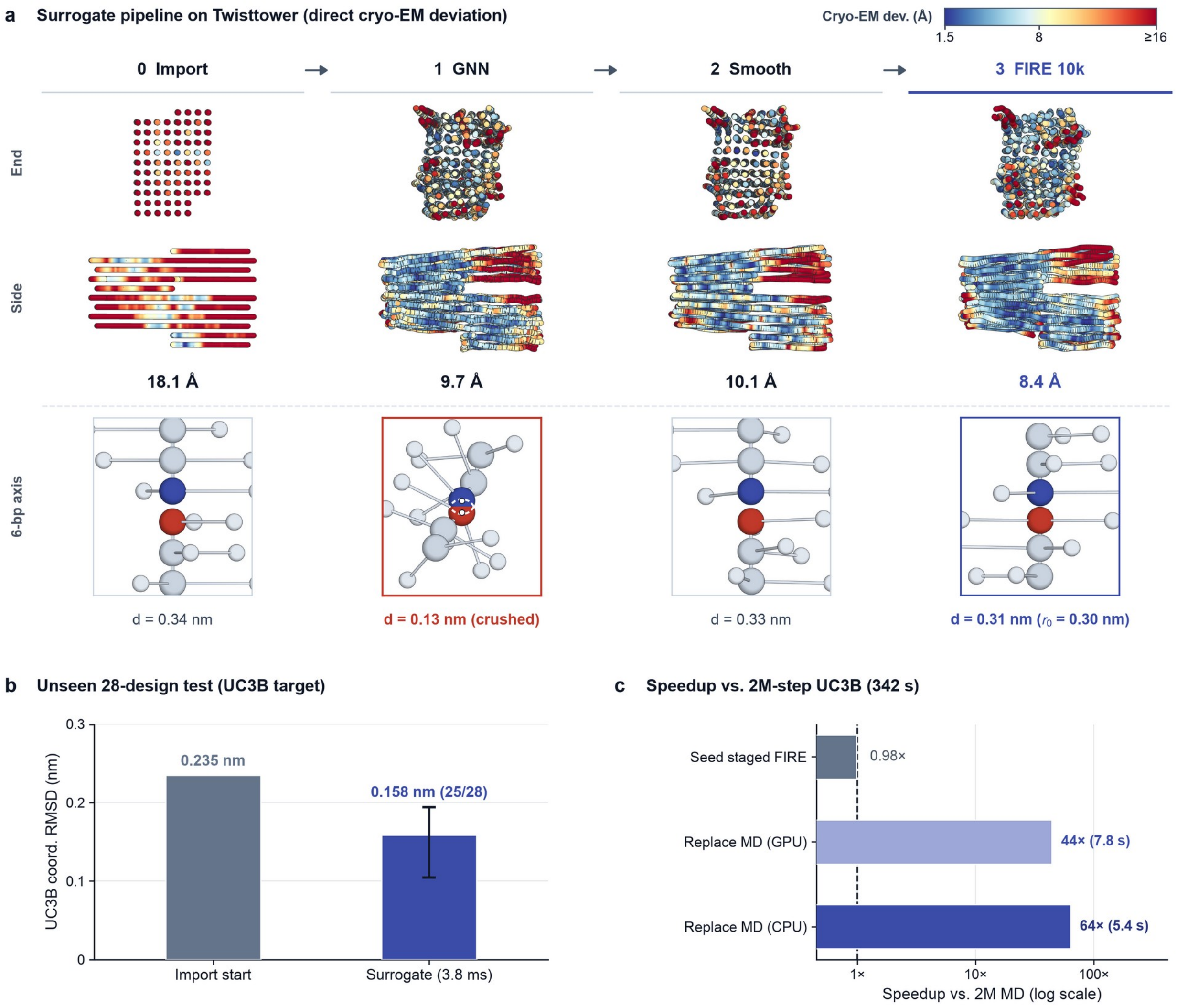


**Supplementary Note Fig. 14 | Neural deformation proposal mechanism, bond-collapse recovery, and out-of-distribution generalization.** **a**, Four-stage progression and matched-scale close-ups of an interior 6-bp helix segment centered on an adjacent b–b pair (d = 0.34 nm at import, collapsed to 0.13 nm with an axis kink by raw GNN, separated to 0.33 nm by Laplacian smoothing at $\lambda = 30$, and relaxed to 0.31 nm by FIRE; bead radius $r_0/2=1.48$ Å; development cohort illustration). **b**, Out-of-distribution coordinate generalization on 28 unseen designs scored directly against UC3B coordinates (0.235 → 0.158 nm, 25/28 improved in 3.8 ms; Note 2, §2.3). **c**, Relative speedup over full $2 \times 10^6$-step GPU MD (locked timings in §§5.2–5.3 and Supplementary Fig. 8).

#### 5.1 Pipeline stages, stability gate, and C99 backend

- **S0 (Import):** Unrelaxed Cadnano blueprint (14.36 Å equal-design / 15.05 Å nt-weighted across calibration; 15.00 Å on withheld 7NPN).
- **S1 (Equivariant GNN):** Predicts 102 coefficients of a centered, rigid-equivariant body-quartic polynomial deformation field (~0.02 s on an H100 GPU, 0.008 s on 7NPN; <0.5 s on CPU), dropping cryo-EM RMSD to 7.22 Å equal-design (9.47 Å on 7NPN) while introducing collapsed bonds < 0.15 nm (3,502 across 7 calibration designs, 144 on 7NPN) and 99th-percentile angle errors (49.2° calibration, 45.9° on 7NPN).
- **S2 (Bond-graph Laplacian filter):** Solving $(I+\lambda L)^{-1}$ at $\lambda=30$ (~0.8 s CPU conjugate gradient; 0.13 s on 7NPN) eliminates every collapsed bond (3,502 → 0, 144 → 0) at a small RMSD shift (7.22 → 7.62 Å from $\lambda=0$ to $\lambda=30$; full sweep across $\lambda \in [0,300]$ gives 7.22, 7.49, 7.62, 8.39 Å at $\lambda=0,10,30,300$;

**Supplementary Fig. 8**). Across epochs (4k vs 8k) and $\lambda \in \{10, 30\}$, only 4k · λ=30 ran all 7/7 calibration designs plus 7NPN without integrator failure.

- **S3 (Native C99 CPU FIRE):** Profiling warm HOOMD GPU FIRE (7.76 s + ~20 s cold startup) showed ~69% Python wrapper overhead. Because UC3B has four analytic terms with $r_c \leq 1.07$ nm, a zero-dependency multithreaded C99 solver (uc3b_fire.c, compiled with clang -O3 -ffast-math -mcpu=native -pthread) matches HOOMD-blue energies to seven significant digits, completing the 10,000-step FIRE stage across all eight cryo-EM designs in 1.9–17.6 s on eight AMD EPYC zen4 CPU cores (8.4 s mean; 9.1 s cal-7 mean, 3.70 s on 7NPN, excluding GNN inference and smoothing) within 0.02 Å of HOOMD GPU FIRE (6.78 vs. 6.76 Å equal-design).

##### 5.2 Candidate routes and per-design cryo-EM progression

*Note on timing boundary:* Route C and Route D wall times below report the 8-core AMD EPYC zen4 C99 CPU FIRE stage alone (excluding ~0.02 s H100 GPU inference and ~0.8 s CPU smoothing); full end-to-end 8-thread CPU wall times on the 120-design benchmark (14.2 s median) are reported in Note 10.

| Route | Strategy | 7-design eq. (nt-wt) Å | Withheld 7NPN Å | All-8 nt-wt Å | Mean time cal-7 (7NPN) | Collapsed (<0.15 nm) |
|---|---|---|---|---|---|---|
| A | Raw GNN (λ = 0) | 7.22 (7.34) | 9.47 | 7.45 | 0.02 s GPU (0.008 s) | 500/design (144) |
| B | GNN → Smooth (λ = 30) | 7.62 (7.76) | 10.01 | 7.87 | 0.80 s CPU (0.13 s) | 0 |
| C | GNN → Smooth → C99 FIRE 5k | 6.76 (6.72) | 7.33 | 6.75 | 4.7 s CPU FIRE (1.86 s) | 0 |
| **D (sel.)** | **GNN → Smooth → C99 FIRE 10k** | **6.78 (6.71)** | **6.29** | **6.69** | **9.1 s CPU FIRE (3.70 s)** | **0** |
| E | Route D → +500k GPU MD | 6.56 (6.49) | 4.59 | 6.39 | 88.1 s GPU (70.0 s) | 0 |
| F | Staged FIRE only (31.5k, no GNN) | 7.44 (7.40) | 5.45 | 7.31 | 42.0 s GPU | 0 |
| Ref. | Full 2M-step UC3B MD (12 seeds) | 6.61 (6.55) | 4.99 | 6.47 | 441 s GPU (314 s) | 0 |

| Design (matched bp) | S0 Import (Å) | S1 GNN (Å; crushed) | S2 Smooth λ=30 (Å) | S3 HOOMD 10k (Å) | S3 C99 10k (Å; CPU s) | C99 5k (Å; CPU s) | S4 +500k MD (Å; GPU s) | Full 2M MD (Å) |
|---|---|---|---|---|---|---|---|---|
| Pointer v1 (7,216, Sq) | 11.03 | 6.10 (306) | 6.62 | 5.59 | 5.60 (8.46 s) | 5.62 (4.35 s) | 5.42 (84.2 s) | 5.41 |
| Pointer v2 (7,229, Sq) | 10.38 | 5.60 (332) | 6.20 | 5.53 | 5.59 (8.42 s) | 5.52 (4.30 s) | 5.11 (82.2 s) | 5.19 |
| 48hb brick (8,064, HC) | 16.61 | 6.17 (617) | 6.67 | 5.89 | 5.93 (9.33 s) | 5.67 (4.73 s) | 5.35 (112.5 s) | 5.47 |
| Twisttower (7,909, Sq) | 18.55 | 9.90 (346) | 10.32 | 8.58 | 8.53 (9.35 s) | 9.01 (4.77 s) | 8.13 (83.9 s) | 7.81 |
| Twisttower TC (7,636, Sq) | 15.38 | 7.58 (359) | 7.86 | 6.91 | 7.01 (8.86 s) | 6.97 (4.52 s) | 6.90 (84.1 s) | 7.07 |
| 16hb (1,312, HC) | 12.07 | 7.34 (27) | 7.43 | 7.81 | 7.86 (1.87 s) | 7.57 (0.95 s) | 7.99 (68.0 s) | 8.08 |
| 126hb (15,106, HC) | 16.52 | 7.90 (1,515) | 8.22 | 7.00 | 6.97 (17.55 s) | 6.96 (8.95 s) | 7.01 (101.9 s) | 7.27 |
| **Calibration eq. (nt-wt)** | **14.36 (15.05)** | **7.22 (7.34)** | **7.62 (7.76)** | **6.76 (6.70)** | **6.78 (6.71)** | **6.76 (6.72)** | **6.56 (6.49)** | **6.61 (6.55)** |

| Design (matched bp) | S0 Import (Å) | S1 GNN (Å; crushed) | S2 Smooth $\lambda=30$ (Å) | S3 HOOMD 10k (Å) | S3 C99 10k (Å; CPU s) | C99 5k (Å; CPU s) | S4 +500k MD (Å; GPU s) | Full 2M MD (Å) |
|---|---|---|---|---|---|---|---|---|
| **7NPN held-out** (2,869, HC) | 15.00 | 9.47 (144) | 10.01 | 6.39 | 6.29 (3.70 s) | 7.33 (1.86 s) | 4.59 (70.0 s) | 4.99 |
| **All-8 nt-wt** | **15.05** | **7.45** | **7.87** | **6.68** | **6.69 (8.44 s)** | **6.75 (4.30 s)** | **6.39 (85.8 s)** | **6.47** |

**Scope boundaries:** (1) The network targets the 12-seed $2 \times 10^6$-step terminal mean, not a thermodynamic ensemble; (2) all seven calibration designs entered training/selection, whereas 7NPN (zero-shot) and the 28-design UC3B coordinate set (Note 2, §2.3) are out of sample; (3) uc3b_fire.c hard-codes the locked release force field without runtime --cgparams overrides.

##### 5.3 Direct comparison with DeepSNUPI

We compared UC3B Route D against DeepSNUPI (SSDL-SNU/DeepSNUPI, 7-model ensemble) on all eight cryo-EM designs under the same harmonized base-pair-midpoint RMSD metric (**Main Fig. 5d**, **Supplementary Fig. 8e**, and Methods for quadrant translation and refinement settings). DeepSNUPI requires SNUPI v3.10 to construct initial base-pair graphs (13.7–78.7 s CPU) and inherits SNUPI’s initialization failure on 16hb (7ARQ), completing 7/8 structures:

| Method / input control | 6-design cal. eq. (nt-wt) Å | Withheld 7NPN Å | Pointer v2 / Twisttower TC (shipped graphs) Å | Compute time (excl. SNUPI graph build / GNN+smooth) |
|---|---|---|---|---|
| DeepSNUPI direct (origin-centered graphs) | 27.77 | 24.54 | — | 0.51–0.78 s (RTX 4090) / 1.4–10.2 s (8-core CPU) |
| DeepSNUPI direct (translated quadrant) | 19.40 | 12.53 | 16.40 / 15.67 | 0.51–0.78 s (RTX 4090) / 1.4–10.2 s (8-core CPU) |
| DeepSNUPI + 200-step GPU physics refinement | 17.70 (17.72) | 11.56 | 11.56 / 12.58 | 8.1–15.0 s (RTX 4090) |
| SNUPI v3.10 default static teacher (2.5 nm) | 16.91 | 11.27 | — | 161–671 s (8-core CPU) |
| **UC3B Route D (GNN + C99 FIRE 10k)** | **6.60 (6.67); all 7: 6.78 (6.71)** | **6.29** | **5.59 / 7.01** | **1.9–17.6 s FIRE (8-core CPU; 3.7 s on 7NPN)** |

DeepSNUPI tracks its default 2.5 nm SNUPI static teacher; lacking translation invariance in its linear encoder, origin-centered graphs degrade sharply unless translated into its training quadrant.

#### Supplementary Note 6 | Terminal Langevin leg length and global terminal controls

The full physics protocol ends with a fixed $2 \times 10^6$-step Langevin leg scored over its final 25 frames. During force-field development (using an earlier pre-release minor-groove parameterization in HOOMD-blue 7.1.0), we tested whether extending the leg or adjusting any global terminal control (temperature, timestep, friction, reference-free stopping, cooling, or cycling) improves all seven calibration designs simultaneously. Absolute 2M-step RMSDs in Supplementary Tables 8 and 9 therefore reflect that earlier parameterization (for example, 10.571 Å on Twisttower and 7.341 Å aggregate versus 7.808 Å and 6.555 Å in the locked uc3b-20261208 release); the qualitative finding carried forward to the release protocol is that designs exhibit opposite drift signs under global terminal adjustments, so no single terminal lever improved the full panel simultaneously.

##### 6.1 Historical leg-length ladder and reference-free motion (pre-release HOOMD-blue 7.1.0)

Running all seven designs at 1, 2, 5, 10, and $15 \times 10^6$ steps (3 seeds/cell, 105 trajectories, earlier pre-release parameterization) separates the panel into three incompatible response groups (Supplementary Table 8): three designs are insensitive (Pointer v1, 16hb, 48hb brick), two improve (Twisttower TC, Twisttower), and two worsen (Pointer v2, 126hb). Although the nt-weighted aggregate falls from 7.556 Å (1M) to 7.341 Å (15M), that reduction masks opposite per-design signs; 126hb does not settle within 15M steps and is flagged as unconverged, and Twisttower has wide seed variance at 15M (SD = 0.956 Å, vs. 0.284 Å at 2M in the locked release).

**Supplementary Table 8 | Historical base-pair-midpoint RMSD (Å) versus terminal leg length (earlier pre-release parameterization, HOOMD-blue 7.1.0; 3-seed mean, final 25 frames).**

| Design | 1M | 2M | 5M | 10M | 15M | 15M − 1M ($t$) | Group |
|---|---|---|---|---|---|---|---|
| Pointer v1 | 5.363 | 5.293 | 5.312 | 5.304 | 5.333 | −0.031 (−0.57) | flat |
| 16-helix bundle | 8.710 | 8.786 | 8.805 | 8.871 | 8.771 | +0.061 (+0.57) | flat |
| 48-helix brick | 6.239 | 6.076 | 6.171 | 6.362 | 6.116 | −0.123 (−1.63) | flat |
| Pointer v2 | 5.480 | 5.640 | 5.724 | 5.775 | 5.899 | +0.420 (+4.66) | degrades |
| 126-helix bundle | 7.702 | 7.886 | 8.007 | 8.104 | 7.942 | +0.240 (+4.62) | degrades |
| Twisttower TC | 8.613 | 8.270 | 8.303 | 7.992 | 8.176 | −0.437 (−2.85) | improving |
| Twisttower | 11.288 | 10.571 | 9.985 | 10.010 | 9.524 | −1.764 (−3.08) | improving |

Reference-free terminal motion (split-half distance between aligned first-12 and last-12 frames of the final-25-frame window across 48 seeds; Supplementary Table 9) does not predict whether motion moves toward or away from the reference (Spearman $\rho = -0.286$, exact $p = 0.556$; 50-vs-50 frames $\rho = -0.464$, $p = 0.302$). In a shared rigid gauge, $\Delta MSE = 2\langle e \cdot d \rangle + \langle \|d\|^2 \rangle$ (realignment shifts endpoint RMSD by ≤ 0.0013 Å): improvement depends on the unavailable error–displacement cosine ($\rho = 0.893$, $p = 0.0123$), not displacement magnitude ($\rho = -0.321$, $p = 0.498$). Exploratory audits of 10 topology features (strongest: mean staple length, Pointer v1 49.6 vs. v2 39.6 bp, unadjusted $\rho = -0.750$, Holm $p = 0.663$) and 14 reference-free energy/geometry diagnostics (all Holm $p = 1.000$) yielded no validated stopping predictor. Split-half distance therefore serves only as a non-stationarity caveat.

**Supplementary Table 9 | Historical reference-free split-half motion and signed leg ΔRMSD (earlier pre-release parameterization, HOOMD-blue 7.1.0; 48 seeds, mean [95% $t$ CI]).**

| Design | Group | Split-half distance (Å) | Signed ΔRMSD (final-25 − first-25, Å) |
|---|---|---|---|
| Pointer v1 | flat | 1.127 [1.085, 1.169] | −0.082 [−0.115, −0.048] |
| 16-helix bundle | flat | 1.556 [1.473, 1.638] | +0.047 [−0.055, +0.150] |
| 48-helix brick | flat | 1.342 [1.306, 1.378] | −0.209 [−0.263, −0.154] |
| Pointer v2 | degrades | 1.173 [1.130, 1.217] | +0.274 [+0.225, +0.323] |
| 126-helix bundle | degrades | 1.432 [1.403, 1.462] | +0.404 [+0.364, +0.444] |
| Twisttower TC | improving | 1.493 [1.433, 1.553] | −1.040 [−1.139, −0.941] |
| Twisttower | improving | 1.542 [1.495, 1.589] | −1.470 [−1.609, −1.330] |

##### 6.2 Controlled evaluation of global terminal-phase levers

Prospective screening (same pre-release HOOMD-blue 7.1.0 parameterization) required any candidate starting from completed minimization (--dna-gamma is helical twist, not friction; -cg langevin reloads positions with fresh velocities/RNG and was evaluated with explicit reload controls) to yield non-positive point estimates for all seven designs and negative means in both directional groups, with strong panel-wide confirmation requiring Bonferroni family-wise one-sided 95% upper bounds (U95) below zero across all seven designs (no positive non-inferiority margin; unresolved intervals are not equivalence). All multi-arm comparisons balanced execution order 50:50 on matched GPUs; complete per-design tables are archived in Source Data:

| Tested control family | Design, seeds, and safeguards | Headline equal-design Δ & directional split | Why panel screen failed |
| --- | --- | --- | --- |
| **Lower constant $kT$** (0.4, 0.5, 0.6, 0.75 vs. 1.0) | 3 matched full-route seeds/level (14/21 phase-1 blocks differ via non-bit-reproducibility) | −0.0185 Å (kT=0.5), −0.0184 Å (kT=0.6) | 16hb worsens at all four levels (+0.176 to +0.410 Å); Pointer v1/v2 best at kT=1.0; 126hb improves (−0.117 to −0.378 Å). |
| **Timestep $dt$** (2.5e-5, 5e-5, 2e-4 vs. 1e-4) | 3 fixed-start seeds (84 runs), matched nominal duration 200 (8M/4M/2M/1M steps) | +0.081, +0.039, −0.019 Å | Every level worsens multiple designs (at 2e-4: Pointer v1, 16hb, 48hb, Twisttower TC positive). |
| **Friction discovery** (0.125×–4× vs. 1×) | 3 shared phase-1 seeds/level | 0.25×: toward −0.168 Å, away +0.035 Å; 4×: toward +0.545 Å, away −0.126 Å | No level has all-non-positive signs; friction scales finite-time progress along each design’s existing drift direction. |
| **Friction 0.25× fixed-start confirmation** | 48 terminal seeds (1–27 distinct phase-1 hashes/design; 24:24 order-balanced; 100k seed-block bootstrap; reload control Δreload = +0.0088 Å, Twisttower +0.1045 Å) | Eq. −0.0771 Å [−0.0968, −0.0573]; toward −0.1655 Å, away −0.0093 Å (NS) | Pointer v2 positive (+0.0005 Å, U95 = +0.0479); only Twisttower (−0.2473, U95 = −0.1334) and TC (−0.2342, U95 = −0.1419) pass U95 < 0; final-frame sensitivity positive on 4 designs. |
| **Friction 0.25× full-route confirmation** | 48 independent complete-protocol seeds (672 runs; 24:24 balanced; phase-1 adjustment & max-studentized bootstrap) | Eq. −0.0857 Å [−0.1100, −0.0615]; toward −0.1566 Å, away −0.0325 Å | 16hb positive (+0.0023 Å, U95 = +0.0495); Pointer v2 (U95 = +0.0086) and 126hb (U95 = +0.0296) remain unresolved; 4 designs pass U95 < 0 (Pointer v1 −0.0321, 48hb −0.0676, TC −0.1552, Twisttower −0.2826). |
| **Aligned struct./$R_g$ + energy stopping** | 54-arm struct./$R_g$ screen (12 seeds) + offline energy grid (z = 0.25–256, 20-frame blocks, 400k min, 3 seeds) | z ≤ 0.5: no-op; z = 2: −0.052 Å eq. (17% saved) but toward +0.052 Å; z ≥ 8: ~70% saved, Twisttower +0.869 Å | Stopping early helps Pointer v2 (−0.297 Å) and 126hb (−0.357 Å) while harming 48hb, Twisttower TC, and Twisttower. |
| **Linear cooling ladder** (1 → 1, 0.316, 0.1, 0.0316, 0.01) | 12 matched terminal seeds (1,008 runs incl. cycle arms; 6:6 balanced; endpoint-1 control −0.0005 Å) | +0.0522 [+0.0356, +0.0689] (shallow) to +0.1292 Å [+0.1058, +0.1526] (deep) | Improves 48hb, 126hb, Twisttower TC while worsening Pointer v1 (+0.133–+0.246), Pointer v2 (+0.275–+0.389), 16hb (+0.449–+0.717). |
| **One Langevin–quench cycle** (Greedy, annealed 1 → 1..0.1, plus high-$kT$ ladder 1 → 0.1 to 4 → 0.4) | 12 matched terminal seeds (+504 runs for high-$kT$ ladder, 6:6 balanced) | Greedy +0.0669 Å; annealed 1 → 0.1 +0.1055/+0.116 Å; 4 → 0.4 +0.023 Å (toward −0.035, away +0.041) | Raising high $kT$ reduces the penalty but retains significant degradation on 16hb (+0.186 Å) and Pointer v2 (+0.119 Å). |

**Verdict.** No tested terminal control met the prespecified panel-wide criterion. Lower friction (0.25×) improved four designs on the complete route while leaving 16hb, Pointer v2, and 126hb positive or unresolved under simultaneous bounds. Production therefore retains a fixed $2 \times 10^6$-step leg at $kT = 1$, $dt = 10^{-4}$, and 1× friction with convergence stopping disabled. This fixed duration is an operational convention rather than a claim of stationarity.

#### Supplementary Note 7 | Runtime and convergence atlas

Each simulator exhibits distinct equilibration, sampling, and replication behavior (**Supplementary Note Fig. 15** and **Supplementary Table 10**).

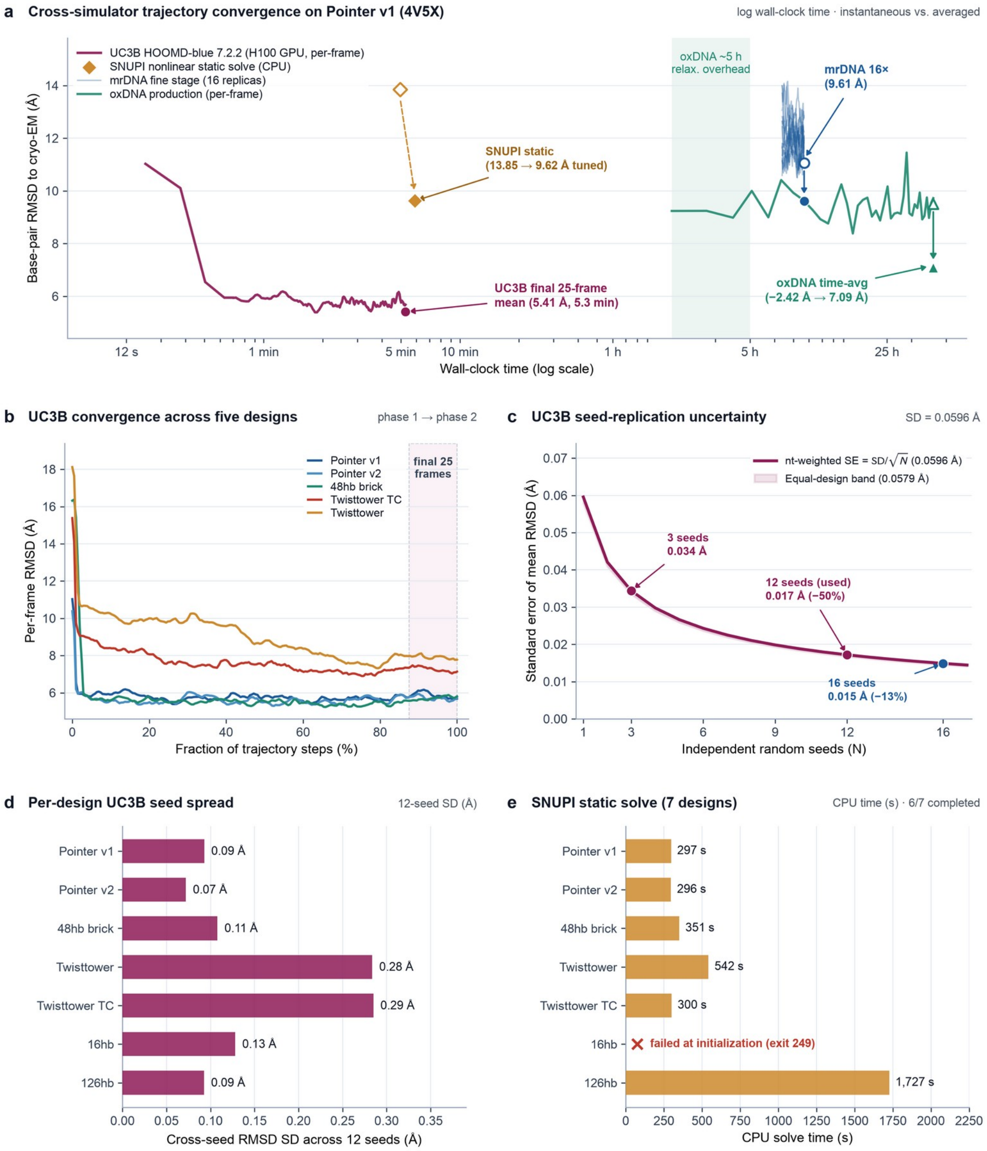


**Supplementary Note Fig. 15 | Cross-simulator convergence atlas and replication-depth scaling.** **a**, Pointer v1 (4V5X) RMSD versus log wall-clock time across UC3B, SNUPI static solve, mrDNA fine stage (16 replicas), and oxDNA production (after ~5 h relaxation overhead). **b**, UC3B per-frame RMSD trajectories across five designs marking the final-25-frame scoring window. **c**, UC3B standard-error scaling ($SD/\sqrt{N}$) for $N=1\text{–}16$ seeds (verified HOOMD-blue 7.2.2 cohort, SD = 0.0596 Å). **d**, Per-design 12-seed cross-seed SDs for UC3B. **e**, SNUPI static solve CPU times across all seven calibration designs (six completed; 16hb failed at initialization, exit 249).

- **UC3B:** Retains 201 phase-2 frames over $2 \times 10^6$ Langevin steps and scores the iteratively aligned mean of the final 25 frames (all 336 matched model-selection runs and all 84 release runs satisfy full frame and correspondence support). Under HOOMD-blue 7.2.2 (seeds 42–53), the verified seven-design nucleotide-weighted mean is 6.5546 Å with cross-seed SD = 0.0596 Å (**Supplementary Table 2**), yielding expected standard errors $SD/\sqrt{N}$ of 0.0344 Å at 3 seeds, 0.0172 Å at 12 seeds (halving 3-seed error), and 0.0149 Å at 16 seeds (13.4% further reduction). A single run suffices for routine shape screening (per-design cross-seed SDs 0.07–0.29 Å across the release calibration panel); replicate seeds quantify uncertainty without averaging coordinates across seeds.

- **oxDNA:** Fixed pre-production relaxation (MC, mutual-trap MD, free equilibration) takes ~5 h on an H100 GPU (Pointer v1 $R_g$ stabilizes at 143 ± 0.4 Å with ~100 bp / ~1.4% denatured). Production comparisons in Methods use $10^9$ steps (28–30 h/seed, final 25% averaged); historical block-analysis tests confirm that ~90% of within-trajectory averaging gain occurs within the first ~100 production frames (~$10^8$ steps, ~10% of the $10^9$-step production run), with a 2.18 Å across-design estimator gap (Note 8).
- **mrDNA:** Multi-resolution ARBD runs a ~10 min coarse stage (5 bp/bead) followed by $\geq 2 \times 10^7$ fine-stage steps (2 beads/bp; ~4–4.5 h/GPU). Under harmonized base-pair-midpoint scoring on Pointer v1 (Note 8), per-frame mrDNA averages 11.06 Å, time-averaging each replica lowers the single-replica mean to 9.61 Å, and averaging coordinates across all 16 replicas reaches 9.35 Å (versus 8.3 Å in the published atomic-reconstructed benchmark).
- **SNUPI:** Static finite-element solves completed 6/7 calibration designs on 8-core zen4 CPUs in 161–671 s at default 2.5 nm (353–2,280 s at tuned 4.0 nm; single-thread/earlier node solves took 296–1,727 s, shown in panel **e**); 16hb failed at initialization (set_HJ_INFO, exit 249; Note 4).

##### Supplementary Table 10 | Protocol parameters and observed benchmark runtimes.

| Parameter | UC3B | oxDNA | mrDNA | SNUPI (static solve) |
| --- | --- | --- | --- | --- |
| Production length | $2 \times 10^6$ phase-2 Langevin steps | $10^9$ steps after ~5 h relax (~$10^8$ captures ~90% avg gain) | $\geq 2 \times 10^7$ fine-stage steps | Nonlinear static solve |
| Wall time per run | ~5–10 min (H100); 10.9–22.3 min (RTX 4090) | ~28–30 h (H100) | ~4–4.5 h (GPU) | 2.7–11.2 min default / 5.9–38.0 min tuned (8-core CPU) |
| Averaging window | Final 25 retained frames | Final 25% of production trajectory | Last 600 ns / 16 replicas | N/A (static endpoint) |
| Seeds (benchmark) | 1 (routine); 12 (benchmark uncertainty) | 1 trajectory per design (3 recommended) | 16 replicas | 1 (deterministic) |
| Primary variance / failure | Multi-domain RB packing | Thermal fluctuations | Initial-condition sensitivity | set_HJ_INFO init failure (16hb), closed topologies |

#### Supplementary Note 8 | Trajectory and replica averaging strategies

Cross-simulator RMSD comparisons are confounded by averaging convention because temporal or replica averaging removes fluctuation variance differently across resolutions (**Supplementary Note Fig. 16**).

##### 8.1 Averaging strategies and orthogonal MSE decomposition

All strategies apply Kabsch alignment on the same topology-matched base-pair midpoints (Note 9):

| Strategy | Definition (shared alignment gauge) | Variance removed | Typical use |
| --- | --- | --- | --- |
| **1. Endpoint** | Single final frame $r_i(t_{final})$ aligned to $r_i^{ref}$ | None | Single-snapshot check |
| **1b. Mean per-frame** | Arithmetic mean of independently aligned per-frame RMSDs across window | None (reports typical instantaneous frame) | Harmonized cross-simulator upper bound |
| **2. Time-ensemble** | Iteratively aligned coordinate mean $\acute{r}_i = \frac{1}{T} \sum_t R_t r_i(t)$ (5–10 iters), scored once vs. $r_i^{ref}$ | Within-trajectory thermal fluctuations | UC3B benchmark (N = 25), oxDNA production |
| **3. Seed-ensemble** | Iteratively aligned coordinate mean across $S$ independent seeds | Between-seed conformational diversity | Published mrDNA benchmark (16 replicas) |

| Strategy | Definition (shared alignment gauge) | Variance removed | Typical use |
| --- | --- | --- | --- |
| **4. Combined** | Seed mean of per-seed time-averaged structures | Both thermal and seed variance | Maximum ensemble averaging |

Under a shared alignment gauge, fluctuations around the coordinate mean sum to zero, giving the exact orthogonal split (**Supplementary Note Fig. 16a**):

$$R_{pool}^2 = R_{mean}^2 + RMSF^2 \Longrightarrow R_{pool} - R_{mean} = \frac{RMSF^2}{R_{pool} + R_{mean}}$$

Averaging removes the fluctuation leg ($RMSF^2$) while leaving the fixed mean-shape offset ($R_{mean}^2$) unchanged. Single-frame/per-frame RMSD measures how close a delivered snapshot sits to the reference, whereas time- or seed-averaged RMSD measures the ensemble center.

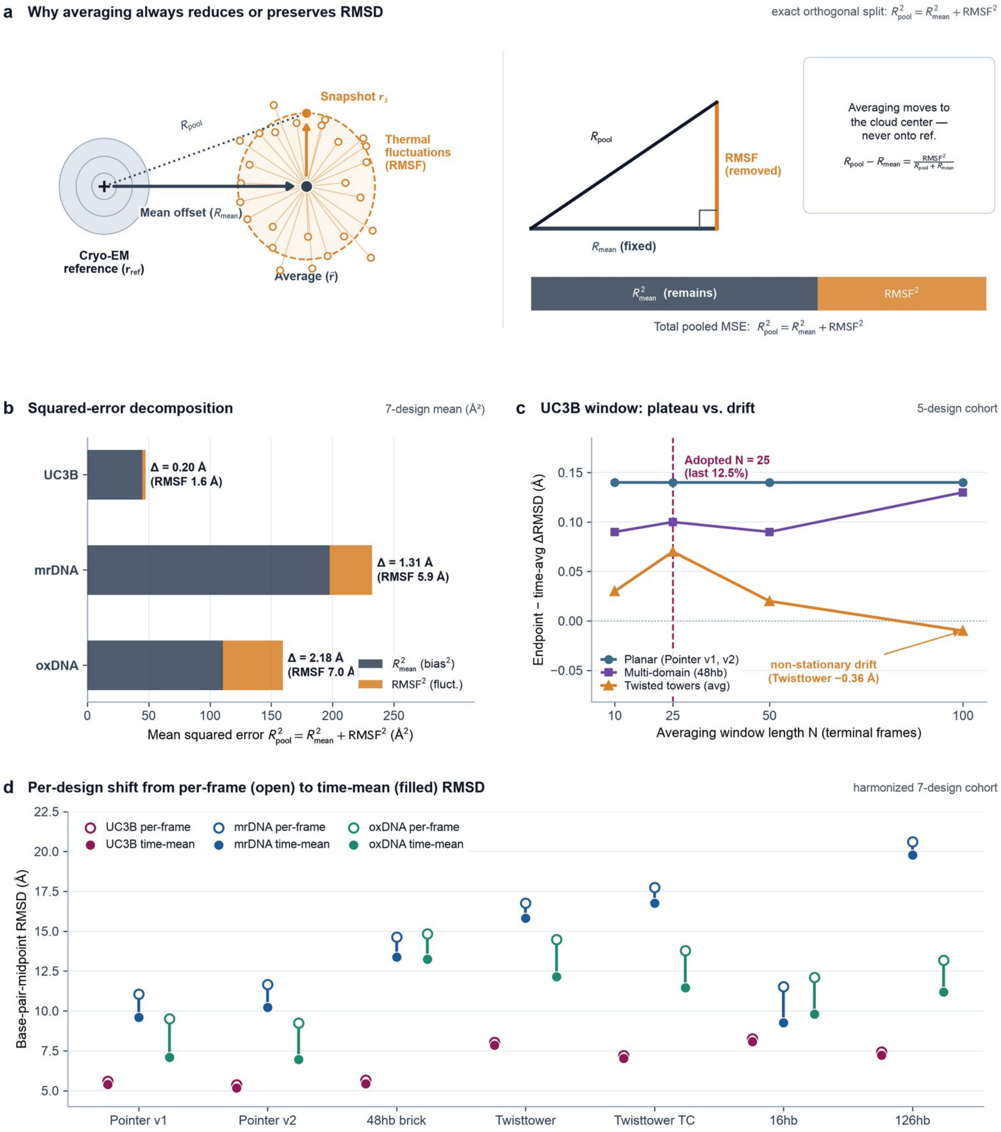


**Supplementary Note Fig. 16 | Geometric and empirical decomposition of RMSD averaging across simulators.** **a**, Snapshot cloud around its centroid $\acute{r}$ relative to cryo-EM $r_{ref}$ paired with $R_{pool}^2 = R_{mean}^2 + RMSF^2$. **b**, Seven-design MSE decomposition ($R^2_{mean}$ slate, $RMSF^2$ amber) and linear estimator gap $\Delta$. **c**, UC3B window convergence ($N = 10–100$ frames) showing why $N = 25$ sits on the planar plateau without entering non-stationary tower drift. **d**, Per-design shift from mean per-frame (open) to time-mean (filled) RMSD.

##### 8.2 Empirical estimator gaps and UC3B window selection

Measured across the harmonized seven-design cohort (mean per-frame minus time-averaged coordinate mean; intervals are across the seven designs, not replicate error; oxDNA contributes 1 corrected seed/design so Strategies 3–4 are not computed for oxDNA):

| Simulator | Estimator gap (Å) | 95% CI across 7 designs | Replication |
| --- | --- | --- | --- |
| UC3B | 0.198 | 0.179–0.217 | 12 seeds / design |
| mrDNA | 1.311 | 0.861–1.761 | 16 replicas / design |
| oxDNA | 2.181 | 1.913–2.448 | 1 seed / design |

On Pointer v1 (4V5X), time-averaging lowers RMSD from 9.51 to 7.09 Å for oxDNA and from 11.06 to 9.61 Å for mrDNA (9.35 Å across all 16 replicas), vs. ~0.2 Å for UC3B (**Supplementary Fig. 5e**). Across all seven calibration designs, 16-replica mrDNA coordinate averaging lowers equal-design mean RMSD from 13.55 Å (single-replica mean) to 12.29 Å. Comparing tools across mismatched averaging conventions therefore favors whichever tool carries larger thermal fluctuations and averages most heavily; Main Fig. 3 reports harmonized time-averaged structures for every dynamical simulator, while Supplementary Fig. 5d–e and Supplementary Note Fig. 16 contrast per-frame and time-averaged estimators.

For UC3B, window length was selected on a prior five-design, three-seed cohort (201 retained frames over $2 \times 10^6$ steps; endpoint minus time-averaged ΔRMSD):

| Population | $N = 10$ | **N = 25 (adopted)** | $N = 50$ | $N = 100$ |
| --- | --- | --- | --- | --- |
| Planar (Pointer v1, v2) | +0.14 | **+0.14** | +0.14 | +0.14 |
| Multi-domain (48hb brick) | +0.09 | **+0.10** | +0.09 | +0.13 |
| Twisted towers (Twisttower, TC) | +0.03 | **+0.07** | +0.02 | −0.01 |

We adopt **N = 25** (terminal ~$2.5 \times 10^5$ steps, 12.5% of leg), which reaches the planar plateau (+0.14 Å) without pulling earlier non-stationary history into twisted towers (Twisttower regresses −0.27 Å at N = 50 and −0.36 Å at N = 100 vs. −0.03 Å at N = 25; split-half mean difference over 100 frames is 0.6–1.0 Å planar and 1.5–2.5 Å towers). Two caveats apply: a medoid (nearest real frame) check shows part of mean-structure gain reflects geometric shrinkage of a wandering cloud, and deposited cryo-EM models are refined consensus structures rather than literal Cartesian ensemble means. Across fixed GPU budgets, UC3B is best allocated to screening more designs (12 seeds only for benchmark uncertainty), oxDNA to ~3 seeds × $10^8$–$10^9$ steps with time-averaging, and mrDNA to 6–16 replicas.

#### Supplementary Note 9 | Structural correspondence and RMSD measurement harmonization

Fair comparison across UC3B, oxDNA, mrDNA, and SNUPI requires a shared reference coordinate, molecular correspondence, rigid alignment, and explicit averaging convention across all seven calibration designs plus the withheld honeycomb B brick (7NPN).

##### 9.1 Reference coordinate and deterministic topology correspondence

For each base pair, the UC3B coordinate is the helix-axis base bead (B), and the atomic-model reference coordinate is the midpoint of the geometric centroids of the two paired purine/pyrimidine rings (neither single-strand nor phosphate/sugar midpoint). Correcting an earlier one-sided reference coordinate lowered absolute RMSD by 0.738 Å [0.722, 0.754] on the five-design calibration subset and 0.514 Å [0.507, 0.521] on 16hb while leaving paired contrasts nearly unchanged.

Correspondence is derived strictly from molecular identity (deposited Watson–Crick pairs when complete, otherwise Cadnano scaffold/staple routing; geometric nearest-neighbor matching is excluded to prevent cross-helix misassignment). Multi-chain scaffold deposits (e.g., 126hb chains AA + AB), indels, and ssDNA are handled explicitly. Obsolete accessions (6ZQL, superseded by 7ARQ) are rejected, and admission requires ≥ 95% coverage of expected double-stranded base pairs:

| Design | PDB | Matched / expected bp | Coverage | Correspondence source |
| --- | --- | --- | --- | --- |
| Pointer v1 | 4V5X | 7,216 / 7,249 | 99.54% | Deposited Watson–Crick pairs |
| Pointer v2 | 7ARE | 7,229 / 7,249 | 99.72% | Design topology |
| 48hb brick | 7ART | 8,064 / 8,064 | 100.00% | Design topology |
| Twisttower | 7ARV | 7,909 / 8,010 | 98.74% | Design topology |
| Twisttower TC | 7ARY | 7,636 / 7,750 | 98.53% | Design topology |
| 16hb | 7ARQ | 1,312 / 1,312 | 100.00% | Design topology |
| 126hb | 7AS5 | 15,106 / 15,106 | 100.00% | Design topology |
| B brick (held-out) | 7NPN | 2,869 / 2,869 | 100.00% | Design topology |

##### 9.2 Alignment, replication, and scope

Each design is aligned individually via proper Kabsch rotation (det = +1) on full admitted frames (UC3B: all 25 final frames, 12 seeds, CIs across seed means; historical BO confirmation used four 3-seed blocks). Cross-simulator extractors convert each tool to topology-labeled helix-axis coordinates (mapping fractions 0.985290–1.000000 mrDNA, 0.973290–1.000000 oxDNA). Replication depth is reported explicitly everywhere (UC3B 12 seeds, mrDNA 16 replicas, oxDNA 1 trajectory per design, so cross-simulator CIs are across designs, not replicate uncertainty). SNUPI v3.10 scoring and cutoff tuning (2.5 → 4.0 nm) are detailed in **Supplementary Note 4**, **Supplementary Note Fig. 13**, and **Supplementary Fig. 5f–g**.

**Scope:** Base-pair-midpoint RMSD quantifies global helix-axis geometry against deposited fitted atomic models; it does not evaluate single-strand placement, backbone torsions, base-pair opening, or cryo-EM map likelihood, and sub-resolution differences reflect reproducible agreement with the common atomic model rather than resolution beyond the map.

#### Supplementary Note 10 | Unified fast predictor (nUC3B / gUC3B) and 250-design synthetic library (synlib250)

##### 10.1 Unified four-regime architecture (origamisim.py --mode auto)

origamisim.py --mode auto (default) builds the unrelaxed S0 blueprint, merges tiny satellite fragments (< 20 beads) onto parent bodies, and inspects topology (< 0.1 s) to dispatch one of four non-overlapping posing regimes (**Main Fig. 5e**):

| Regime | Trigger rule | Posing method |
|---|---|---|
| surface_of_revolution | Single self-closing ring or ≥ 5 coaxial rings via axial wrap-around bonds (\|Δ_ax\| > max(10 nm, 0.5 · span_ax)) | Fiedler-vector ring ordering, cumulative inter-ring phase propagation Δφ, axisymmetric embedding + Dirichlet–Laplacian ssDNA placement (0.2–0.4 s) |
| multi_rb | ≥ 2 large domains (≥ 300 beads) with inter-body links or far bonds | **Neural (nUC3B):** RBPoser (236,081-param Evoformer distogram transformer) → 3D/2D/mirrored MDS starts → RBFlowNet (196,228-param 48-step SE(3)-equivariant Gauss–Newton flow) → steric Adam/L-BFGS & adaptive 5.5 nm chunking. **Geometric (gUC3B):** training-free shortest-path 3D MDS + SE(3) optimization. Pre-folded bricks moving < 1.5 nm RMS chain into Route D. |
| euler_bernoulli | Single-domain 3D bundle (min cross-section std ≥ 2.0 nm), > 0.5% perturbed b-b-near lengths, 12°–270° predicted bend | Exact $d$-weighted Gaussian-window axial strain integrated along SE(3) Rodrigues frame (0.2 s) |
| route_d | Remaining single-domain bundles and 2D sheets | E(3)-equivariant Route D GNN (378,347 inference / 457,069 total params) + Laplacian filter (λ = 30); 2D twist-corrected sheets ($\sigma_3$ < 1.5 nm, > 0.5% perturbed b-b-near) bypass GNN directly to C99 FIRE |

All regimes finish with 10,000 steps of multithreaded C99 CPU FIRE (uc3b_fire.c) and an automatic physical QC gate (0 bonds < 0.15 nm, 0 bonds > 5.0 nm, finite coordinates) with one local rescue (+10,000 FIRE steps or S0 retry); persistent QC failures under --mode auto escalate automatically to full HOOMD-blue rigid-body compaction and $2 \times 10^6$-step GPU MD (--mode physics).

#### 10.2 Curated 120-design benchmark and Note 1 rescues

Evaluated across all 120 curated public designs (the seven calibration cryo-EM designs trained the single-domain Route D network; no other benchmark design entered training for either network; 28-start proper-SO(3) helix-axis ICP RMSD vs. full $2 \times 10^6$-step UC3B; **Supplementary Figs. 9 and 10a–b**):

| Design class | $n$ | Route D alone (no RB) Med / Mean (0-def) | Unified gUC3B (CPU) Med / Mean (0-def) | Unified nUC3B (auto) Med / Mean (0-def) | nUC3B <15 Å / <25 Å |
|---|---|---|---|---|---|
| single_unstrained | 39 | 8.9 / 20.3 Å (39/39) | 8.6 / 19.0 Å (39/39) | **9.4 / 18.4 Å (39/39)** | 26 / 30 |
| single_insdel | 31 | 24.0 / 39.6 Å (28/31) | 16.0 / 18.1 Å (31/31) | **18.3 / 17.4 Å (31/31)** | 14 / 24 |
| multi_rb | 50 | 61.1 / 89.7 Å (27/50) | 19.7 / 36.7 Å (50/50) | **18.4 / 29.4 Å (50/50)** | 22 / 31 |
| **All Curated** | **120** | **29.5 / 54.2 Å (94/120)** | **14.5 / 26.1 Å (120/120)** | **14.1 / 22.7 Å (120/120)** | **62 / 85** |

Unified nUC3B completes all 120 designs in single-job runs on 8 CPU threads in 14.2 s median (IQR 11.2–17.1 s, mean 15.2 s, range 1.9–90.5 s; 1.7 s posing + 11.9 s FIRE; 37× faster than 522 s full UC3B), preserves ≤ 0.0002 Å parity on all eight cryo-EM structures, and recovers the overall 3D shapes of all four Note 1 trapped designs with zero defects: Douglas09_SlottedCross (8.1 Å, 89.3°, 0.74 nm COM offset), Douglas09_icosa (26.2 Å, z/x = 0.97), Twist09_Beachball (22.4 Å, z/x = 0.94), and Sphere_match (24.8 Å, z/x = 0.96). On the three 65,000–71,000-bead twisted ribbons (Fig. 4a), 10,000-step CPU FIRE finishes in 47.8 s median with zero defects but retains +0.21°/nm twist across all three, so --mode physics remains necessary for long-range twist/curvature equilibration and thermal RMSF sampling.

#### 10.3 Synthetic single-scaffold library (synlib250), linker sweep, and OOD test

All 250 single-scaffold designs (1 circular scaffold, 0 circular staples, 0 out-of-phase crossovers across 11 families—asymmetric tetrahedra, asymmetric octahedra, prisms, pyramids, polygon rings, hinged chains, branched stars, tetrapod stars, double frames, V-hinges, and four-bar hinges—and six cross-sections: 4HB-sq,

8HB-sq, 6HB-hc, 8HB-hc, 10HB-hc, 12HB-hc) completed full $2 \times 10^6$-step UC3B with zero collapsed or stretched bonds (250/250; two extreme octahedra used numerical overrides with zero topology edits: synA_054_octa_asym_10HBhc_L20 with --rb-fire-max-displacement 0.05 and synB_120_octa_asym_6HBhc_L03 with --cg-force-lj-ramp -cgljs 4.0 -cgljb 40.0 -cgrbuff 0.45 --cgdt 0.0005). Vertex crowding counts distinct-body bead pairs < 1.8 nm (cKDTree), and folding RMSD aligns domain centroids to ideal edge midpoints over all 48 cube symmetries. Part A averages ($n = 5$ motifs—V-hinge, asymmetric tetrahedron, asymmetric octahedron, tetrapod star, polygon ring—at each (bundle_type, L_ss), 90/90 designs; **Supplementary Fig. 10c–g** and **Supplementary Note Fig. 17**):

| $L_{ss}$ (nt) | 6HB-hc <1.8 nm contacts | 6HB-hc fold RMSD (Å) | 6HB-hc *ss* p95 (nm) | 10HB-hc <1.8 nm contacts | 10HB-hc fold RMSD (Å) | 10HB-hc *ss* p95 (nm) | Regime |
| --- | --- | --- | --- | --- | --- | --- | --- |
| 1 | 3,120 | 30.5 | 0.80 | 3,987 | 39.0 | 0.93 | Severe steric crowding |
| 2 | 2,649 | 32.3 | 0.78 | 3,838 | 41.4 | 0.90 | Steric crowding |
| 3 | 2,492 | 31.6 | 0.79 | 3,178 | 41.0 | 0.90 | Tight vertices |
| 4 | 1,566 | 34.0 | 0.76 | 2,132 | 41.1 | 0.88 | Crowding relief onset |
| 5 | 1,660 | 33.1 | 0.77 | 2,265 | 42.2 | 0.87 | Balanced crowding / shape |
| 7 | 1,627 | 38.6 | 0.79 | 2,044 | 47.2 | 0.87 | Upper balance bound |
| 10 | 738 | 48.6 | 0.76 | 1,449 | 49.1 | 0.86 | Increasing flexibility |
| 14 | 525 | 44.0 | 0.75 | 887 | 45.7 | 0.86 | Entropic deformation |
| 20 | 622 | 54.3 | 0.74 | 737 | 60.1 | 0.81 | Floppy collapse ($z/x$ = 0.43–0.45) |

Blind out-of-distribution evaluation from unrelaxed S0 across all 250 synlib250 designs vs. full $2 \times 10^6$-step UC3B:

- **Unified nUC3B (--mode auto):** 26.2 Å median / 27.3 Å mean ICP RMSD, 247/250 (98.8%) zero-defect in 8.8 s median (90/90 Part A; 198/199 = 99.5% on $L_{ss} \geq 4$ nt; 11.6 Å median v_hinge, 18.8 Å median and 16/16 pass fourbar_hinge; all three QC escalations are 8HB-sq wide-plank V-hinges with 2 collapsed bonds each and 0 stretched bonds across all 250 designs, flagged by QC for automatic full-physics escalation).
- **Unified gUC3B (--mode geometric, CPU):** 26.9 Å median / 27.9 Å mean ICP RMSD, 242/250 (96.8%) zero-defect (197/199 = 99.0% on $L_{ss} \geq 4$ nt) in 10.4 s median.
- **Physics-grounded RBPoser-Phys checkpoint (rb_poser_phys_250.pt, 603,061 params; d_node=96, d_pair=64, 5 layers, Gram-PSD regularization, EMA):** Trained on 213 exact 1-to-1 UC3B_init→phase_2 Full-UC3B synlib250 equilibria plus 2,400 reverse-folded assemblies; lowered held-out Full-UC3B distogram error 2.9× (39.59% shortest-path baseline to 13.45% on the 37 held-out validation designs; 7.00% on synthetic validation).

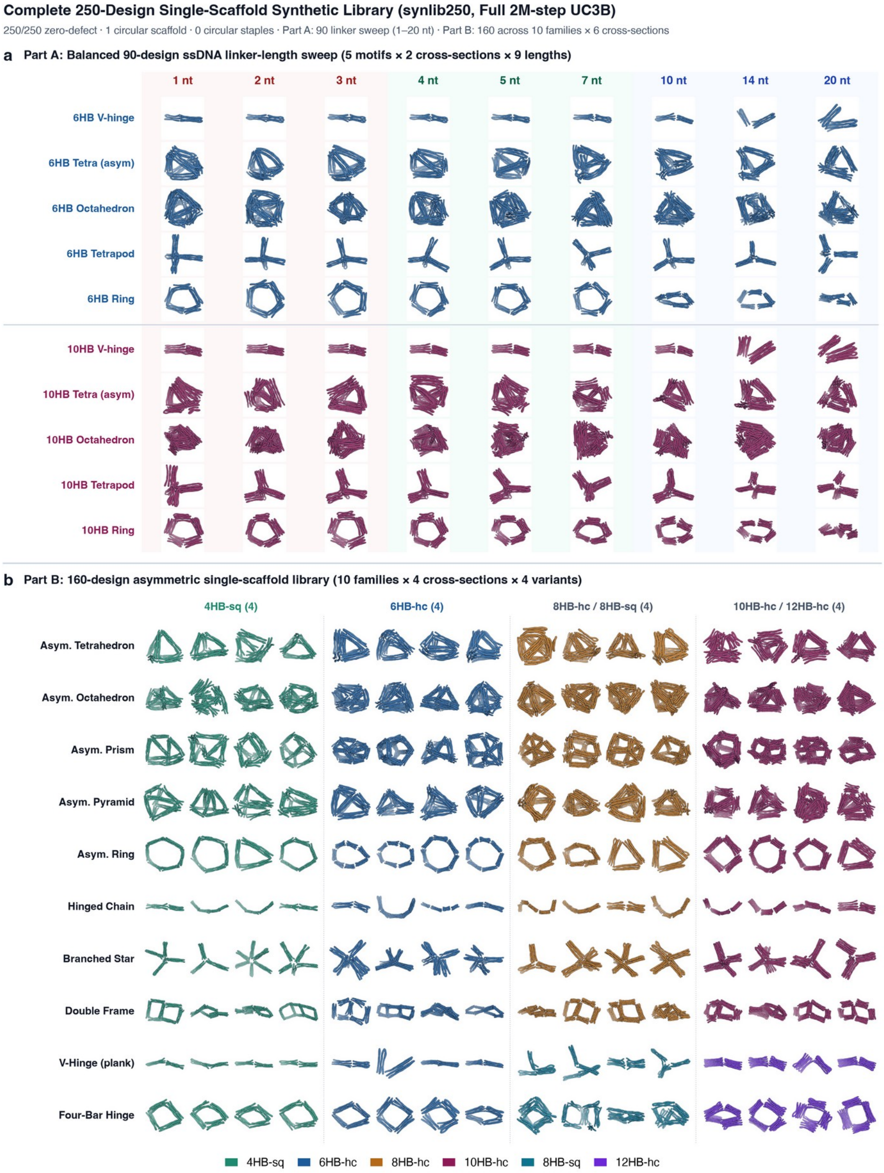


**Supplementary Note Fig. 17 | Complete 250-design single-scaffold synthetic library (synlib250, Full $2 \times 10^6$-step UC3B).** **a**, Part A balanced 90-design ssDNA linker-length sweep (five motifs—V-hinge, asymmetric tetrahedron, asymmetric octahedron, tetrapod star, and polygon ring—across 6HB-hc and 10HB-hc bundles and $L_{ss}$ = 1–20 nt, showing crowding, 4–7 nt balanced, and flattening regimes). **b**, Part B 160-design asymmetric gallery across 11 families and six cross-sections (4HB-sq, 6HB-hc, 8HB-hc, 10HB-hc, and wide-plank 8HB-sq and 12HB-hc hinges; 250/250 zero-defect; Source Data).
